# The Energetic Cost of Anomer-Inverting Glucan Cyclization in GH186 Transglycosylases

**DOI:** 10.64898/2026.12.19.775511

**Authors:** Santiago Alonso-Gil, Sei Motouchi, Masahiro Nakajima, Pedro A. Sánchez-Murcia

**Affiliations:** Laboratory of Computer-Aided Molecular Design, Division of Medicinal Chemistry, Otto-Loewi Research Center, Medical University of Graz, Neue Stiftintalstr. 6/III, A-8010 Graz, Austria; Institut Laue-Langevin, Grenoble, France; Department of Applied Biological Chemistry, Graduate School of Agriculture, Osaka Metropolitan University, Sakai, Osaka 599-8531, Japan; Department of Biotechnology, The University of Tokyo, 1-1-1 Yayoi, Bunkyo-ku, Tokyo 113-8657, Japan; BioTechMed-Graz, Mozartgasse 12/II, A-8010 Graz, Austria

**Keywords:** glycoside hydrolase, transglycosylation, QM/MM, proton relay, conformational preorganization

## Abstract

Glycoside hydrolase family 186 (GH186) contains anomer-inverting transglycosylases that close linear *β*-(1,2)-glucans through an *α*-(1,6) linkage. How these enzymes promote intramolecular substitution without a covalent glycosyl-enzyme intermediate, and why turnover decreases as the preferred ring expands, remain open questions. Here, we investigate the DP21-producing enzyme from *Pseudoalteromonas espejiana* (PeOpgD) using ab initio quantum mechanics/molecular mechanics (QM/MM) enhanced sampling with QM_eMMa. The reactive complex features a distorted glucosyl donor whose geometry already resembles the oxocarbenium-ion-like transition region, positioning the nucleophile for attack. A chemical activation free energy of 13.0 *±* 0.5 kcal mol^−1^ characterizes a dissociative, asynchronous substitution with early acid-assisted cleavage and late nucleophilic bond formation coupled to a water- and substrate-mediated relay terminating at D304. Conformational preparation of the Michaelis complex costs approximately 6.1 kcal mol^−1^, yielding an effective activation free energy of approximately 19.1 kcal mol^−1^, consistent with the turnover inferred from homolog activities. The overall reaction is exergonic (Δ*G*_0_ = −7.9 kcal mol^−1^), consistent with experimental product formation. Exploratory Monte Carlo estimates suggest that the decreasing accessibility of near-attack conformations with glucan length contributes to the family-wide activity trend. Together, these findings link the local stereoelectronic mechanism of anomer inversion to the conformational cost of assembling a cyclization-competent complex.

## Introduction

The structural diversity of carbohydrates is mirrored by the remarkable diversity of carbohydrate-active enzymes (CAZymes). Cyclic and linear *β*-(1,2)-glucans are particularly revealing examples: they contribute to bacterial interactions with their hosts, osmoregulation, and envelope adaptation, yet the enzymatic repertoire responsible for their synthesis, remodeling, and recognition has only recently become clear.[1–6] In several plant-associated bacteria, periplasmic *β*-(1,2)-glucans are not merely structural products. The glucans of *Xanthomonas* and related bacteria feature an unusual *α*-(1,6) linkage,[7] and cyclic glucan from *X. campestris* has been implicated in suppression of plant immune responses and pathogenicity.[8]

Cyclization can occur through distinct enzymatic strategies. In the classical cyclic *β*-(1,2)-glucan synthase (Cgs) pathway, polymer synthesis and subsequent intramolecular transglycosylation are associated with a multidomain membrane enzyme. Structural and biochemical analyses of Cgs cyclization domains have provided a mechanistic framework for this process.[3, 9] GH186 OpgD proteins, by contrast, represent a distinct solution to ring closure. The initial characterization of the *Escherichia coli* OpgG/OpgD paralogs established GH186 and revealed that an inverting *β*-(1,2)-glucanase employs an exceptionally extended proton-transfer network linking a catalytic base to the attacking water.[10] The ability of this architecture to support alternative catalytic functions became evident with the discovery that XccOpgD forms a cyclic *β*-(1,2)-glucohexadecaose containing a single *α*-(1,6) linkage.[11]

Anomer inversion distinguishes OpgD cyclization from conventional retaining glycosidase transglycosylation, in which a glycosyl-enzyme intermediate can be intercepted by an acceptor.[12, 13] In XccOpgD, the terminal hydroxyl group of an extended glucan is positioned to replace water as nucleophile; acid-catalyzed cleavage of the *β*-glycosidic bond is coupled to formation of an *α*-linkage.[11] The crystallographic and mutational results implicate D379 as general acid, with D291 as a leading candidate for the general base and E376 as a possible alternative or substrate-organizing residue.[11] The long proton relay, incorporating two waters and a hydroxyl group of the substrate, provides a means of activating an alcohol distant from the base.[10, 11] The question then becomes not only which residue accepts the proton, but also how the enzyme assembles and coordinates this extended network with glycosidic substitution.

The discovery of additional *α*-(1,6)-cyclizing GH186 homologs producing different ring sizes expands this mechanistic question into a family-wide problem (**Figure 1a**).[14] Despite their different product sizes, these enzymes share a common catalytic strategy in which an intramolecular transglycosylation converts a linear glucan into a cyclic product and a shorter linear fragment (**Figure 1b**).[11, 14] Product specificity implies that distant substrate-recognition sites must communicate with the local catalytic center. Reported activities for several of these homologs decrease with preferred product DP.[14] This trend suggests that the energetic cost of bringing the nucleophile and electrophile into a reactive mutual orientation is an important determinant of catalysis. The homolog from *Pseudoalteromonas espejiana* (PeOpgD), which produces a DP21 ring, provides a model to examine this link between glucan topology and catalytic reactivity (Figure **1c**).[14]

**Figure 1.**
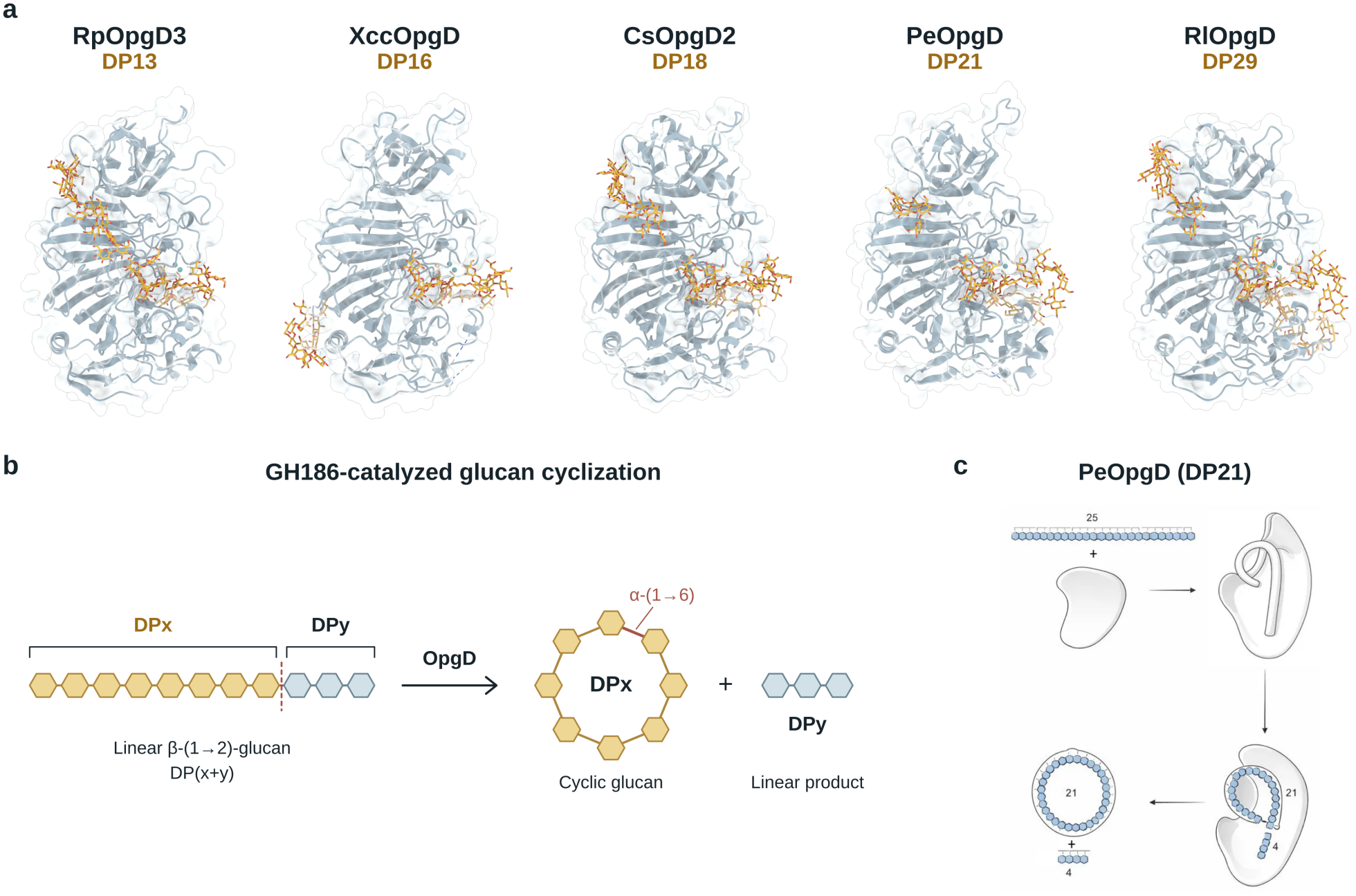
Diversity of GH186-catalyzed glucan cyclization. (a) Representations of five OpgD homologs and their extended glucan-binding architectures, labeled with preferred cyclic product degree of polymerization (DP). (b) General transformation of a linear *β*-(1,2)-glucan into an *α*-(1,6)-closed cyclic product of DP*x* and a linear fragment of DP*y*. (c) PeOpgD example modeled here: a 25-residue chain yields a cyclic 21-mer and a linear 4-mer. Product ring sizes are based on reported biochemical characterization.[11, 14]

A central element of this problem is the conformational landscape of the −1 sugar. In many GHs, departure from the relaxed chair conformation brings the anomeric environment closer to the geometry required for an oxocarbenium-ion-like transition state.[12, 15, 16] The precise itinerary depends on the catalytic geometry, and catalytically competent reactant conformations can depart from the canonical pathway.[17, 18] In PeOpgD, this local stereoelectronic problem is coupled to the positioning of a nucleophile located twenty glucose units away along the substrate.

Enhanced-sampling QM/MM simulations connect conformational fluctuations with the chemical reaction coordinate.[13, 19] Recent studies of GH172 cyclization and PL42 polysaccharide cleavage illustrate how this approach can resolve the distinct chemical events involved in carbohydrate conversion.[20, 21] Here, we investigate the mechanistic and conformational determinants of PeOpgD cyclization using the open QM/MM interface QM_eMMa, which couples AMBER with PySCF and GPU4PySCF and maintains a persistent electronic-structure engine.[22–25] Quantum-chemical active-site cluster models have also been used to elucidate the reaction mechanisms of GHs, as exemplified by studies of GH92 *α*-mannosidases and GH31 *α*-N-acetylgalactosaminidases.[26, 27] We therefore combined a cluster-model reaction-path search using a machine-learning interatomic potential (MLIP) with QM/MM free-energy calculations: the former guided the construction of a reactive complex, while the latter resolved its chemical reactivity and conformational accessibility.

The model, its QM region and collective variables (**Figure 2a,b**) describe the central substitution, acid proton transfer and terminal portions of the relay. Based on the mechanistic proposals for EcOpgD and XccOpgD,[10, 11] the catalytic hypothesis for PeOpgD couples acid-assisted glycosidic bond cleavage by D392 to nucleophilic attack by the C6 hydroxyl group of the −21 sugar, with proton transfer to D304 mediated by W1, W2, and the O4 hydroxyl group of the −1 sugar (**Figure 2c**). Our strategy first separates chemistry from conformational preparation and then reconnects them to explain how the enzyme couples local electronic reactivity to long-range glucan recognition. The molecular structure renderings were generated from PDB coordinates using UCSF ChimeraX and edited with Inkscape.[28, 29]

**Figure 2.**
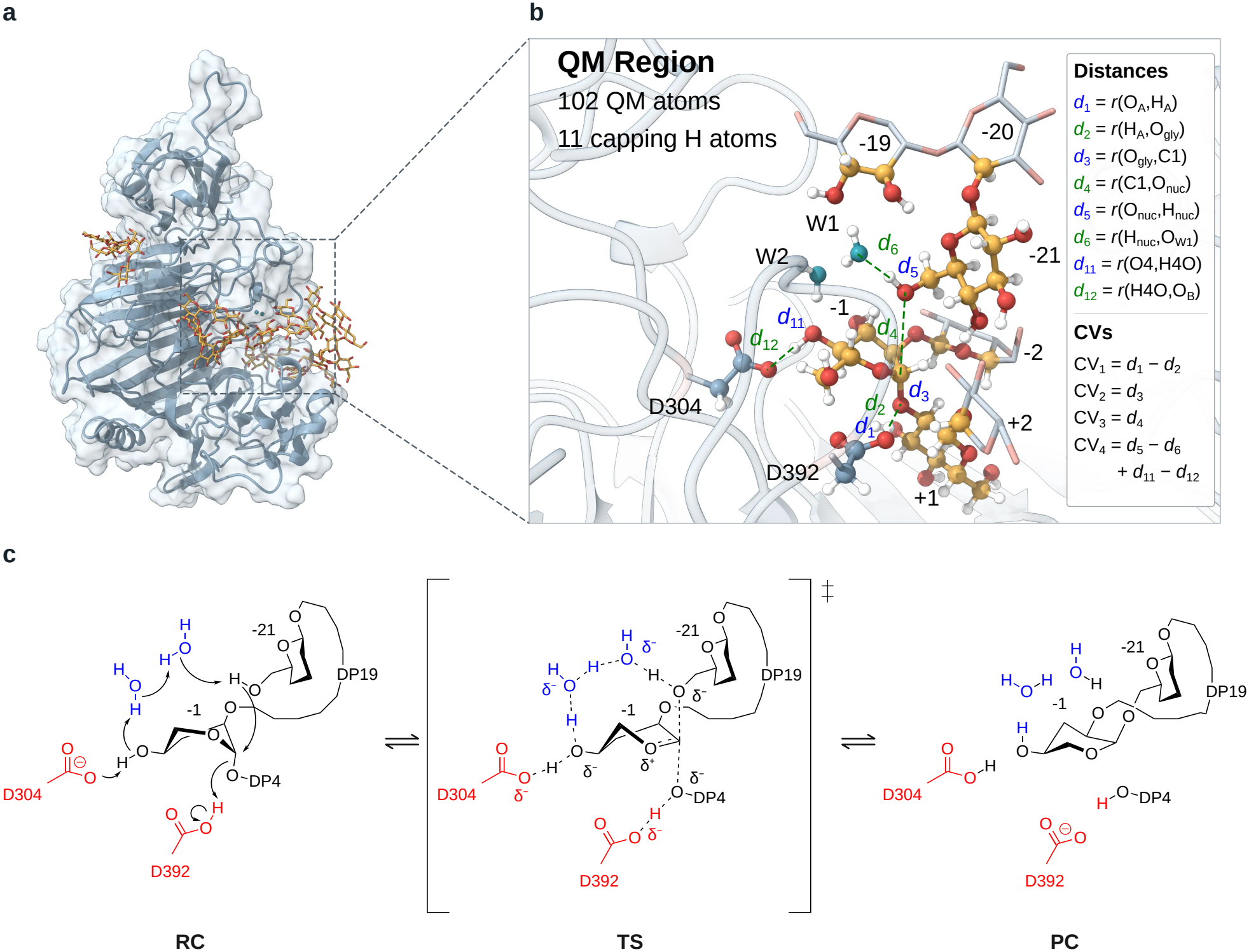
PeOpgD model and proposed catalytic hypothesis. (a) Enzyme with the extended glucan substrate. (b) Active-site quantum region (102 QM atoms; 11 capping H atoms) and definitions of the selected distances and collective variables (CVs). D392 and D304 are the candidate acid and base, respectively. W1 and W2 are relay waters. (c) Hypothesized anomer-inverting transglycosylation: proton donation to the leaving group, C1 substitution by the C6 hydroxyl of the −21 sugar, and transfer through the water/substrate proton relay. RC, TS, and PC denote the reactant complex, transition region, and product complex.

## Results and Discussion

### An energetically accessible, asynchronous substitution

Starting from RC, we combined two complementary enhanced-sampling approaches to characterize the chemical step (**Figure 3A**). Parallel-bias metadynamics (PBMetaD)[30] biased both the reaction path coordinate *s*_path_[31] and the proton-relay coordinate CV_4_, yielding a product complex 14.2 kcal mol^−1^ below RC. To refine the activation free energy, we performed umbrella sampling (US)[32] along the reaction path. As CV_4_ was monitored rather than independently biased in US, we use the US profile from RC through the transition region to the post-TS region preceding activation of the proton relay. The multistate Bennett acceptance ratio (MBAR)[33] estimate gives a chemical activation free energy of 13.0 *±*0.5 kcal mol^−1^, with the transition region centered near *s*_path_ = 2.2 Å. The uncertainty reflects the sensitivity of the barrier to the trajectory interval used for analysis. The two methods thus provide complementary estimates of the thermodynamic driving force and the chemical barrier. Further sampling and analysis details are given in Sections S7 and S10 of the Supporting Information.

**Figure 3.**
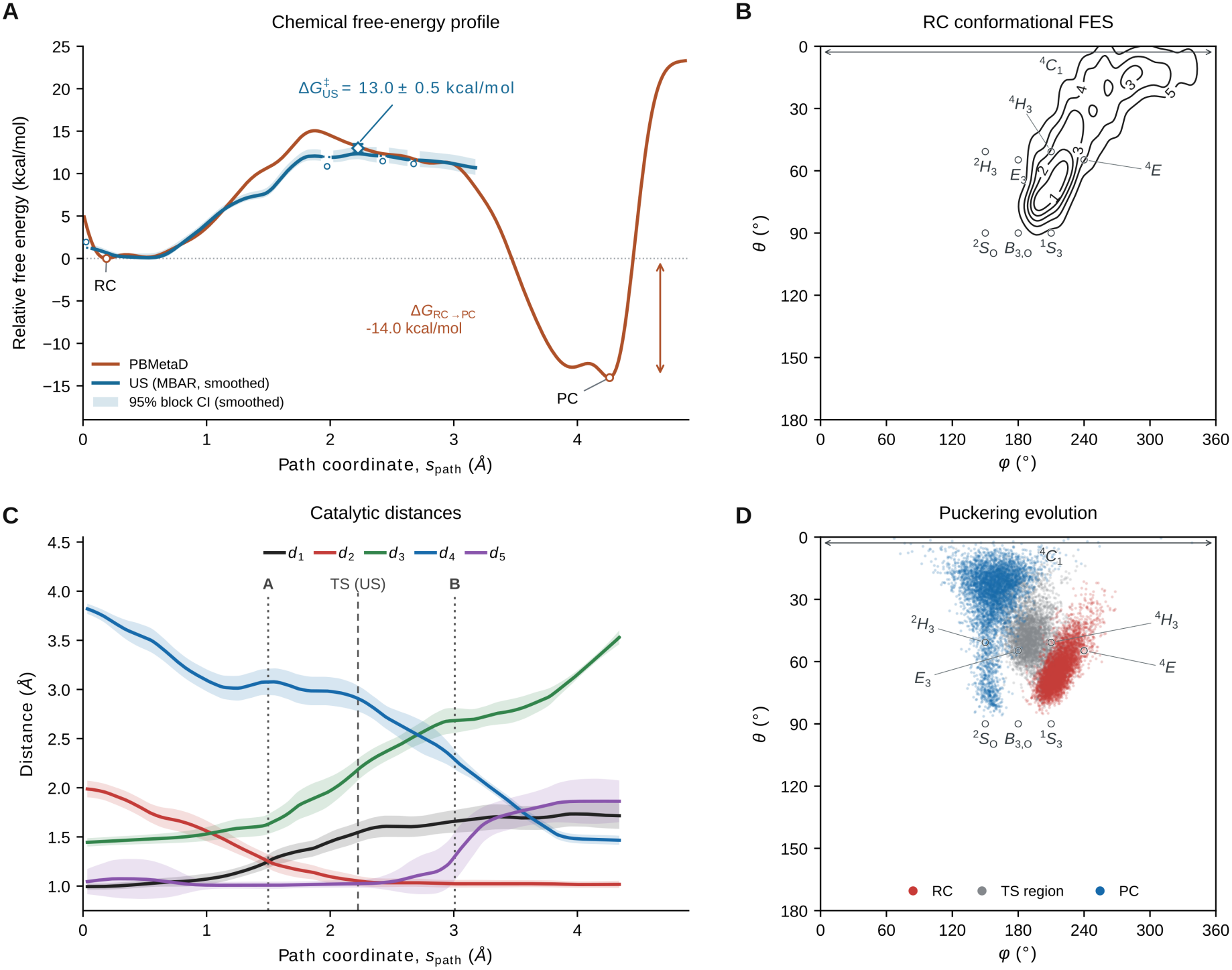
Chemical free-energy profile and conformational itinerary. (A) Projected QM/MM parallel-bias metadynamics (PBMetaD) and umbrella-sampling (US; MBAR, smoothed) profiles along *s*_path_. The US barrier is 13.0 *±* 0.5 kcal mol^−1^ and the PBMetaD RC–PC difference is −14.0 kcal mol^−1^. The shaded region is the 95% block confidence interval for the smoothed US profile. (B) RC conformational free-energy surface in Cremer–Pople angles[34] for the −1 glucose. (C) Catalytic distances defined in Figure 2; A and B bracket the US transition region. (D) Evolution of −1 ring puckering in RC, transition region, and PC ensembles.

The catalytic distances (**Figure 3C**) reveal that cleavage and formation of the glycosidic bonds are markedly asynchronous. Proton transfer from D392 to the glycosidic oxygen begins as the departing C1–O_gly_ bond elongates. At the maximum, the incoming C6 oxygen has not yet reached bonding distance; after the transition region, the new C1–O_nuc_ bond develops and the nucleophile loses its proton. This sequence is characteristic of a dissociative substitution in which acid-assisted glycosidic cleavage precedes the major contribution from nucleophilic bond formation, consistent with the dissociative character of glycosidic substitution in GHs.[12, 13] Unlike retaining transglycosylation, PeOpgD achieves substitution without a covalent glycosyl–enzyme intermediate: the glucan itself supplies the incoming nucleophile. The broad maximum is characteristic of an extended transition region and provides no evidence for a discrete carbocation intermediate.

An important aspect of this mechanism is already apparent in the reactant complex. The conformational free-energy surface and the puckering distribution (**Figure 3B**,**D**) favor a distorted ensemble near the ^1^*S*_3_*/*^4^*H*_3_ region, which evolves through half-chair-like conformations into the ^4^*C*_1_ product. Consequently, the RC and TS occupy closely related regions of puckering space: the donor is distorted toward its transition-state geometry before the glycosidic bond is cleaved. This conformational itinerary, broadly 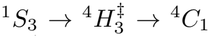, is consistent with the expected itinerary of *β*-glucoside-cleaving GHs: distortion of the usual ^4^*C*_1_ ground-state chair toward the ^4^*H*_3_ transition-state region permits in-line displacement and stabilizes the developing oxocarbenium-ion-like geometry.[12, 15–17] Catalytically competent ^4^*C*_1_ reactants have also been documented in *β*-glycosidases. These are genuine exceptions to the canonical itinerary and involve distinct geometric requirements for catalysis.[17] In PeOpgD, the representative QM/MM structures instead illustrate the canonical itinerary (**Figure S27**), and the product-only trajectory predominantly samples chair-like configurations (85.7%), with a secondary distorted ^2^*S*_*O*_*/*^2^*H*_3_ population (14.3%; **Figure S17**). The significance of the distortion is therefore twofold: it brings the donor toward the geometry required for cleavage and, as discussed below, opens the approach to C1 for the distal nucleophile. In other words, the enzyme preorganizes the anomeric environment rather than generating the required sugar distortion entirely during the chemical step.

### Electronic reorganization and the proton relay

The Mayer bond index[35] for departing C1–O_gly_ decreases before that of incoming C1–O_nuc_ rises appreciably (**Figure 4A**). Meanwhile, the C1–O5 bond index increases and C1 approaches the ring reference plane. Partial double-bond character and a nearly planar anomeric center are hallmarks of an oxocarbenium-ion-like transition region.[12, 13] The electron redistribution accompanying leaving-group departure thus precedes nucleophilic bond formation.

**Figure 4.**
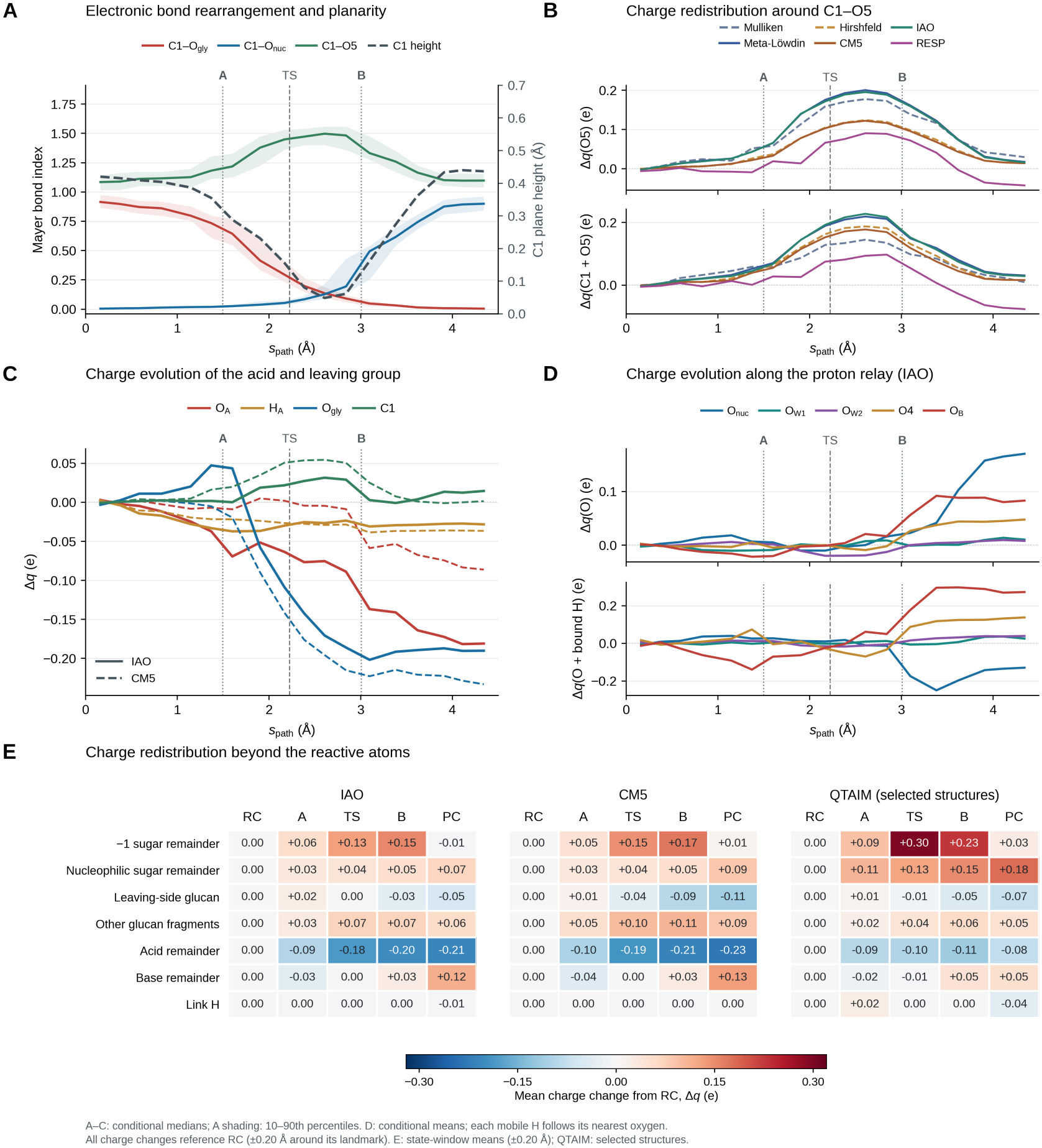
Electronic descriptors along the PeOpgD chemical path. (A) Mayer bond indices for C1–O_gly_, C1–O_nuc_, and C1–O5 together with the height of C1 relative to the ring reference plane. (B) Charge changes of O5 and the C1+O5 group across population-analysis schemes. (C) Charge evolution of acid, leaving-group, and anomeric atoms (IAO[36] and CM5[37]). (D) Changes of oxygen-only and oxygen-plus-bound-hydrogen charges in the relay (IAO). (E) Mean charge changes for the remainder of molecular fragments (IAO and CM5; QTAIM[38] for selected structures). Charges are relative to RC, and the A, TS, and B landmarks are as in Figure 3. Statistical summaries and windows are defined in the figure.

Oxocarbenium-ion-like character develops without a comparably large shift in the C1 charge (**Figure 4C**). The C1+O5 group becomes more positive across population schemes, largely through O5 (**Figure 4B**). Despite partition-dependent magnitudes, this agreement shows redistribution over the anomeric unit rather than localization on C1. Together with the similar RC and TS puckers, the near-constant C1 charge suggests an electronically predisposed reactant. The C1 charge alone is therefore not a suitable progress descriptor: geometry, bond orders and population analyses jointly indicate an electrophilic center accessible before major bond rearrangements.

The acid and leaving-group charges track this early stage of the reaction (**Figure 4C**), whereas the most pronounced changes in the oxygen-plus-bound-hydrogen relay groups occur mainly beyond the central transition region (**Figure 4D**). This sequence provides an electronic counterpart to the asynchronous geometric pathway. The modest changes at the water oxygens themselves contrast with the redistribution associated with reassignment of their bound hydrogens, reflecting the relay function of W1 and W2 rather than accumulation of a persistent charge on a single water. The proton from the nucleophilic C6 hydroxyl is passed through W1 and W2, the O4 hydroxyl of the −1 glucose, and ultimately to D304. The coupled rearrangements are consistent with the long, substrate-mediated relay inferred from the structural and biochemical studies of GH186.[10, 11] In this way, our results establish how the substrate participates directly in its own transformation, linking the terminal nucleophile to a remote catalytic base without requiring that the base be positioned adjacent to the attacking hydroxyl.

Polarization extends beyond the atoms defining the CVs (**Figure 4E**). At TS, the remainder of the −1 donor becomes more positive by 0.13–0.15 *e* (IAO and CM5, respectively), and the remainder of D392 becomes more negative by 0.18–0.19 *e*, consistent with acid deprotonation. Selected QTAIM structures display qualitatively similar redistribution despite different magnitudes. The surrounding functional groups thus accommodate the developing polarization, coupling acid deprotonation to emergence of the electron-deficient glucosyl unit.

Later, the leaving-side glucan charge decreases and positive shifts spread over the nucleophilic sugar and additional glucan fragments. The base-fragment charge becomes more positive in PC, consistent with protonation of D304 after the major anomeric redistribution. The auxiliary fragments thus reveal how acid donation, anomeric polarization and late relay-mediated nucleophile activation are coordinated across the quantum region.

### Preorganization: from a bound substrate to an attack-ready ensemble

The low chemical barrier from RC raises a further question: what distinguishes this attack-ready complex from the initially bound substrate? The intact glucan must adopt an extended bound conformation while its terminal hydroxyl approaches the anomeric center in an orientation suitable for backside substitution. Motivated by the kinetic perspective of Ray, Das, and Raucci on the interconversion between reactive and non-reactive enzyme–substrate conformations,[39] we explicitly sampled this conformational process separately from the chemical step. The conformational free-energy surface obtained with on-the-fly probability enhanced sampling (OPES)[40] (**Figure 5A**) identifies a non-reactive conformational basin (NRC) and a reactive basin (RC) separated by a difference of approximately 6.1 kcal mol^−1^ between the basin minima. An independent population-based estimate of 5.7 kcal mol^−1^ from bias reweighting supports the scale of the conformational penalty (**Figure S18**). This cost encompasses simultaneous rearrangement of the donor, the attacking sugar, and the catalytic network.

**Figure 5.**
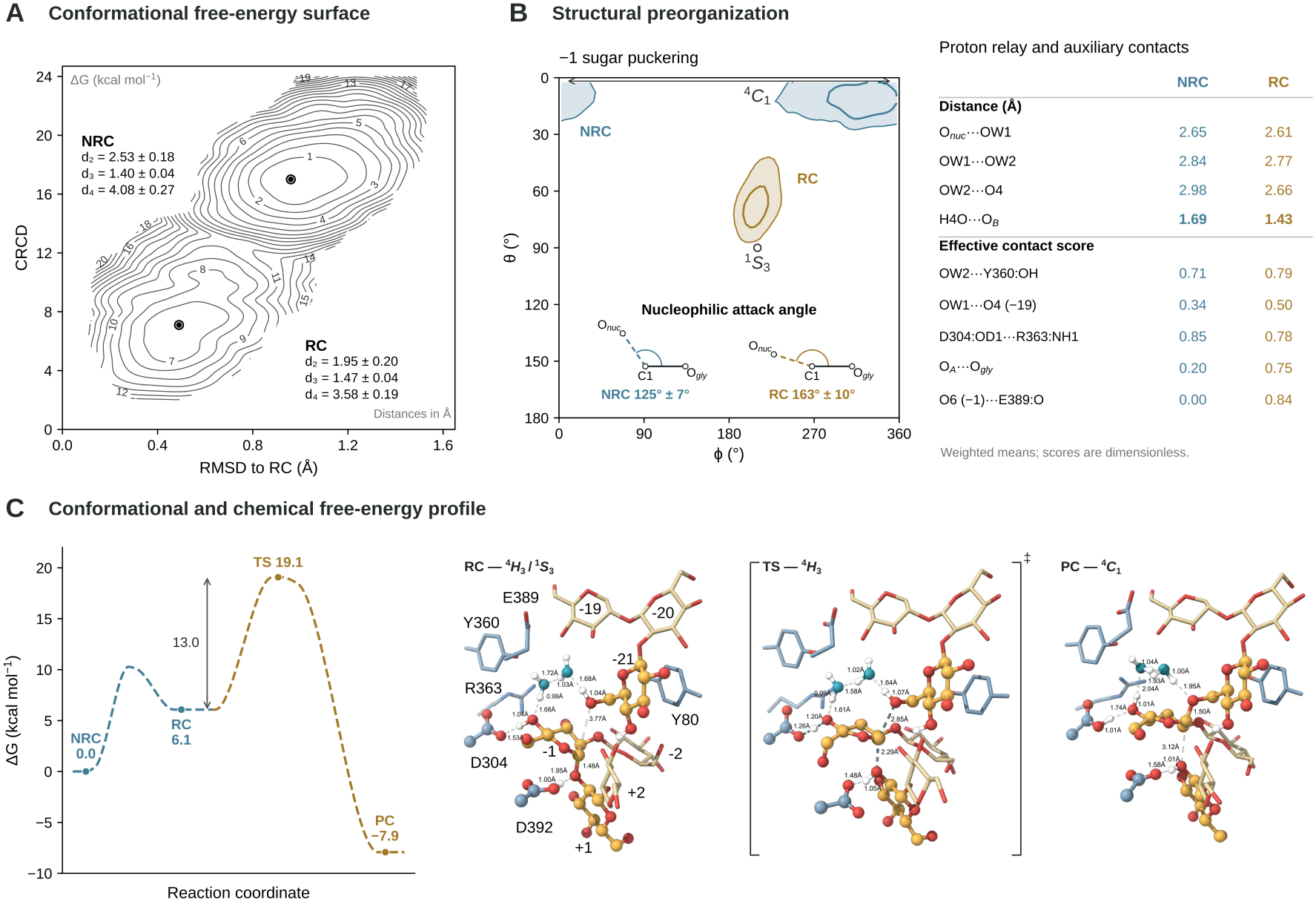
Conformational preorganization of PeOpgD. (A) OPES conformational free-energy surface projected onto RMSD to RC and CRCD; NRC and RC denote non-reactive and reactive conformational basins. (B) −1 sugar pucker distributions, nucleophilic attack angle, and active-site relay and auxiliary contacts. Distances and scores are weighted ensemble summaries. (C) Alignment of the conformational and chemical free-energy profiles and representative QM/MM structures of RC, TS, and PC.

The contrast between the two basins is particularly informative. In NRC, the −1 saccharide largely retains a chair-like geometry, and the anomeric C1–H bond occupies space along the approach of the nucleophile. In RC, distortion toward the ^1^*S*_3_*/*^4^*H*_3_ region reduces this steric interference and presents a more accessible electrophilic center. Consistent with this interpretation, the mean C1–O_nuc_ distance *d*_4_ decreases from 4.08 *±* 0.27 to 3.58 *±* 0.19 Å, while the nucleophilic attack angle increases from 125 *±* 7° to 163 *±* 10° (**Figure 5B**). The anomeric center can therefore draw the incoming oxygen into a productive orientation, without requiring the development of a substantial additional positive charge at C1 during the chemical step. This combination of steric accessibility and electronic preactivation explains why a TS-like sugar conformation is already favored in RC. In the context of conformational activation in GHs,[12, 15] PeOpgD is particularly revealing: distortion of the electrophile contributes not only to the local chemistry of glycosidic cleavage but also to the recruitment of a distant nucleophile.

Conformational preparation is not limited to positioning the nucleophile. The catalytic acid proton approaches the glycosidic oxygen (*d*_2_ decreases from 2.53 *±* 0.18 to 1.95 *±* 0.20 Å), priming glycosidic bond cleavage. At the same time, the W2–O4 distance contracts from 2.98 to 2.66 Å, and the O4 proton–base distance from 1.69 to 1.43 Å. Auxiliary contacts involving Y360, R363, D304 and E389 complement this organization (**Figure 5B**). Of particular relevance is the strengthening of the interaction between W1 and the O4 hydroxyl at subsite −19, which links distal substrate positioning to the orientation of a catalytic water. These changes illustrate how the enzyme aligns the electrophile, incoming nucleophile, and proton-relay network within the same reactive ensemble. The connection to subsite −19 also explains why the distal substrate binding architecture is mechanistically relevant: positioning this portion of the glucan helps organize the solvent molecules that participate directly in catalysis.

The conformational and chemical free-energy profiles consequently describe complementary components of a single catalytic process. Combining the 6.1 kcal mol^−1^ conformational cost with the 13.0 kcal mol^−1^ chemical activation free energy in a conformational pre-equilibrium framework, in which the population of RC weights the rate of chemistry from RC,[41] gives an effective activation free energy of approximately 19.1 kcal mol^−1^ (**Figure 5C**). Importantly, the overall transformation is also thermodynamically favorable: PC lies 7.9 kcal mol^−1^ below NRC. This exergonicity is consistent with the experimentally observed formation of cyclized products.[11, 14] Aqueous standard free energies of formation from glucose reported in separate studies for isomaltose [*α* −(1,6)] and sophorose [*β*-(1,2)] are +7.1 *±* 0.1 and +14.1 *±* 5.0 kJ mol^−1^, respectively.[42, 43] The greater thermodynamic favorability of the α-(1,6) linkage in these model disaccharides is qualitatively consistent with the direction of the substitution, although the free energy of enzymatic cyclization also includes the conformational and interaction changes of the entire glucan. Thus, conformational preparation accounts for the kinetic cost of reaching a productive arrangement, whereas the strongly favorable chemical transformation provides the thermodynamic driving force for cyclization. Using the integrated RC population estimate rather than the two-dimensional minimum difference would yield an effective barrier of approximately 18.7 kcal mol^−1^, leaving this mechanistic interpretation unchanged.

This result can be placed in the context of other enzymes for which conformational and chemical events have been separated explicitly. Ray, Das, and Raucci reported NRC–RC free-energy differences of 6.5 and 19.9 kJ mol^−1^ (1.6 and 4.8 kcal mol^−1^) for *α*-amylase and chorismate mutase, respectively.[39] The former exhibits a considerably smaller conformational penalty than PeOpgD; the latter, like PeOpgD, requires substantial organization of the bound substrate prior to chemistry. In *α*-amylase the hydrolytic reactant is accommodated in a pre-existing, relatively confined catalytic cleft, which can constrain the conformational freedom available to the reactive glucosyl unit and favor productive arrangements. By contrast, the extended glucan in PeOpgD must be accommodated along a flexible protein surface while two mobile waters are oriented between distant substrate functional groups. Productive attack therefore depends on the cooperative arrangement of numerous glycosidic torsions, the donor pucker, the terminal hydroxyl, and the water-mediated proton relay. Restricting this much larger configurational ensemble to an attack-ready arrangement is expected to entail a substantial loss of conformational entropy, in addition to changes in the energetic interactions that stabilize RC. The chorismate mutase comparison underscores why the free energy of organizing a bound substrate can matter as much as the local chemical barrier. Although the present free-energy calculations do not separately resolve enthalpic and entropic contributions, they are consistent with a sizable conformational-entropy cost arising from the open, extended architecture of GH186.

### Conformational accessibility and the ring-size dependence of turnover

The consequences of the preorganization cost can be examined with transition-state theory.[44] At 300 K and transmission coefficient *κ* = 1, the Eyring expression

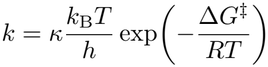

gives 2.1 *×* 10^3^ s^−1^ for the 13.0 kcal mol^−1^ chemical barrier alone. Including the 6.1 kcal mol^−1^ conformational cost reduces the estimate to 0.076 s^−1^ (**Figure 6B**), demonstrating how a modest conformational free-energy difference changes predicted turnover by more than four orders of magnitude.

**Figure 6.**
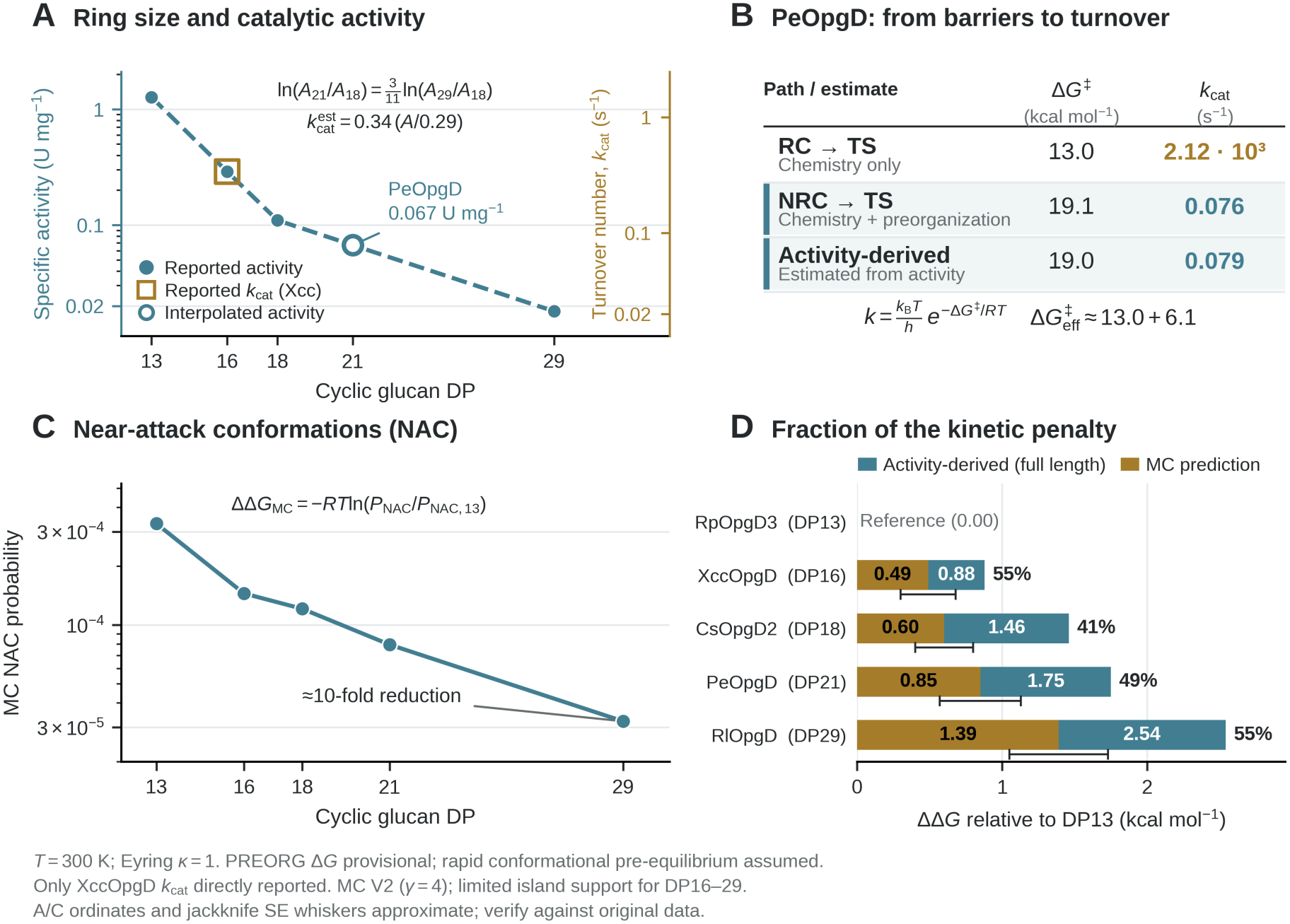
Connection between cyclization ring size, conformational accessibility, and activity. (A) Reported specific activities for DP13, DP16, DP18, and DP29 homologs and log-linear interpolation for PeOpgD (DP21; open circle). The XccOpgD turnover number is the experimental calibration.[11, 14] (B) Eyring-model turnover estimates from chemistry alone and from preorganization plus chemistry, compared with the activity-derived estimate. (C) Monte Carlo near-attack conformation (NAC) probabilities. (D) Estimated conformational penalties relative to DP13 compared with activity-derived penalties; labels give the fractional MC contribution.

Specific activities of RpOpgD3 (DP13), XccOpgD (DP16), CsOpgD2 (DP18), and RlOpgD (DP29) at the same stated substrate concentration are 1.27, 0.29, 0.11, and 0.018 U mg^−1^, respectively.[11, 14] Log-linear interpolation between DP18 and DP29 gives approximately 0.067 U mg^−1^ for PeOpgD (**Figure 6A**). Calibration against XccOpgD’s experimental *k*_cat_ of 0.34 s^−1^ gives an activity-derived PeOpgD turnover of 0.079 s^−1^, close to the free-energy-based estimate.

Monte Carlo near-attack conformation (NAC) probabilities[41] describe geometrical accessibility rather than intrinsic chemical barriers. Our plain model estimates at a fixed four-residue leaving tail decrease by about an order of magnitude from DP13 to DP29 (**Figure 6C**). The apparent penalty relative to DP13 is

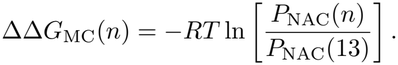

At DP21, the conformational penalty estimated by MC is approximately 0.9 kcal mol^−1^, compared with 1.8 kcal mol^−1^ inferred from enzyme activity (**Figure 6D**). Both estimates increase with the preferred ring size, suggesting that larger glucans have greater difficulty adopting a geometry suitable for cyclization. Given the simplicity of the MC model, the similarity of these trends is encouraging: the model captures the geometrical cost of bringing the reacting groups together, but not the enzyme-specific interactions and transition-state stabilization that also influence turnover.[45] The MC results therefore help explain the activity trend without accounting for the full catalytic behavior of OpgD enzymes (Section S15).

### Complementary cluster-model and XccOpgD analyses

Our study of PeOpgD was guided by earlier attempts to model cyclization from the crystal structure of XccOpgD.[11] Despite bringing the nucleophilic hydroxyl closer to the anomeric carbon, we obtained a free-energy barrier of approximately 30 kcal mol^−1^ and did not identify a viable reactive pathway (Section S16). This suggested that nucleophilic proximity alone was insufficient and motivated a more systematic search for a reactive arrangement in PeOpgD. Interestingly, both enzymes favor distorted donor conformations in the ^1^*S*_3_*/*^4^*H*_3_ region and can accommodate both chair-like and distorted product conformations (**Figures S37, S42**). These similarities suggest that the main difficulty in preparing a reactive complex lies not in the local sugar conformation alone, but in organizing the extended substrate and proton-relay network.

To guide the preparation of a cyclization-competent PeOpgD complex, we used a machine-learning interatomic potential (MLIP; MACE-MH-0) to explore the reaction pathway in a 1,144-atom active-site cluster, followed by DFT single-point calculations.[46–51] Following earlier cluster-model studies of GH catalysis,[26, 27] this strategy allowed us to explore the local chemistry before undertaking the more costly QM/MM sampling. The MLIP and DFT profiles gave electronic-energy maxima of 24.9 and 21.1 kcal mol^−1^, respectively, relative to the cluster Michaelis complex (MC), with the maxima separated by only one scan window (**Figure S31**). This search provided structural guidance for constructing the QM/MM RC, rather than an estimate of the enzymatic activation free energy.

The cluster calculations also reproduce the main mechanistic features subsequently observed with QM/MM. In both transition-region structures, the leaving glycosidic bond is substantially elongated while the incoming nucleophile remains relatively distant from the anomeric carbon (**Figures S27, S33**). Both pathways follow the 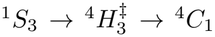 itinerary expected for *β*-glucoside cleavage.[17] This agreement supports the dissociative, oxocarbenium-ion-like character of the substitution and illustrates the usefulness of the cluster model in identifying the local structural requirements for catalysis.

An additional advantage of the cluster model was that it allowed us to compare two possible terminal proton acceptors. At the DFT level, protonation of D304 (PC-1) gives a product 7.0 kcal mol^−1^ below MC, whereas protonation of E389 (PC-2) gives a product 3.3 kcal mol^−1^ above MC (**Figures S30–S31**). Although these are electronic energies of independently optimized structures, the preference for PC-1 by more than 10 kcal mol^−1^ guided our choice of D304 as catalytic base, consistent with the proton relay observed in QM/MM. Mutation of the corresponding glutamate in XccOpgD (E376Q) reduces cyclization activity to below 0.1% of wild-type activity.[11] Our results suggest that E389 may instead contribute to catalysis by organizing the relay through its interactions near subsite −19, where W1 becomes better positioned during conformational preparation (**Figure 5B**). Thus, D304 and E389 may have complementary roles in proton transfer and substrate organization, respectively.

## Conclusion

PeOpgD reveals how GH186 enzymes promote anomer-inverting transglycosylation by coupling the stereoelectronic requirements of glycosidic substitution to an extended proton-transfer network. The reactive complex already displays an anomeric geometry resembling the oxocarbenium-ion-like transition region, with a preactivated electrophilic C1 presented to the incoming nucleophile. The subsequent chemistry involves early acid-assisted glycosidic bond cleavage, delocalized electronic polarization across the donor and surrounding fragments, and late nucleophilic bond formation coupled to a water- and substrate-mediated relay terminating at D304. The strongly exergonic transformation provides the thermodynamic driving force for formation of the cyclized product.

Crucially, the chemical barrier obtained from the attack-ready ensemble is substantially smaller than the activation free energy inferred from homolog activities. Conformational preparation reconciles these two energetic scales by accounting for the distortion of the glucosyl donor and the simultaneous organization of the substrate, nucleophile, acid, and proton relay. Together with the Monte Carlo trend, the PeOpgD landscape shows how ring size influences catalytic efficiency through the accessibility of near-attack conformations. The complementary cluster and XccOpgD analyses support the common stereochemical framework while highlighting the challenge of assembling the complete catalytic network. These findings may inform future efforts to engineer more efficient glucan-cyclizing biocatalysts by highlighting the importance of promoting reactive substrate conformations rather than focusing exclusively on transition-state stabilization. Beyond GH186, this study illustrates how GPU-accelerated ab initio QM/MM simulations with QM_eMMa can bring complex enzymatic processes within computational reach. Achieving sampling rates of tens of picoseconds per day represents a qualitative advance in computational biochemistry, opening new opportunities to investigate the interplay between chemical reactivity and conformational dynamics in increasingly complex biological systems.

## Supporting Information

The Supporting Information follows the numbered directories of the computational-data repository. Sections S1–S4 describe model preparation, protonation, loop reconstruction, classical MD, and separate NRC and RC QM/MM equilibration (**Figures S1–S9**). Sections S5–S10 document steering, initial umbrella trials, path and relay CV definitions, reactant puckering metadynamics, PBMetaD histories and free-energy profiles, product conformational populations, conformational preparation and temporal RC/NRC population differences, and the full reactive US profile and window diagnostics (**Figures S10–S20**).

Sections S11–S13 report electronic populations, bond orders, relay geometry, conditional statistics, sampling support, and representative QM/MM structures (**Figures S21–S27**). Section S14 provides the cluster construction, constrained MLIP scans, DFT single points, alternative protonation energies and comparative ring puckering (**Figures S28–S33**). Section S15 describes the GH186 structural comparison and free-chain Monte Carlo models (**Figure S34**). Section S16 describes XccOpgD simulation protocols, QM regions, classical stability, QM/MM NRC/PC geometries, reactive umbrella profiles and donor puckering (**Figures S35–S42**). Section S17 documents GPU-accelerated QM/MM production throughput, system sizes and electronic-structure timing components, not matched-engine benchmarks.

## Acknowledgements

S. A-G. acknowledges the guidance and scientific support of Nebil A. Katcho and Stephane Rols. S.A-G., and P.A.S-M. thank the Medical University of Graz (clusters MedBioNode and Tryptophane) and the Austrian Federal Ministry of Education, Science, and Research for simulation time in LEONARDO through the AURELEO project 72479. This work was supported in part by JSPS KAKENHI grant number 20K05830 and JST SPRING grant number JPMJSP2151

## Data Availability Statement

The simulation inputs, selected coordinates and trajectories, numerical data, analysis scripts and provenance records are deposited in the following GitHub repository:

https://github.com/drsalonsogil/GH186_study_reproducibility

The repository is organized to correspond to Sections S1–S16 of the Supporting Information, which describes the available data and the analyses.

