## Supplemental Data 1 for "The Energetic Cost of Anomer-Inverting Glucan Cyclization in GH186 Transglycosylases"

### Contents



| | | |
|---|---|---|
| S1 | System preparation | 2 |
| S2 | Classical molecular dynamics | 6 |
| S3 | QM/MM equilibration of the non-reactive complex | 12 |
| S4 | QM/MM equilibration of the reactive complex | 15 |
| S5 | Development of the reaction pathway | 18 |
| S6 | Conformational sampling of the reactive complex | 25 |
| S7 | Reactive parallel-bias metadynamics | 26 |
| S8 | QM/MM dynamics of the product complex | 29 |
| S9 | NRC–RC preorganization | 30 |
| S10 | Reactive umbrella sampling | 32 |
| S11 | Electronic structure analysis | 34 |
| S12 | Statistical analysis and convergence | 39 |
| S13 | Representative structures | 41 |
| S14 | Cluster models and MLIP/DFT calculations | 44 |
| S15 | Monte Carlo conformational sampling | 55 |
| S16 | Comparative computational study of XccOpgD | 58 |
| S17 | GPU-accelerated QM/MM performance | 65 |
| References | | 66 |

### S1 System preparation

#### S1.1 Starting structure and molecular model

The PeOpgD model was prepared from the enzyme–glucan crystallographic structure (PDB accession 22PZ, not yet publicly released at the time of writing), archived as `input/raw/PeOpgD.pdb` in the protonation workflow (resolution 2.20 Å according to the archived coordinate header). The resolved protein comprises 486 residues of chain A, spanning native sequence positions 47–539 with a seven-residue gap at positions 152–158. The crystallographic D392N substitution was reverted to Asp392 before hydrogen reconstruction. In particular, the Asn side-chain ND2 position was converted to Asp OD2, and the protonation state of Asp392 was prescribed as the neutral carboxylic acid (ASH), with OD2 protonated. The catalytic base Asp304 and the alternative base Glu389 were retained as deprotonated carboxylates (ASP and GLU, respectively).

Two linear $\beta$-(1→2)-glucans were retained: 28 glucosyl units in chain C and six in chain D. The crystallographic BGC atom identities were converted to GLYCAM residue and atom names without shifting the heavy-atom coordinates, according to the archived PDB conversion record. Each reducing end was represented by an ROH cap, internal glucosyl residues by 2GB, and the non-reducing terminal residue by 0GB. The crystallographic $Ca^{2+}$ ion and all 268 crystallographic water oxygen positions were retained. No disulfide bonds were identified by the preparation workflow.

The system was parameterized with Amber LEaP [1], using the protein ff19SB [2], carbohydrate GLYCAM06j-1 [3] and TIP3P water [4] parameter sets. The historical LEaP log records an Amber24 installation. Native sequence numbering is used for protein residues in the text, unless AMBER topology indices are explicitly indicated. After loop reconstruction, native protein position $i$ corresponds to AMBER residue $i - 46$ within the modeled sequence. Selected identities used in the subsequent simulations are given in Table S1.

**Table S1:** Correspondence between native structural labels and the completed AMBER topology. Glucan labels retain the original GLYCAM-converted PDB residue identifiers, including the ROH cap.

| Native PDB identity | AMBER index | Model identity or role |
| --- | --- | --- |
| A:152–158 | 106–112 | KGVEGTQ (reconstructed loop) |
| A:Asp304 | 258 | ASP, catalytic base |
| A:Glu389 | 343 | GLU, alternative base |
| A:Asp392 | 346 | ASH, catalytic acid |
| C:2GB9 | 502 | Glucan acceptor O4 |
| C:0GB29 | 522 | Terminal glucan donor O6 |
| A:Ca702 | 530 | $Ca^{2+}$ |
| A:WAT985 | 715 | Crystallographic relay water |
| A:WAT1056 | 786 | Crystallographic relay water |

#### S1.2 Hydrogen reconstruction and protonation-state selection

A custom preparation pipeline (version 0.1, settings archived in `config/PeOpgD.yaml`) was applied prior to closing the missing loop. The initial PDB contained 4,579 heavy atoms and no explicit hydrogen atoms. A reference pH of 7.0 and temperature of 300 K were used for the protonation-state ranking. The standard ionic states of Asp, Glu, Lys and Arg were used, except for the locked Asp392 protonation override. Neutral and cationic histidine states (HID, HIE and HIP) were tested. The histidine protonation prior used a reference $\mathrm{p}K_{\mathrm{a}}$ of 6.0; the configurational contribution to the HIP prior relative to a neutral histidine was $RT \ln(10)(\mathrm{pH} - \mathrm{p}K_{\mathrm{a}})$. This is a heuristic model-building criterion rather than a calculation of site-specific $\mathrm{p}K_{\mathrm{a}}$ values.

LEaP initially reconstructed 4,684 hydrogen atoms; the 736 hydrogens associated with unresolved polar sites were then removed for explicit candidate generation. The remaining 3,948 hydrogens were retained. The candidate search comprised 83 protein hydroxyl/thiol sites, ten histidines, the locked carboxylic-acid site, 106 glycan hydroxyls and 268 crystallographic water molecules. Hydroxyl torsions were sampled in 24 orientations at $15^\circ$ intervals. For water, 12 axis directions and two azimuthal rotations generated 24 rigid TIP3P orientations per retained oxygen. In total, 10,999 candidate states over 468 sites were generated (Table S2). The initial inventory additionally identified 48 Asn/Gln flip sites; they were not included in the recorded stage-4 candidate census, so no amide-flip optimization is inferred here.

The initial polar network was constructed with a 3.5 Å heavy-atom cutoff (273 edges, 222 connected components). The environment-aware scoring step expanded this graph to 555 edges and 118 components, with 179 sites in the largest component. The objective combined hydrogen-bond geometry, steric clashes, a buried-unsatisfied-polar-site penalty, electrostatic and histidine protonation priors, competition for common partners

**Table S2:** Candidate census and selected search parameters for protonation and polar hydrogen orientations.

| Site class | Sites | Candidates |
|---|---:|---:|
| Protein OH/SH | 83 | 1,992 |
| Histidine | 10 | 30 |
| Asp392 (locked ASH) | 1 | 1 |
| Glucan OH | 106 | 2,544 |
| Crystallographic waters | 268 | 6,432 |
| Total | 468 | 10,999 |

and catalytic hydrogen-bond preferences. The main configuration parameters are reported in Table S3; full scoring functions and all thresholds are provided in the archived Python implementation and YAML configuration. Exact enumeration was permitted for components with up to six sites and no more than 200,000 joint states; larger components used beam search (width 500). A global polar stride of three was specified. The archived optimization used exact search for 101 components and beam search for 17.

**Table S3:** Principal settings of the environment-aware protonation ranking and clash repair. Weights are coefficients in the heuristic ranking function, not physical interaction energies.

| Criterion | Value | Criterion | Value |
|---|---:|---|---:|
| Interface cutoff (Å) | 6.0 | Candidate-pair cutoff (Å) | 4.2 |
| H-bond search cutoff (Å) | 3.5 | Shared-environment cutoff (Å) | 3.5 |
| Active-site coupling (Å) | 6.0 | Electrostatic cutoff (Å) | 8.0 |
| Ideal H$\cdots$A distance (Å) | 1.85 | Distance width (Å) | 0.45 |
| Maximum H$\cdots$A (Å) | 2.80 | Minimum D–H$\cdots$A angle | $90^\circ$ |
| Burial radius (Å) | 5.0 | Burial neighbor threshold | 18 |
| H-bond reward | 2.5 | Clash weight | 20.0 |
| Buried-unsatisfied weight | 0.6 | Electrostatic scale | 4.0 |
| Shared-partner competition | 1.0 | Catalytic acid/base reward (each) | 2.0 |
| Hard H$\cdots$H cutoff (Å) | 1.40 | Repair beam width | 1500 |

An iterative local clash-repair step was applied after global optimization. The initial 71 hard clashes were eliminated in two iterations, changing 101 sites; 37 soft overlaps remained by the pipeline's diagnostic criterion. The archived heuristic ranking scores before and after repair were $-464.3666$ and $-434.3389$, respectively. These numbers should not be interpreted as physical energies or free energies. The final model contained 9,263 atoms before loop insertion. Four histidines were assigned HID (His107, His167, His359 and His422), and six HIE (His161, His287, His303, His361, His426 and His452); no HIP state was selected.

#### S1.3 Directed hydrogen-bond network

The protonation setup was informed by the cluster-model calculations (Section S14). Three directed hydrogen bonds were imposed as hard geometrical criteria: terminal C:0GB29 O6 to WAT1056, WAT1056 to WAT985, and WAT985 to C:2GB9 O4. The maximum donor–acceptor (D$\cdots$A) and H$\cdots$A distances were 3.50 and 2.50 Å, respectively, and the minimum D–H$\cdots$A angle was $135^\circ$. Either of the equivalent hydrogens of a donor water could satisfy the constraint. All three conditions were met in the optimized stage-5 model and were retained after dry-loop relaxation (Table S4, **Figure S1**). Thus, the initial hydrogen-bond pattern was deliberately prepared; its subsequent persistence or reorganization is an independent question addressed by the dynamical simulations.

**Table S4:** Geometries of the three imposed hydrogen bonds at the end of stage 5 and from the archived loop-minimized dry PDB (min04). Distances and angles were calculated directly from the coordinates; D and A refer to the heavy donor and acceptor atoms, respectively.

| | Stage 5 | | | Loop min04 | | |
|---|---:|---:|---:|---:|---:|---:|
| Donor → acceptor | D–A (Å) | H–A (Å) | Angle ($^\circ$) | D–A (Å) | H–A (Å) | Angle ($^\circ$) |
| C:0GB29 O6 → WAT1056 | 2.696 | 1.736 | 177.4 | 2.682 | 1.712 | 177.6 |
| WAT1056 → WAT985 | 2.614 | 1.841 | 135.7 | 2.629 | 1.843 | 136.1 |
| WAT985 → C:2GB9 O4 | 2.931 | 2.077 | 147.7 | 2.923 | 2.065 | 148.2 |

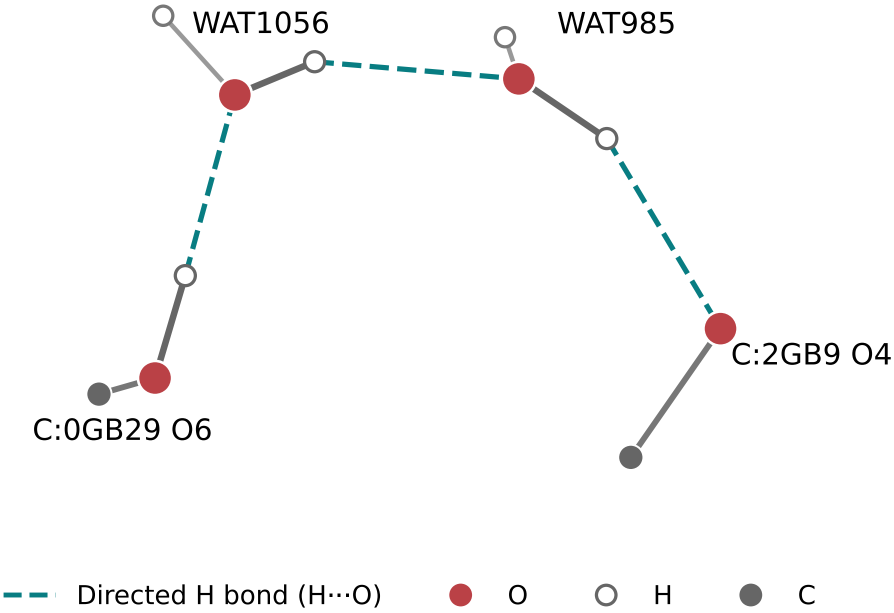


**Figure S1:** Coordinate-derived projection of the directed hydrogen-bond network in the dry min04 model. Solid lines indicate covalent bonds and dashed lines the three imposed hydrogen bonds. Only selected carbon, oxygen and hydrogen atoms are shown. The exact three-dimensional geometries are reported in Table S4.

#### S1.4 Reconstruction and refinement of the missing loop

The missing chain-A segment (native Lys152–Gln158, sequence KGVEGTQ) was identified from the archived full protein sequence (`ASM51527.1.fasta`) and alignment. The loop was inserted between Ala151 and Leu159 using PDBFixer/OpenMM [5, 6] (the exact software versions could not be recovered from the archived records), with the missing-residue definition supplied explicitly. Existing heavy-atom coordinates were preserved during construction (maximum displacement 0.000 Å in the generation log). The raw proposal contained 49 new heavy atoms, with seven contacts shorter than 1.80 Å to resolved protein atoms under the builder's diagnostic definition, and was therefore not used directly for simulations.

The new loop heavy atoms were merged into the protonation-optimized stage-5 model, retaining the other coordinates. LEaP completed the loop hydrogen atoms and generated the unsolvated topology, comprising 9,361 atoms. Loop refinement used nonperiodic energy minimization in the absence of an implicit solvent term (`ntb=0`, `igb=0`), a 12 Å cutoff, and AMBER positional restraints. The archived input sequence through min04 is summarized in Table S5. During min03, the eight $\omega$ dihedrals across the Ala151–Leu159 segment were restrained to trans geometry using AMBER flat-bottom restraints (zero penalty between 170 and $190^\circ$, outer bounds 150 and $210^\circ$, both force constants 50 kcal $mol^{-1}$ $rad^{-2}$). These torsional restraints were removed in min04. The archived outputs record 2,628, 10,000, 15,000 and 10,000 minimization cycles for min01–min04, respectively; the latter three reached their input maxima. The final min04 RMS gradient was 0.0578 kcal $mol^{-1}$ $Å^{-1}$, above the requested threshold of 0.001. The archived geometry diagnostic found no noncovalent loop heavy-atom contacts shorter than 2.00 Å; the restrained heavy atoms moved by only 0.0073 Å RMS relative to the pre-minimization model. The input selected for solvation is the archived `PeOpgD_completed_min04_final.pdb`; a later min05 input exists but is not assumed to be part of the selected route. Across the eight peptide C–N connections between Ala151 and Leu159, the raw proposal distances ranged from 1.289 to 1.415 Å and the min04 distances from 1.331 to 1.342 Å (coordinate-derived). **Figure S2** shows the completed solute and the change in the loop backbone.

#### S1.5 Solvation and topology of the simulation system

The completed, unsolvated model had a net charge of $-12e$ and included the 268 crystallographic waters. Two alternative LEaP preparations were archived. The first applied `solvateOct` with a 10 Å TIP3P buffer, followed by random placement of 12 $Na^+$ counterions (`addIonsRand`, 6 Å minimum ion separation). In the selected v2 preparation, `set default reorder_residues off` was applied, 12 $Na^+$ counterions were added with `addIons2`

**Table S5:** Archived loop-refinement minimization inputs. Steps are input maxima (not measured convergence iterations); SD denotes the initial steepest-descent stage. All residues outside the specified mobile range were positionally restrained. The positional-restraint coefficient was 1,000 kcal $mol^{-1}$ $Å^{-2}$ throughout.

| Stage | Max. steps | SD steps | `drms` | Mobile residues (AMBER) | Extra restraints |
|---|---:|---:|---:|---:|---|
| min01 | 5,000 | 3,000 | 0.05 | 106–112 | None |
| min02 | 10,000 | 5,000 | 0.005 | 105–113 | None |
| min03 | 15,000 | 7,000 | 0.001 | 105–113 | Trans $\omega$ |
| min04 | 10,000 | 4,000 | 0.001 | 105–113 | None |

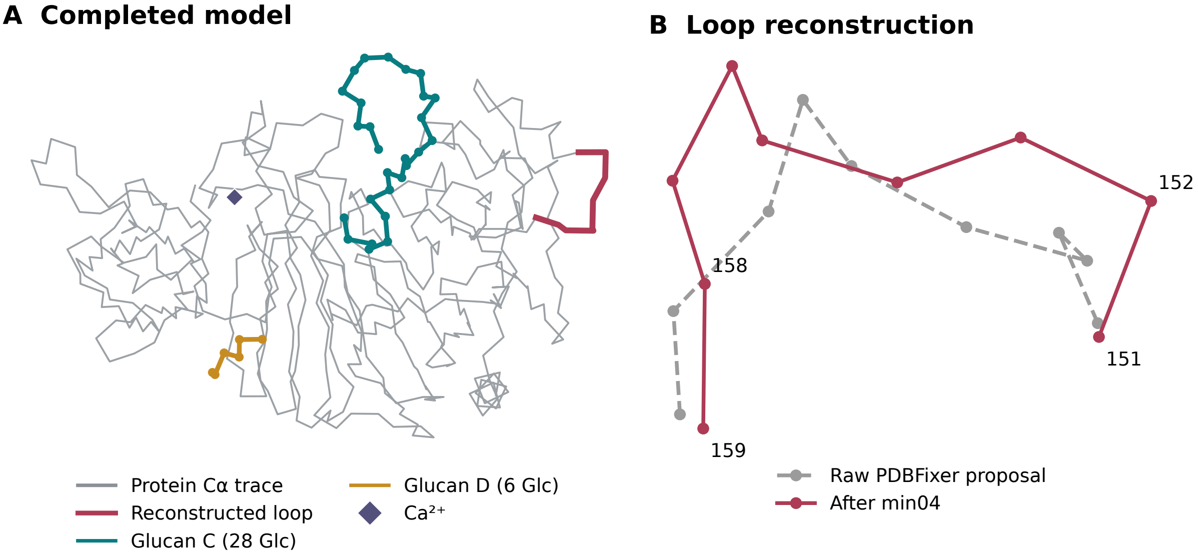



**Figure S2:** Structural preparation of PeOpgD, projected directly from the archived coordinates. (A) Protein C$\alpha$ trace of the loop-completed model, with the two glucan chains represented by their anomeric-carbon traces, the reconstructed loop highlighted, and the retained $Ca^{2+}$ ion indicated. Water molecules are omitted for clarity. (B) C$\alpha$ traces of the initial PDBFixer loop proposal and the min04-relaxed loop in the same coordinate frame. Numbers denote native protein residue indices.

before solvation, and a truncated-octahedral TIP3P box was then generated with the same 10 Å buffer. This order preserved the crystallographic waters. No additional salt concentration was prescribed. The two solvated systems were electrically neutral; their compositions differ because of the order of ion addition and solvation (Table S6). The selected v2 topology is identified by the archived checksum record and the classical analysis inputs. Subsequent solvent relaxation and classical equilibration are described in Section S2.

**Table S6:** Composition of the completed dry model and the two archived TIP3P boxes. The pre-solvation water count is retained in both boxes. Box lengths are the initial topology values, not averages from NPT trajectories. For both periodic boxes, the truncated-octahedral angle is $109.47^\circ$.

| Component | Dry | Solvent-first | Ion-first (v2) |
| --- | ---: | ---: | ---: |
| Protein residues | 493 | 493 | 493 |
| Glucosyl units (two chains) | 34 | 34 | 34 |
| ROH caps | 2 | 2 | 2 |
| $Ca^{2+}/Na^{+}$ ions | 1/0 | 1/12 | 1/12 |
| Crystallographic waters | 268 | 268 | 268 |
| Added TIP3P waters | 0 | 19,269 | 20,034 |
| Total water molecules | 268 | 19,537 | 20,302 |
| Total atoms | 9,361 | 67,180 | 69,475 |
| Net charge ($e$) | $-12$ | 0 | 0 |
| Equal box lengths (Å) | – | 99.068 | 100.002 |

#### S1.6 Reproducibility and provenance

The source coordinates, sequence, scripts and intermediate structural models are provided in repository directory `01_System_preparation`. The complete preparation settings and stage reports reside in `protonation_pipeline_v0.1`; loop construction scripts in `loop_model`; and LEaP commands in `tleap`. The archived input PDB and v2 topology are identified by their SHA-256 checksums. The classical loop-minimization control files reside in `02_Classical_MD`. All distances and graphical projections reported in this section were obtained from the archived coordinates, without new simulations.

### S2 Classical molecular dynamics

#### S2.1 Computational details

The solvated v2 PeOpgD model (Section S1) was subjected to staged minimization, heating, and density and structural equilibration using the Amber24 `pmemd.cuda` implementation [1, 7, 8]. All calculations used the ff19SB/GLYCAM06j-1/TIP3P parameter combination and the ion-first topology described in Section S1. The recorded GPU calculations employed the SPFP precision model. Periodic boundary conditions were used with the truncated-octahedral solvent box, a 10 Å nonbonded cutoff and particle-mesh Ewald electrostatics. For the MD stages, bonds involving H were constrained with SHAKE (`ntc=2`, `ntf=2`, tolerance $10^{-5}$), allowing a 2 fs integration step. Temperature control was effected by Langevin dynamics with collision frequency 2 $\text{ps}^{-1}$. Pressure-controlled stages used isotropic Monte Carlo volume moves (`ntp=1`, `barostat=2`, `mcbarint=100`) at the specified reference pressure of 1 bar (input `pres0=1`, `taup=2` ps). The initial random seed was selected automatically (`ig=-1`); historical outputs retain the generated seed. For example, the npt07 output records seed 456726.

#### S2.2 Solvent minimization

The selected v2 solvation coordinates were minimized in seven consecutive stages (Table S7). With positional restraints on all atoms of the original structural model (AMBER residues 1–798, including the 268 crystallographic waters and calcium ion), the newly introduced solvent and counterions were initially allowed to relax. The restraint coefficient was decreased from 1000 to 1 $\text{kcal mol}^{-1}\ \text{Å}^{-2}$, followed by unrestricted minimization of the entire system. All stages used periodic conditions (`ntb=1`) and a 10 Å cutoff. A target RMS gradient of 0.05 $\text{kcal mol}^{-1}\ \text{Å}^{-1}$ was set. The first stage reached its maximum cycle count without attaining this criterion; the continuation reached it. The final restart, `min06_unrestrained.rst7`, was the starting structure for both heating protocols.

**Table S7:** Solvent minimization sequence. Positional restraint coefficients are in kcal $mol^{-1}$ $Å^{-2}$. SD denotes the prescribed initial steepest-descent cycles. Actual final cycles and RMS gradients are extracted from the AMBER final-results blocks.

| Stage | Restraint | Max. cycles | SD cycles | Actual cycles | Final RMS gradient |
|---|---:|---:|---:|---:|---:|
| min01 | 1000 | 5000 | 2500 | 5000 | 0.15347 |
| min01b | 1000 | 10000 | 500 | 32 | 0.04599 |
| min02 | 100 | 10000 | 1000 | 42 | 0.04554 |
| min03 | 25 | 10000 | 1000 | 73 | 0.04903 |
| min04 | 5 | 15000 | 1500 | 361 | 0.04922 |
| min05 | 1 | 20000 | 2000 | 803 | 0.04976 |
| min06 | 0 | 20000 | 2000 | 1685 | 0.04962 |

#### S2.3 Heating and equilibration pathways

Two 100-ps NVT heating runs from 10 to 300 K were archived; the selected heating trajectory (heat01b) included positional restraints on the nonhydrogen atoms of residues 1–798 and all atoms of the two catalytic water molecules (AMBER indices 715 and 786). The subsequent NPT density equilibration retained these restraints (npt01, 100 ps). A branch (npt02) reduced the restraint coefficient, whereas the retained pathway instead progressed directly from npt01 to npt03, replacing positional restraints with flat-bottom distance restraints on the proton relay (200 ps). In npt04 (200 ps), angular restraints were added to the two water-mediated hydrogen bonds.

Several alternative trajectories were initiated directly from the npt04 restart at an absolute simulation time of 600 ps: npt05 (1 ns, same restraints as npt04), npt06 (20 ns, with an additional restraint on the Asp392 side-chain acid dihedral) and npt07 (20 ns, additionally restraining the Asp392 donor–acceptor distance to the glycosidic oxygen). npt08 extended npt07 for 30 ns without changing the restraint model. The resulting selected 50-ns NPT trajectory (npt07+npt08) followed 0.6 ns of heating and early equilibration; the overall continuous selected pathway therefore spans 50.6 ns. The other branches are not included in this duration. The parent restart of every run was verified from the file-assignment block of its original AMBER output rather than inferred from the stage names (Table S8).

**Table S8:** Classical MD protocols and their verified restart ancestry. The selected continuous pathway is bold. All planned integration steps were attained in the corresponding archived outputs. The saved interval is that of the original, not the reduced repository trajectory. Position restraints apply to the model heavy atoms, plus both full relay waters from heat01b onwards where specified.

| Stage | Parent | Ensemble | Duration | Save (ps) | Restraints |
|---|---|---|---|---:|---|
| heat01 | min06 | NVT | 100 ps | 0.2 | Positions (5) |
| **heat01b** | min06 | NVT | 100 ps | 0.2 | Positions (5), waters |
| **npt01** | heat01b | NPT | 100 ps | 0.2 | Positions (5), waters |
| npt02 | npt01 | NPT | 200 ps | 0.2 | Positions (1), waters |
| **npt03** | npt01 | NPT | 200 ps | 0.2 | Relay H···A |
| **npt04** | npt03 | NPT | 200 ps | 0.2 | Relay H···A + angles |
| npt05 | npt04 | NPT | 1 ns | 0.5 | As npt04 |
| npt06 | npt04 | NPT | 20 ns | 2.0 | As npt04 + acid dihedral |
| **npt07** | npt04 | NPT | 20 ns | 2.0 | As npt06 + acid D···A |
| **npt08** | npt07 | NPT | 30 ns | 2.0 | As npt07 |

#### S2.4 Local restraints on the catalytic network

The relay restraints preserve a chemically motivated arrangement prepared in Section S1. R1 denotes C:0GB29 O6–H6O···WAT1056 O; R2 denotes WAT1056 O–H1···WAT985 O; and R3 denotes WAT985 O–H2···C:2GB9 O4. The AMBER atom indices and complete restraint parameters are given in Table S9. Distances were restrained in the original full topology, not the renumbered reduced trajectories. Beginning at npt04, the R2 and R3 donor–hydrogen–acceptor angles were restrained below the flat-bottom lower boundary ($135^\circ$); no corresponding angular restraint was applied to R1. The Asp392 syn dihedral (OD1–CG–OD2–HD2) was restrained in npt06–npt08. For npt07 and npt08 the additional catalytic acid restraint joins two heavy atoms, Asp392 OD2 and glycosidic O2 of AMBER residue 501, rather than directly restraining the acidic hydrogen. No glycosidic-cleavage coordinate or pyranose puckering angle was restrained in the listed inputs.

**Table S9:** AMBER flat-bottom restraint parameters. The energy-free interval is $r_2$–$r_3$; $r_1$ and $r_4$ are outer bounds. Distances are in Å, angular boundaries in degrees; coefficients $k_2, k_3$ are in kcal $mol^{-1}$ $Å^{-2}$ (distances) or kcal $mol^{-1}$ $rad^{-2}$ (angles and torsions). Atom indices refer to the full v2 topology.

| Restraint | Atom indices | $r_1$ | $r_2$ | $r_3$ | $r_4$ | $k_2$ | $k_3$ |
|---|---|---:|---:|---:|---:|---:|---:|
| R1 H···A | 8415,9323 | 1.3 | 1.5 | 2.3 | 2.6 | 5 | 5 |
| R2 H···A | 9324,9110 | 1.3 | 1.5 | 2.3 | 2.6 | 5 | 5 |
| R3 H···A | 9112,7998 | 1.3 | 1.5 | 2.3 | 2.6 | 5 | 5 |
| R2 angle | 9323,9324,9110 | 90 | 135 | 179.9 | 180 | 5 | 0 |
| R3 angle | 9110,9112,7998 | 90 | 135 | 179.9 | 180 | 5 | 0 |
| Asp392 dihedral | 5474,5473,5475,5476 | −80 | −40 | 40 | 80 | 50 | 50 |
| Acid OD2···O2 | 5475,7985 | 2.2 | 2.5 | 3.4 | 3.8 | 10 | 10 |

#### S2.5 Structural stability during the selected 50-ns trajectory

The original npt07 and npt08 trajectories were analyzed together with CPPTRAJ v5.1.0 [9]. Coordinates were imaged around protein residues 1–493 and aligned to the npt04 starting restart using backbone atoms C, C$\alpha$ and N. Protein heavy-atom and glucan RMSDs were evaluated in this protein-aligned frame without additional fitting. Separate self-fitted RMSDs quantify the internal deformation of each glucan or selected fragment; these calculations were made without changing the aligned coordinates for subsequent analyses. The full long chain C spans AMBER residues 494–522 and the short chain D spans 523–529 (including the reducing-end ROH caps). The protein-bound region and the catalytic region were defined by AMBER residues 494–509 and 498–503, respectively. RMSFs were computed by residue for heavy atoms from the protein-backbone-aligned trajectory.

In the 50-ns segment, mean temperature and density were 300.00 K and 1.02860 g $cm^{-3}$, respectively (standard deviations 1.10 K and 0.00179 g $cm^{-3}$, calculated over the 5,000 printed MD records). The protein-backbone RMSD was $1.42 \pm 0.21$ Å and the heavy-atom RMSD $1.89 \pm 0.21$ Å (mean $\pm$ population standard deviation over 25,000 stored frames; the standard deviations describe fluctuations rather than uncertainties of the means). The backbone remained within 0.47–2.16 Å of the reference (**Figure S3**). The long and short glucan chains displayed larger displacement relative to the protein than internal displacement after self-fitting. The difference is particularly pronounced for chain D (mean 2.46 versus 1.28 Å), while the catalytic fragment of chain C remained comparatively localized (0.82 versus 0.65 Å). The minimum heavy-atom distance from chain D to the selected catalytic region (residues 346, 498–503, 715 and 786) was 10.20 Å across the archived trajectory. These diagnostics distinguish whole-chain rearrangement from localized motion near the catalytic site, rather than requiring identical RMSDs for both chains.

The mean per-residue protein RMSF was 1.02 Å, with the maximum of 4.21 Å at Gln158, in the reconstructed loop. The glucosyl-unit RMSFs (excluding the two ROH caps) averaged 1.31 Å. **Figure S4** shows the fluctuations by native protein residue and by AMBER glucan residue. These diagnostics summarize structural stability under the imposed local restraints; they do not establish convergence of all conformational populations.

#### S2.6 Catalytic geometry and glucan conformation

The relay H···A distances and D–H···A angles were monitored directly from the original CPPTRAJ time series. All three mean H···A distances were approximately 1.9 Å (Table S10). The simultaneous criterion H···A $\leq 2.5$ Å and D–H···A $\geq 135^\circ$ was satisfied for R1, R2 and R3 in 93.5, 91.2 and 94.7% of frames, respectively, and for all three at once in 81.4% of frames. This is a two-coordinate diagnostic using fixed hydrogen identities, not an unrestricted hydrogen-bond occupancy (the third D···A criterion used in Section S1 was not included in the available 50-ns relay time series). The acid OD2···O2 distance was inside its restraint-free interval (2.5–3.4 Å) in 99.2% of frames, and the acid dihedral within $\pm 40^\circ$ in 99.1%. The glycosidic scissile bond (501:O2–502:C1) remained intact at 1.479 Å on average. These results document the behavior of the prepared catalytic network under restraints rather than demonstrating spontaneous assembly of a reactive complex.

The pyranose ring of the $-1$ glucosyl residue (AMBER 502) was characterized with the CPPTRAJ six-membered Cremer–Pople implementation [9, 10], using the explicit cyclic ordering O5–C1–C2–C3–C4–C5, with `range360` for the phase. The mean reported phase $\phi$ and polar angle $\theta$ were 90.6 and $108.3^\circ$, respectively, with standard deviations 8.5 and $7.0^\circ$. We retain the CPPTRAJ angular convention, without translating it into the convention of the subsequent free-energy projections or assigning a named conformer from numerical angles alone. The phase and polar-angle traces are shown in **Figure S5**; no free-energy surface is inferred from this restricted classical trajectory.

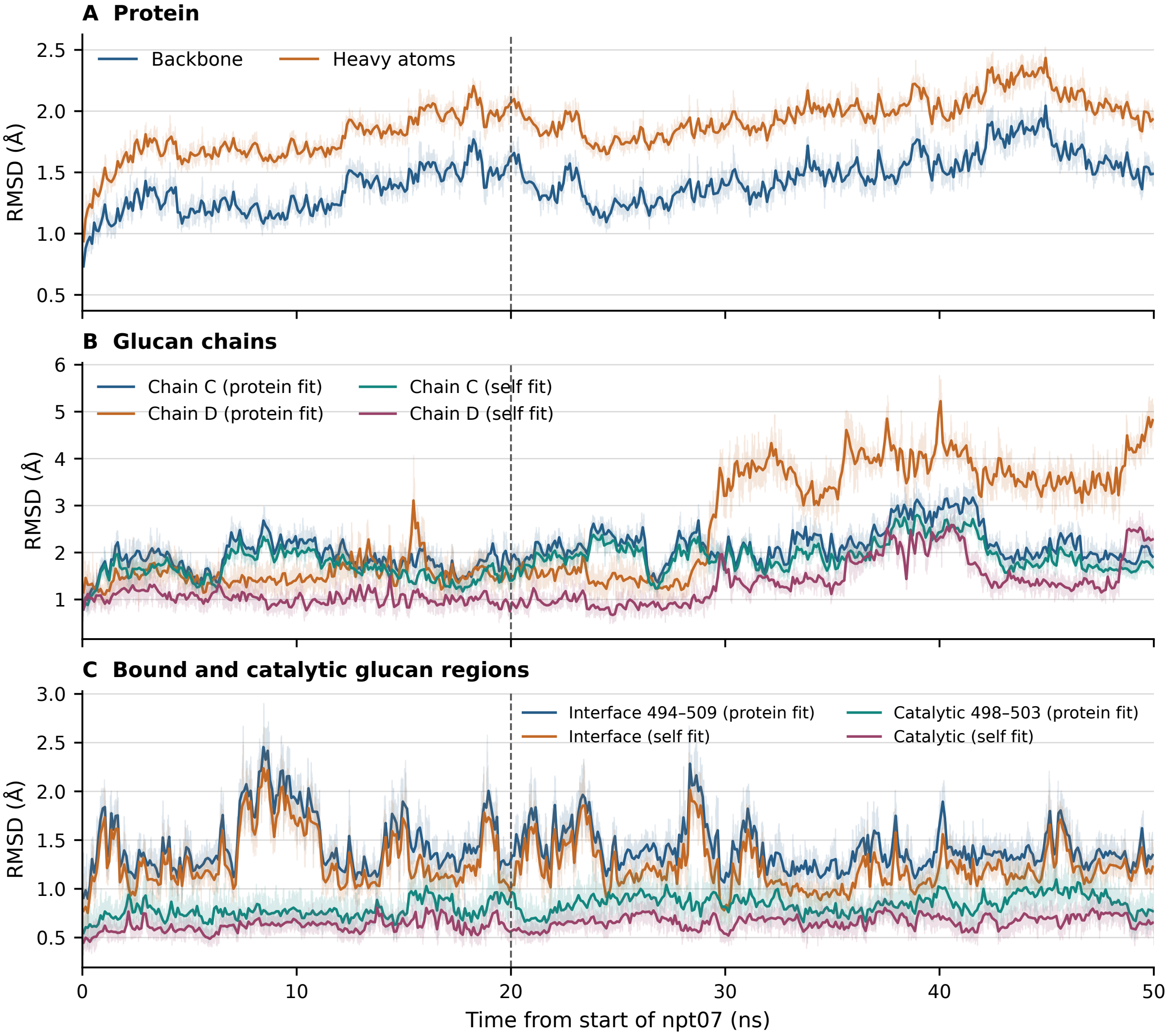


**Figure S3:** Structural RMSDs during the selected 50-ns classical trajectory: (A) protein backbone and heavy atoms; (B) the two glucan chains relative to the protein and after self-fitting; (C) the protein-bound and catalytic glucan regions. Pale trajectories show all original frames (one every 2 ps); curves show nonoverlapping 0.1-ns arithmetic means. The dashed line at 20 ns marks continuation from npt07 to npt08, not an independent replicate. The reference is the npt04 restart.

**Table S10:** Catalytic geometry from 25,000 original 2-ps frames of the npt07+npt08 trajectory. Values are means and population standard deviations.

| Observable | Mean | SD |
| --- | ---: | ---: |
| R1 H···A (Å) | 1.901 | 0.269 |
| R2 H···A (Å) | 1.909 | 0.186 |
| R3 H···A (Å) | 1.869 | 0.163 |
| R1 D–H···A (°) | 157.09 | 20.29 |
| R2 D–H···A (°) | 155.94 | 13.63 |
| R3 D–H···A (°) | 157.55 | 12.18 |
| Asp392 OD2···O2 (Å) | 2.846 | 0.169 |
| Asp392 HD2···O2 (Å) | 2.001 | 0.233 |
| Asp392 D–H···A (°) | 149.53 | 15.73 |
| Asp392 OD1–CG–OD2–HD2 (°) | 15.23 | 10.53 |
| Scissile O2–C1 (Å) | 1.479 | 0.032 |

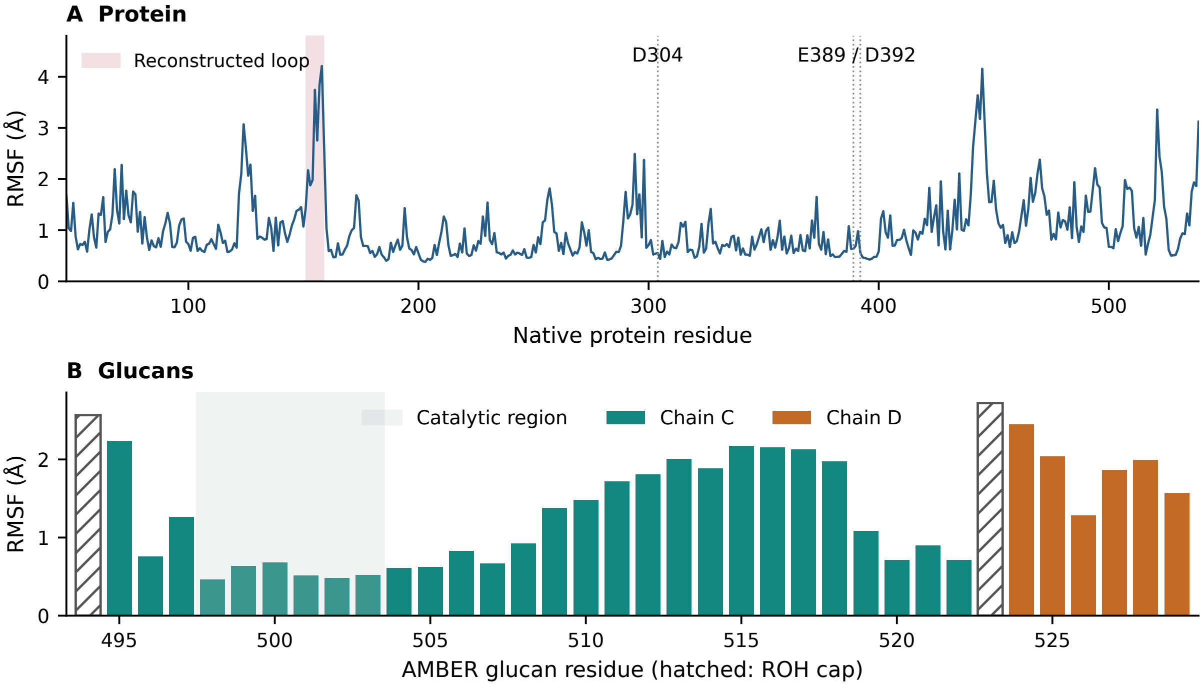


**Figure S4:** Heavy-atom RMSF by residue in the protein-aligned 50-ns trajectory. (A) Protein in native numbering; shading indicates residues 152–158 and dotted lines locate Asp304, Glu389 and Asp392. (B) Glucan chains in AMBER numbering, with the catalytic segment 498–503 shaded and ROH caps hatched.

#### S2.7 Snapshot selection and reproducibility

The archived comparative analysis contains geometries for snapshots extracted at 20 and 45 ns relative to the start of npt07. Their reported values agree with the corresponding original trajectory frames (10,000 and 22,500) within the rounding of the archived PDB coordinates. The relay2 H$\cdots$A distance, for example, was 1.847 and 2.444 Å, respectively, while the D392 acid-to-glycosidic O2 H$\cdots$A distance was 1.809 and 2.079 Å. These are distinct snapshots considered for subsequent QM/MM preparation; the two snapshots should not be treated as independent classical trajectories.

The archived classical inputs, job scripts, original outputs, restraint files and CPPTRAJ scripts are in `02_Classical_MD`. The deposited trajectories are reduced uniformly to 500 frames per stage (8,562 atoms; original keep mask `:1-529,715,786`): the original npt07 and npt08 trajectories contain 10,000 and 15,000 frames and were retained at strides 20 and 30 (40 and 60 ps intervals). Thus the deposited reduced trajectories are suitable for visualization and sampled analyses with the correct atom and frame maps; the numerical statistics and figures here use the archived original full-resolution analysis results. The original complete topology and final restarts remain in the repository. The per-trajectory atom/residue maps and `00_Provenance/frame_mapping.tsv` specify the correspondence with the original frames.

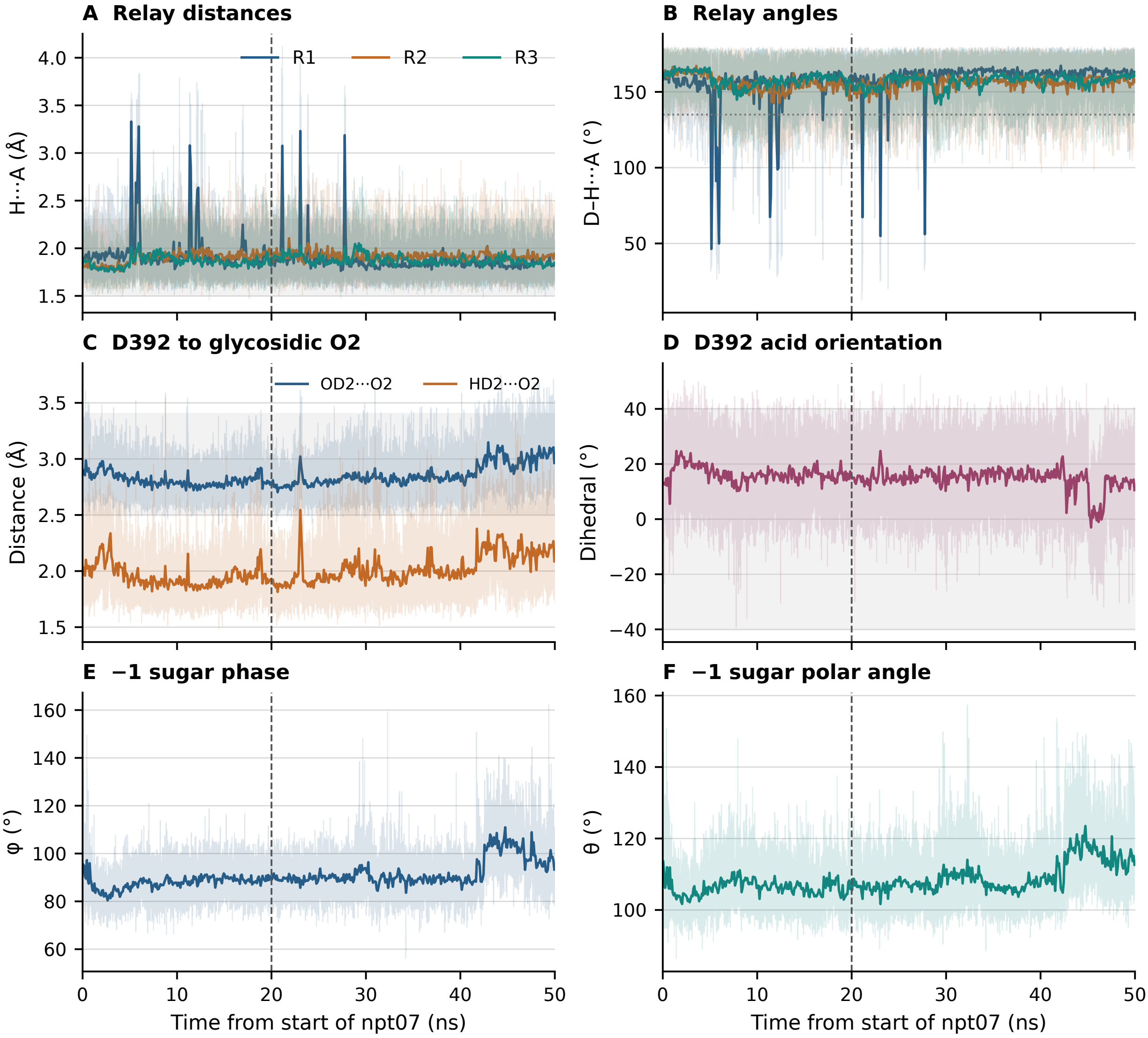


**Figure S5:** Evolution of catalytic geometry over the selected 50-ns classical trajectory. (A) Relay H···A distances R1–R3; shading denotes the shared flat-bottom interval (1.5–2.3 Å). (B) D–H···A angles; dotted line denotes the $135^\circ$ lower angular boundary imposed on R2 and R3 only. (C) D392 acid donor–acceptor and H–acceptor distances; shading applies to the heavy-atom distance only. (D) D392 acid dihedral, with the restrained flat-bottom range indicated. (E,F) CPPTRAJ Cremer–Pople angular coordinates of the $-1$ glucosyl ring. Pale traces show original 2-ps frames; darker traces indicate 0.1-ns arithmetic means. Vertical dashed lines mark the 20-ns continuation.

### S3 QM/MM equilibration of the non-reactive complex

#### S3.1 Common QM/MM computational details

The QM/MM simulations employed Amber22 `sander` and the QM_eMMa interface [1, 11], which implements the external-QM protocol using a persistent GPU4PySCF process rather than the TeraChem electronic-structure program itself [12, 13]. The QM subsystem was described at the PBE/def2-SVP level [14, 15]. The archived input files request electronic embedding (`qmmm_int=1`), an explicit QM/MM electrostatic cutoff (`qmcut=10.0` Å except where indicated), no QM Ewald summation (`qm_ewald=0`) and no QM SHAKE (`qmshake=0`). The MM environment retained the parameterization of Section S1, periodic boundaries, PME electrostatics and a 10 Å MM nonbonded cutoff. Covalent boundaries were capped with hydrogen link atoms (`lnk_method=1`; printed link bond length 1.090 Å). The program uniformly adjusted MM charges to conserve the specified overall system charge (`adjust_q=2`); `qxd=.true.` was also set in the inputs. No empirical electronic-structure dispersion correction was requested in the archived interface input (`dftd no`).

QM_eMMa v0.1.0 is identified in the recorded NRC daemon metadata. The archived job configurations used density fitting, the previous density matrix as an initial guess for successive SCF solutions, a target energy convergence tolerance of $10^{-9}$ $E_{\mathrm{h}}$ and a PySCF numerical integration grid at level 2. The maximum number of SCF iterations was 100 for the initial NRC and RC NPT/01 calculations, and 200 for subsequent historical equilibration and path-development runs. The exact underlying PySCF/GPU4PySCF release numbers were not recovered from these run records. The external bridge used named FIFOs and a persistent daemon; the TeraChem-format files in the archive document the exchange protocol, not the identity of the QM engine. The printed QM coordinates, including link atoms, and the explicit AMBER QM mask were used to independently verify the system sizes (Table S11).

All MD stages in Sections S3–S5 used a 1-fs integration step, Langevin temperature control with collision frequency 1 $\mathrm{ps}^{-1}$, and no bond constraints (`ntc=1, ntf=1`). Coordinates were saved every 100 steps (0.1 ps). PLUMED [16] recorded additional geometrical observables at the intervals specified below. The historical Amber22 and PLUMED installation paths are preserved in the job scripts; PLUMED 2.9.0 was specified for the NRC and initial RC equilibration and steering, and 2.8.0 for the MTD_01 calculation. The trajectory lengths discussed below distinguish the requested run lengths from the actually archived and accepted intervals.

**Table S11:** Composition of the three historical QM regions. Protein names are native residue numbers (AMBER indices in parentheses). Glucan and water indices are those in the full AMBER topology. Entries give the number of real QM atoms selected from each residue; explicit atom selections are preserved in the archived `qmmask`. The link-atom counts are confirmed from the AMBER outputs. The later R363-free model retains the eight atoms added from residue 520, in contrast to the initial NRC.

| Component | NRC | RC with R363 | R363-free path |
| --- | ---: | ---: | ---: |
| Asp304 (258), side chain | 6 | 6 | 6 |
| Arg363 (317), side chain | – | 18 | – |
| Asp392 (346), protonated side chain | 7 | 7 | 7 |
| Glucan 500, C2/H2/O2 | 3 | 3 | 3 |
| Glucan 501, whole residue | 21 | 21 | 21 |
| Glucan 502, whole residue | 21 | 21 | 21 |
| Glucan 503, C1/H1/O5/C5/H5 | 5 | 5 | 5 |
| Glucan 520, C3/H3/O3/H3O/C4/H4/O4/H4O | – | 8 | 8 |
| Glucan 521, C2/H2/O2 | 3 | 3 | 3 |
| Glucan 522, whole residue | 22 | 22 | 22 |
| Waters 715 and 786 | 6 | 6 | 6 |
| Real QM atoms | 94 | 120 | 102 |
| Hydrogen link atoms | 9 | 12 | 11 |
| Total atoms in electronic calculation | 103 | 132 | 113 |
| QM charge ($e$) | −1 | 0 | −1 |
| Spin multiplicity | 1 | 1 | 1 |

#### S3.2 NRC model and equilibration protocol

The system-A non-reactive complex (NRC) was initialized from the 20-ns classical snapshot described in Section S2. The SHA-256 digest of the QM/MM starting restart matches both the archived classical snapshot restart and the named replica-A restart exactly. System B is not part of this analysis. The initial QM region comprises the two catalytic Asp side chains, segments of glucan chain C and the two crystallographic relay waters, giving 103 atoms including link atoms. The total QM charge is $-1$ and the multiplicity is one. Neither the Arg363 side chain nor the neighboring eight-atom glucan-520 fragment belongs to this initial region.

Fresh velocities were generated at 100 K (`irest=0, ntx=1`); under constant volume the thermostat target increased linearly from 100 to 300 K over 5 ps and remained at 300 K for another 5 ps. The 10,000 requested steps were completed normally. The PLUMED file used `UNITS LENGTH=A ENERGY=kcal/mol TIME=fs` and monitored the distances of Table S12 and the Cremer–Pople ring coordinates [10] of glucosyl residue 502 (O5–C1–C2–C3–C4–C5) every 1 fs. The PLUMED input contains no bias or geometrical restraint; the positional restraints used during classical MD were not carried over.

**Table S12:** Distances monitored in the NRC and used subsequently in reaction-coordinate construction. All atom indices are 1-based in the original full AMBER topology. Means and population standard deviations (Å) are calculated over unique PLUMED timestamps spanning 0–9.999 ps. The water indices are AMBER residue indices. Later simulations also consider the alternative hydrogen of either relay water and both carboxylate oxygens of D304.

| Label | Definition | Atom indices | Mean | SD |
|---|---|---|---|---|
| $d_1$ | D392 OD2–HD2 | 5475, 5476 | 1.017 | 0.031 |
| $d_2$ | D392 HD2$\cdots$O2(501) | 5476, 7985 | 1.965 | 0.399 |
| $d_3$ | O2(501)–C1(502) | 7985, 7986 | 1.441 | 0.052 |
| $d_4$ | C1(502)$\cdots$O6(522) | 7986, 8414 | 3.761 | 0.211 |
| $d_5$ | O6(522)–H6O(522) | 8414, 8415 | 1.005 | 0.030 |
| $d_6$ | H6O(522)$\cdots$O(W786) | 8415, 9323 | 1.666 | 0.119 |
| $d_7$ | O(W786)–H1(W786) | 9323, 9324 | 1.006 | 0.028 |
| $d_8$ | H1(W786)$\cdots$O(W715) | 9324, 9110 | 1.703 | 0.116 |
| $d_9$ | O(W715)–H2(W715) | 9110, 9112 | 1.005 | 0.032 |
| $d_{10}$ | H2(W715)$\cdots$O4(502) | 9112, 7998 | 1.750 | 0.160 |
| $d_{11}$ | O4(502)–H4O(502) | 7998, 7999 | 1.040 | 0.038 |
| $d_{12}$ | H4O(502)$\cdots$D304 OD1 | 7999, 4103 | 2.802 | 0.170 |

#### S3.3 Structural evolution of the NRC

**Figure S6** follows the acid and nucleophile geometry during the 10-ps run. The scissile bond remained intact ($d_3 = 1.44 \pm 0.05$ Å), while the mean anomeric-carbon-to-nucleophilic-oxygen distance was 3.76 Å. During the second 5 ps, the mean acid H$\cdots$O2 distance increased to 2.20 Å and the mean nucleophilic approach distance was 3.81 Å. Three water-mediated H$\cdots$A contacts remain comparatively short, whereas the fixed H4O(502)$\cdots$D304 OD1 distance averages 2.80 Å (2.87 Å during the last 5 ps). This describes the incomplete preorganization of the acid/relay network, without claiming that all hydrogen-bond alternatives or equilibrium populations have been explored.

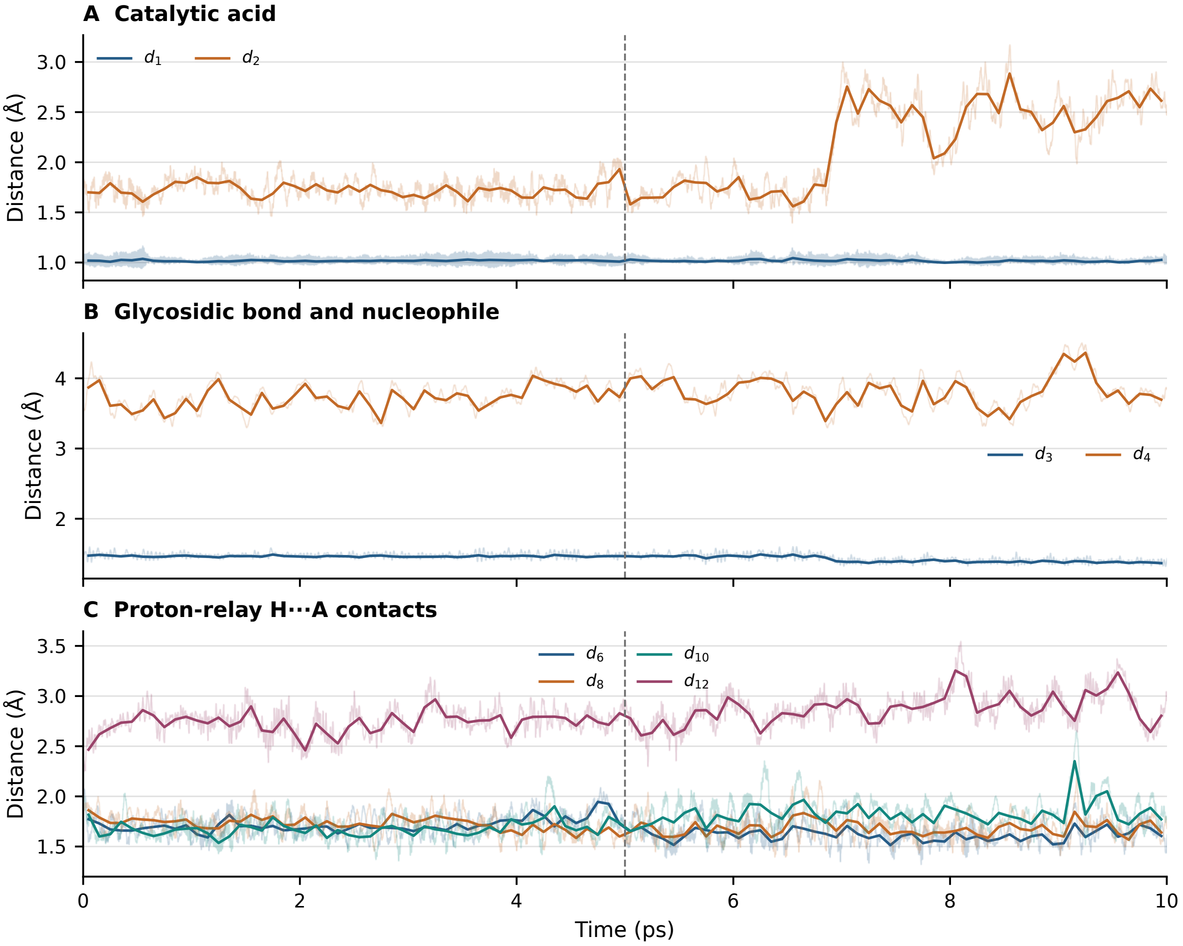


**Figure S6:** QM/MM equilibration of the NRC. (A) Catalytic acid distances $d_1$ and $d_2$; (B) scissile and forming-bond distances $d_3$ and $d_4$; (C) selected proton-relay H$\cdots$A distances $d_6$, $d_8$, $d_{10}$ and $d_{12}$. Definitions are in Table S12. Pale traces show unique original 1-fs samples; darker traces are nonoverlapping 0.1-ps means. The dashed line marks the end of the thermostat ramp.

For structural comparison the 100 saved coordinate frames were reanalyzed using CPPTRAJ with protein-backbone alignment to the first saved frame (0.1 ps), following imaging about the protein. Protein heavy-atom, chain-C and chain-D heavy-atom and catalytic-fragment (residues 498–503) RMSDs were then computed without additional fitting. Mean RMSDs were 0.43, 0.54, 0.53, 0.46 and 0.48 Å for protein backbone, protein heavy atoms, chain C, chain D and catalytic fragment, respectively (**Figure S7**). These short-time RMSDs use a different reference from the classical trajectory and the RC analysis. A pronounced ring relaxation towards the north polar region occurs near 6.7–7.0 ps. The mean polar angle changes from $68.0^\circ$ over 0–6.5 ps to $9.9^\circ$ over 7–10 ps, while the mean ring amplitude remains approximately 0.60 Å. In the same intervals the mean $d_2$ increases from 1.72 to 2.52 Å, whereas $d_4$ changes little (3.75 to 3.80 Å). This coincident acid disengagement and ring relaxation is consistent with the non-reactive character of the relaxed geometry, but does not establish a causal or equilibrium relationship. Temperature approached the 300 K target; mean printed temperature in the second 5 ps was 288.3 K and the final reported value was 299.1 K. These data describe the initial QM/MM relaxation, not convergence of the non-reactive basin distribution. The full reduced coordinate trajectory and the original high-frequency PLUMED data are archived under `03_NRC_preparation`.

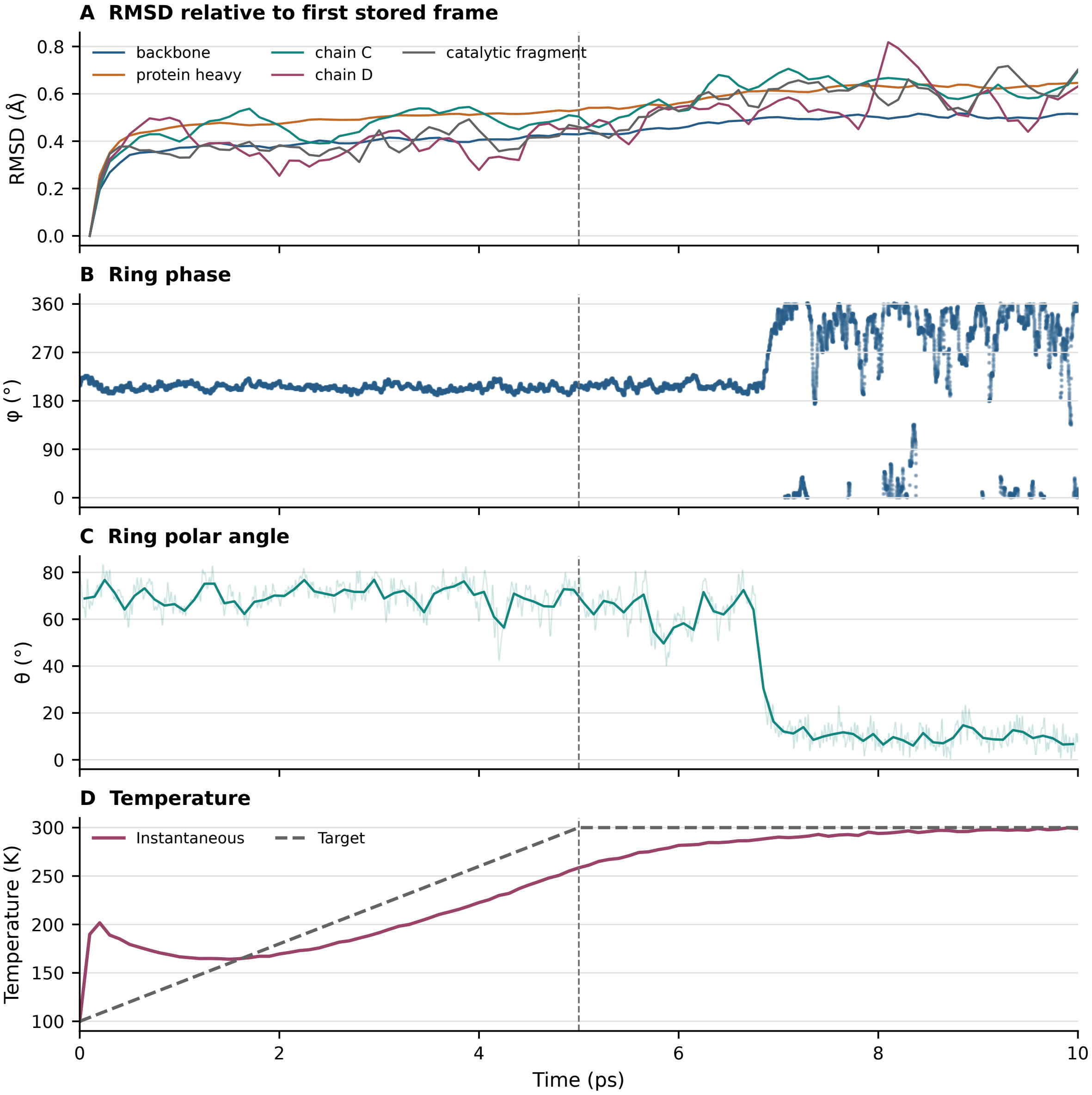


**Figure S7:** Structural and thermal relaxation of the NRC. (A) RMSDs using protein-backbone alignment to the first stored frame; (B,C) PLUMED Cremer–Pople phase and polar angles (radians converted to degrees, phase presented modulo $360^\circ$); (D) printed instantaneous temperature and prescribed thermostat target. The angles are displayed directly, without translating them to a conformer population or free-energy surface. Dashed vertical lines mark 5 ps.

### S4 QM/MM equilibration of the reactive complex

#### S4.1 Preparation and historical QM region

The initial reactive-complex (RC) preparation used a locally reorganized solvated model and an enlarged QM region (Table S11). Relative to the NRC, the additional QM atoms were the Arg363 side chain (AMBER 317) and the C3/O3 and C4/O4 hydroxyl groups of glucosyl residue 520 with their attached hydrogens. This model contains 120 real QM atoms and 12 hydrogen link atoms; its QM charge is zero and its spin multiplicity one. The local hydrogen-bond geometry was monitored with particular attention to water 786, the neighboring sugar 520, water 715, Tyr360 (AMBER 314) and the Glu389 backbone/carboxylate environment. The NPT/01 PLUMED comments identify the starting model as a reoriented structure involving Tyr360 and water 715. The archived SANDER output instead names the input restart as `PeOpgD_min04_TIP3P_oct10_v2.rst7`; the available records do not establish the upstream coordinate-editing sequence or a direct restart from the NRC in Section S3. We therefore document the RC equilibration as a separately prepared starting geometry rather than a continuous extension of the NRC.

#### S4.2 Equilibration sequence and restraints

The electronic-structure and integration settings were as in Section S3, with the larger neutral QM region. The first constant-pressure stage regenerated velocities at 300 K; the following stages retained velocities (`irest=1, ntx=5`). The NPT stages used isotropic pressure regulation (`ntp=1`, `pres0=1.0`, `taup=2.0` ps, printed compressibility 44.6). NPT/02 temporarily increased the QM/MM cutoff to 12 Å; the subsequent NVT calculations restored 10 Å. The actual accepted segments, confirmed both by the restart hashes and the archived CPPTRAJ concatenation input, are listed in Table S13. The first two NPT segments and NVT/01 encountered an external-QM interface error. Rather than treating every trajectory frame written before the error as accepted, the restart generation and continuation selected the intervals from the archived combined-trajectory recipe. NVT/00 and NVT/02 completed normally. The NVT progress record confirms that 3.2 and 6.8 ps were accepted from NVT/01 and NVT/02, respectively. In total 11 ps NPT and 20 ps NVT were accepted, namely 31 ps and 310 saved frames. All successive archived restarts match the following starting restart byte-for-byte.

**Table S13:** RC equilibration chronology. Requested and accepted durations are in ps. The final printed absolute times (MD output) may exceed the accepted times. Accepted intervals are taken from the archived combined-trajectory recipe and verified restart ancestry. The MD outputs that end early are not counted as completed runs.

| Stage | Requested | Accepted | Accepted end | Printed end | QM cut (Å) | Outcome |
|---|---:|---:|---:|---:|---:|---|
| NPT/01 | 50 | 8.0 | 8.0 | 8.6 | 10 | Interrupted |
| NPT/02 | 10 | 3.0 | 11.0 | 11.5 | 12 | Interrupted |
| NVT/00 | 10 | 10.0 | 21.0 | 21.0 | 10 | Completed |
| NVT/01 | 10 | 3.2 | 24.2 | 24.2 | 10 | Interrupted |
| NVT/02 | 6.8 | 6.8 | 31.0 | 31.0 | 10 | Completed |

The early RC NPT runs and NVT/00 restrained two contacts to preserve the intended water orientation. Their upper-wall coefficients were strengthened in NPT/02 and NVT/00. In the final 10-ps NVT sequence, the restraint model was revised: the first contact was allowed to extend to 2.20 Å, the W786 H2 contact was switched from glucan-520 O3 to O4, and an upper wall was added to W786 H1$\cdots$W715 O. Exact definitions and parameters are given in Table S14. For an active upper wall at $a$, PLUMED applied $V(x) = K \max(0, (x-a)/\epsilon)^2$, with $\epsilon = 1$ Å and zero offset, where $K$ is in kcal $mol^{-1}$. These are upper-wall biases, not harmonic positional restraints. No external bias was applied directly to $d_1$–$d_4$ or the ring puckering coordinates in these equilibration inputs.

**Table S14:** PLUMED upper-wall parameters in RC equilibration. Each entry gives the boundary $a$ (Å) and coefficient $K$ (kcal $mol^{-1}$); dashes indicate inactive restraints. The two water indices refer to the full AMBER topology.

| Distance | Atom indices | NPT/01 | NPT/02, NVT/00 | NVT/01–02 |
|---|---|:---:|:---:|:---:|
| H6O(522)$\cdots$O(W786) | 8415,9323 | 2.00, 25 | 2.00, 100 | 2.20, 25 |
| H2(W786)$\cdots$O3(520) | 9325,8380 | 2.20, 25 | 2.20, 100 | – |
| H2(W786)$\cdots$O4(520) | 9325,8376 | – | – | 2.00, 25 |
| H1(W786)$\cdots$O(W715) | 9324,9110 | – | – | 2.00, 25 |

#### S4.3 Geometry and structural stability

PLUMED sampled the first 21 ps every 10 fs and the final 10 ps every 1 fs. For time series we used unique local timestamps, restricted each segment to its accepted half-open interval $[0, t_{\text{accepted}})$, and offset by its accepted starting time, avoiding both double counting and inclusion of the rejected tail. For the final NVT/02 interval the mean $d_1$, $d_2$, $d_3$ and $d_4$ distances were 1.01, 1.89, 1.46 and 3.61 Å, respectively. The relay contacts W786 H1$\cdots$W715 O, W715 H2$\cdots$O4(502) and H4O(502)$\cdots$D304 OD2 averaged 1.88, 1.69 and 1.59 Å. The preference for approaching the OD2 rather than OD1 oxygen of D304 is explicit in the archived dual-oxygen analysis: the latter distance averaged 2.88 Å over NVT/02. Compared with the initial fixed-identity NRC relay (Section S3), the prepared RC maintains a short H4O–base contact, but the QM regions and restraint conditions differ; this is not a controlled free-energy comparison.

The archived CPPTRAJ analysis used the initial MIN04 restart as its reference, not the first stored frame. After imaging, the protein C$\alpha$, protein heavy-atom, and individual glucan heavy-atom RMSDs were calculated by fitting each selected group independently; an additional total-solute RMSD was obtained without further fitting after protein C$\alpha$ alignment. The mean protein C$\alpha$ and heavy-atom RMSDs over the 310 frames were 0.98 and 1.17 Å, with mean self-fitted RMSDs of 0.80 and 0.89 Å for chains C and D. The mean total-solute heavy-atom RMSD after protein C$\alpha$ alignment was 1.17 Å. The puckering traces are given as the directly monitored

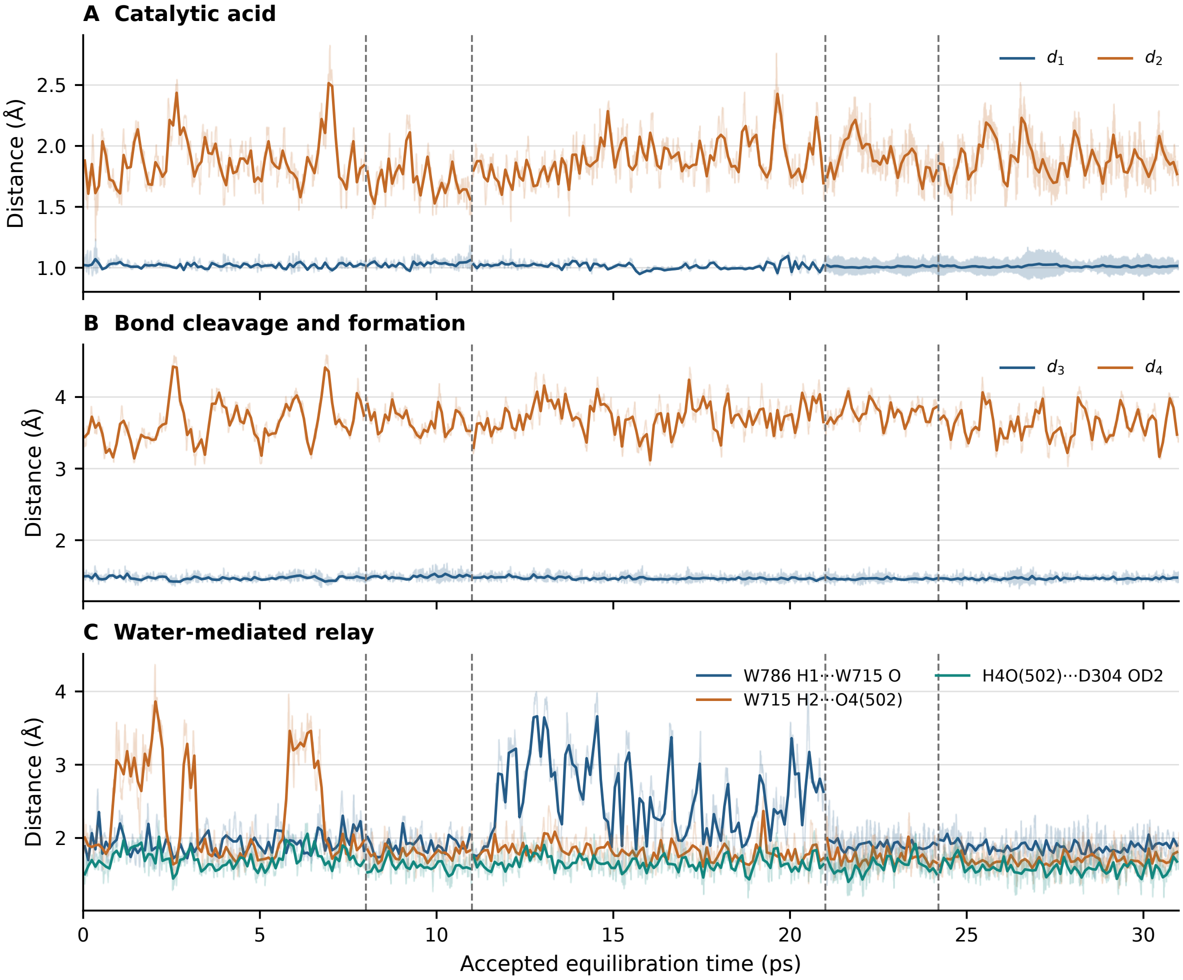


**Figure S8:** Catalytic distances throughout the 31-ps accepted RC trajectory. (A,B) Acid proton-transfer, cleavage and nucleophilic-approach coordinates; (C) three relay H$\cdots$A contacts. Definitions of $d_1$–$d_4$ are given in Table S12. The light traces contain unique accepted PLUMED samples at the native sampling interval, and darker lines show 0.1-ps means. Vertical dashed lines mark the accepted segment boundaries at 8, 11, 21 and 24.2 ps. The final two NVT stages use the modified upper-wall definitions in Table S14.

PLUMED angles (**Figure S9**); a conformational free-energy surface is treated separately in Section S6. The final NVT/02 restart, rather than a rejected NPT or NVT tail, is the exact starting structure for both steering protocols examined in Section S5.

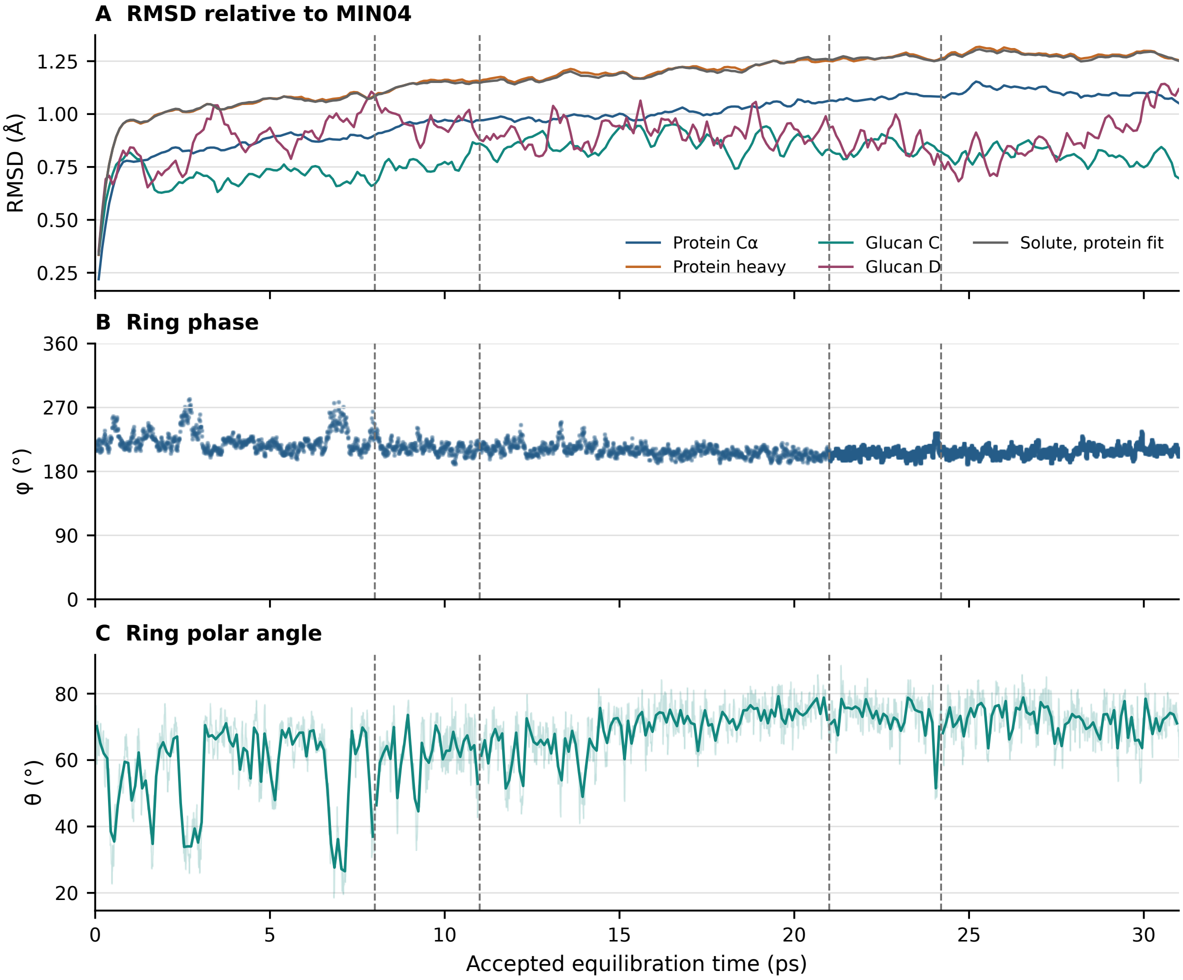


**Figure S9:** Structural evolution of the historical RC model. (A) Self-fitted RMSDs of the protein and individual glucans relative to the MIN04 reference, and total-solute heavy-atom RMSD after protein C$\alpha$ fitting. (B,C) PLUMED ring phase and polar angles for glucosyl residue 502. The phase is plotted modulo $360^\circ$ and the polar angle is converted from radians to degrees. Vertical dashed lines mark accepted segment boundaries. The results characterize the restrained preparation, not unbiased equilibrium convergence.

### S5 Development of the reaction pathway

#### S5.1 Exploratory steering with the Arg363-containing QM region

Two steered QM/MM trajectories were initiated from the same NVT/02 RC restart (Section S4); their starting restarts have identical SHA-256 digests. Both calculations used the 132-atom neutral QM region including Arg363. The velocities and simulation clock were continued at 300 K in NVT, with the 1-fs integration step, 10 Å QM/MM cutoff and electronic-structure settings described above. The earlier water-network upper walls were disabled. In the first trajectory (SMD), a harmonic moving restraint acted on the composite coordinate

$$r_{\mathrm{c}} = d_3 - d_4 - d_2. \tag{S1}$$

The restraint centre moved linearly from $-4.50$ to $+1.00$ Å over the requested 10 ps. Its spring coefficient was 75 kcal $mol^{-1}$ $Å^{-2}$ throughout, with $V = K(x - x_0)^2/2$. In the second trajectory (SMD2), acid proton transfer and the two bond distances were steered separately. The acid transfer coordinate was

$$\mathrm{CV1} = d_1 - d_2, \tag{S2}$$

with the sign convention that negative values describe a donor-bound proton. The restraint schedules of SMD2 are listed in Table S15; all three independent harmonic springs had the same coefficient of 75 kcal $mol^{-1}$ $Å^{-2}$.

The two protocols produced different sequences of bond rearrangements (**Figure S10**). SMD sampled product-like values of the cleavage and formation distances (last printed PLUMED values $d_3 = 3.19$ and $d_4 = 1.54$ Å, at 9.761 ps); SMD2 ended before its final bond-formation schedule (last PLUMED time 6.618 ps, $d_3 = 2.40$

**Table S15:** Scheduled restraint centres in the exploratory SMD2 calculation. The centres are linearly interpolated between successive steps. The requested schedule extends to 10 ps, but the archived trajectory stops before its final stage.

| Step | Time (ps) | CV1 (Å) | $d_3$ (Å) | $d_4$ (Å) |
|---:|---:|---:|---:|---:|
| 0 | 0 | −0.82 | 1.45 | 3.60 |
| 3333 | 3.333 | 0.60 | 1.75 | 3.10 |
| 6667 | 6.667 | 0.60 | 2.70 | 2.80 |
| 10000 | 10.000 | 0.60 | 3.50 | 1.45 |

and $d_4 = 2.69$ Å). The engine error logs explicitly report SCF convergence failures at steps 9762 and 6619, respectively. Their archived coordinate trajectories include 97 and 66 frames, rather than the 100 requested frames of each run. Both steered trajectories were therefore used as exploratory geometrical evidence rather than as independent equilibrium paths, and no reaction free-energy barrier was estimated from the accumulated steering work.

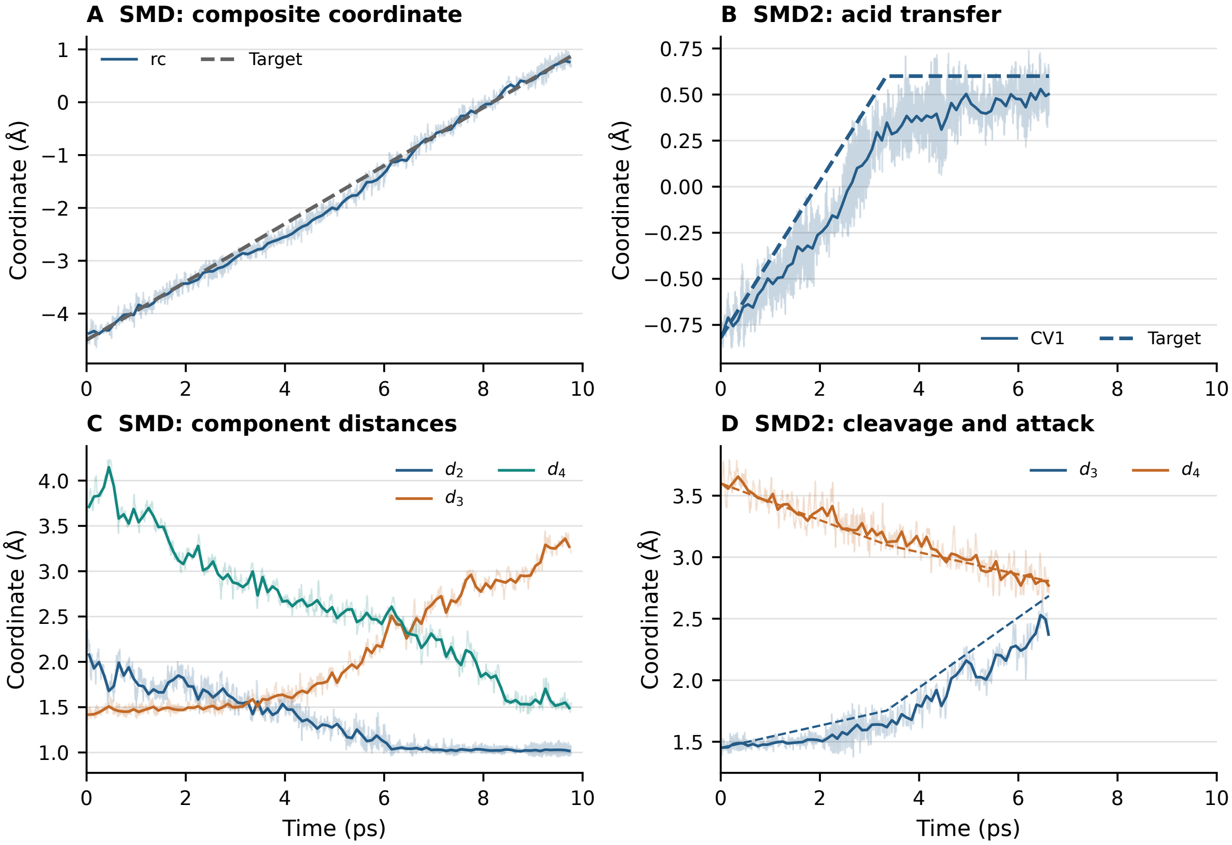



**Figure S10:** Exploratory steering with Arg363 in the QM region. (A,C) SMD composite coordinate and its component distances; (B,D) SMD2 acid-transfer coordinate and two glycosidic bond distances, steered independently. Dashed traces show the programmed restraint centres where applicable. Light traces are original 1-fs PLUMED samples and darker curves are 0.1-ps means. The time axes run to the requested 10 ps, but no data are extrapolated beyond the archived trajectories.

#### S5.2 Exploratory four-coordinate umbrella sampling

The steering results were used to generate starting geometries for an exploratory umbrella protocol [17] with the same Arg363-containing QM region. The four restrained coordinates were CV1, $d_3$, $d_4$ and a normalized relay coordinate. For the latter, each donor–acceptor proton transfer was described by the difference of the covalent donor–hydrogen and hydrogen–acceptor distances:

$$q_{522} = d_5 - d_6, \tag{S3}$$

$$q_{786}^{(i)} = d_{7i} - d_{8i}, \quad i = a, b, \tag{S4}$$

$$q_{715}^{(i)} = d_{9i} - d_{10i}, \quad i = a, b, \tag{S5}$$

$$q_{\mathrm{Asp}} = d_{11} - \mathrm{smin}(d_{12a}, d_{12b}). \tag{S6}$$

For W786, indices $a, b$ correspond to its H1 and H2 atoms (9324 and 9325); for W715, H1 and H2 (9111 and 9112). The donor oxygens are 9323 and 9110, respectively, and their successive acceptors are 9110 and 7998. For the terminal transfer $d_{12a}$ and $d_{12b}$ connect H4O(502) (7999) to D304 OD1 and OD2 (4103 and 4104), respectively. Thus the water hydrogens and terminal base-oxygen identity are not permanently fixed in the reaction coordinate. The exact smooth extrema implemented in PLUMED were

$$\mathrm{smax}(x, y) = \tfrac{1}{2} \left( x + y + \sqrt{(x - y)^2 + 10^{-4}\,\mathrm{\AA}^2} \right), \tag{S7}$$

$$\mathrm{smin}(x, y) = \tfrac{1}{2} \left( x + y - \sqrt{(x - y)^2 + 10^{-6}\,\mathrm{\AA}^2} \right), \tag{S8}$$

and the fourth coordinate was

$$\mathrm{CV3norm} = \tfrac{1}{4} \left[ q_{522} + \mathrm{smax}(q_{786}^{(a)}, q_{786}^{(b)}) + \mathrm{smax}(q_{715}^{(a)}, q_{715}^{(b)}) + q_{\mathrm{Asp}} \right]. \tag{S9}$$

In this historical notation CV3norm is a normalized four-transfer descriptor, not the later relay descriptor `cv3new` or the cluster-model ten-distance CV.

The seed-selection log describes 40 proposed centres and selects nearest SMD coordinate frames in the four-dimensional distance-difference space; it explicitly records repeated and non-monotonic frame choices. For W01–W30, initial centre definitions, their selected structures and the original window series are available. The archived W01 centre was $(-0.950, 1.423, 3.870, -0.650)$ Å in the ordered coordinates (CV1,$d_3$,$d_4$,CV3norm); W30 was $(0.6375, 2.950, 1.675, -0.125)$ Å. Each coordinate had an independent harmonic restraint of 75 $\mathrm{kcal\,mol^{-1}\,\AA^{-2}}$ (no additional walls in the initial PLUMED inputs). The nominal simulation length was 7.5 ps per window in NVT at 300 K; the repository contains further shortened/restarted inputs and secondary centre definitions. Revised centres, labeled `bis`, were used for W04–W21 and are archived independently of their original counterparts.

The archived sampling series are not all of equal duration (**Figure S11**). The 30 initial window files span 0.393–7.499 ps each and the 18 revised-centre files span 2.500–7.499 ps each, for sums of within-file time spans of 144.180 and 116.874 ps, respectively. These totals describe the exported data files rather than verified independent production time; original and revised centres must not be merged as identical umbrella potentials. Although centre definitions up to W40 exist, there are no corresponding exported W31–W40 series in the selected dataset. This pilot is distinct from the final reactive umbrella calculations described in Section S10; no PMF is inferred here from the uneven preliminary sampling.

#### S5.3 Revision of the QM region

The archived description of the reaction-path development records transient proton donation from Arg363 as the motivation for omitting this side chain from subsequent QM treatments. This concern is also supported by the endpoint electronic-structure input geometries. The topology mask and ordered AMBER QM coordinate listing identify Arg363 NH1 (5030), HH11 (5031) and Asp304 OD1 (4103) in the initial QM-region PDBs and the last archived `inpfile.xyz` for both steering calculations. In the common initial structure the distances NH1–HH11 and HH11$\cdots$OD1 are 1.029 and 1.739 Å, respectively. In the stored attempted electronic-structure geometries they are 1.201 and 1.276 Å (SMD), and 1.226 and 1.328 Å (SMD2). The elongation of the Arg N–H bond and shortening of the competing H$\cdots$O contact indicate a strongly rearranged, near-shared-proton geometry. These last inputs correspond to attempted QM evaluations near a failed SCF calculation and are not by themselves proof of a completed proton-transfer event or its equilibrium probability. The original COLVAR series do not monitor Arg363 N–H coordinates, so the complete transient transfer history cannot be reconstructed from them.

In the next stage Arg363 was retained in the MM region, while the eight additional glucan-520 atoms remained in the QM region. The resulting 113-atom electronic system (102 real atoms and 11 link hydrogens) has net QM charge $-1$ and singlet multiplicity. This methodological change prevents proton exchange with the classical Arg side chain, while retaining its MM electrostatic and steric interactions. It is a model choice focused on the proposed Asp304-mediated pathway; the absence of an Arg proton transfer in that model is not independent evidence that it is thermodynamically inaccessible in the enzyme.

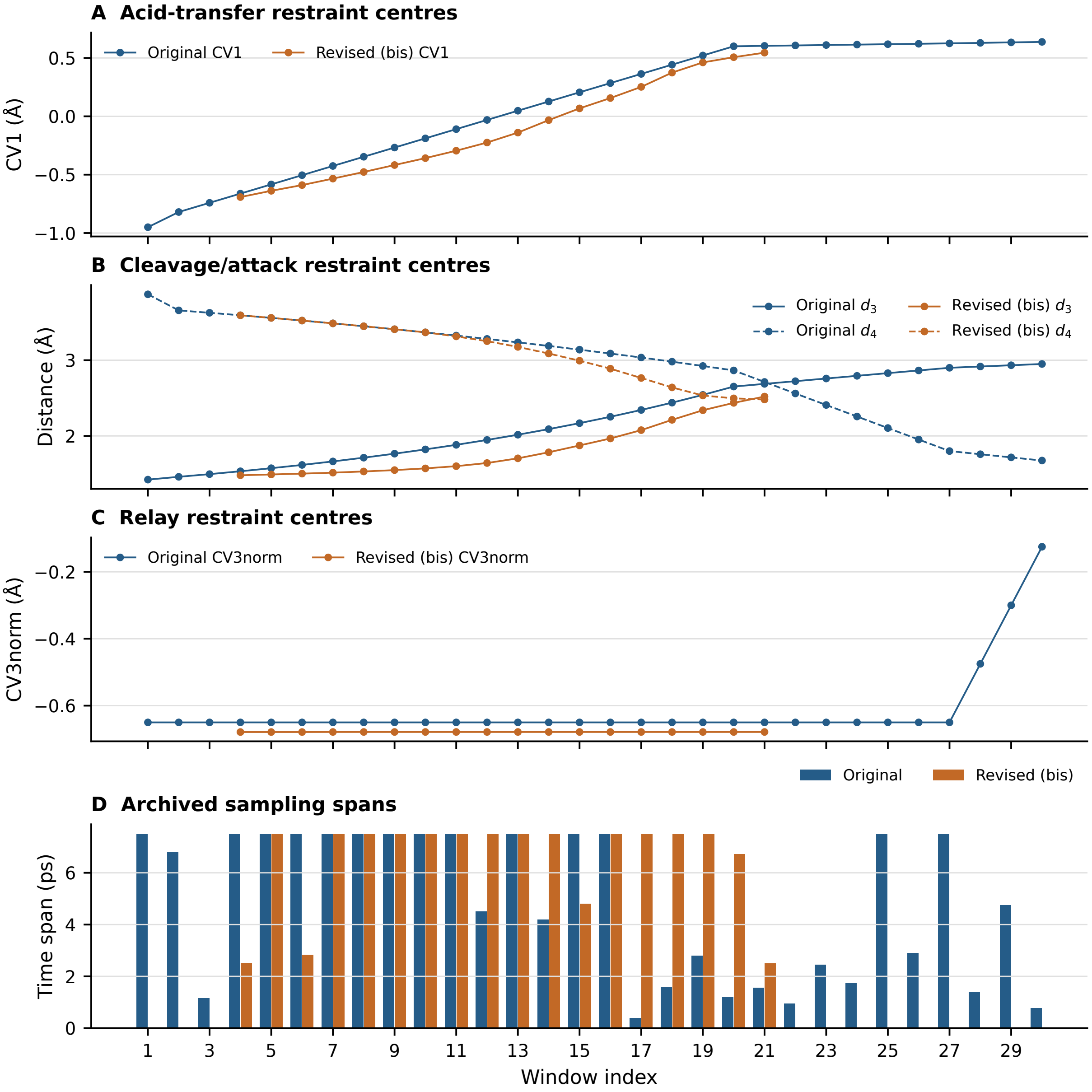


**Figure S11:** Exploratory umbrella sampling with the Arg363-containing QM region. (A) Proton-transfer restraint centres; (B) cleavage ($d_3$, continuous) and nucleophilic-approach ($d_4$, dashed) restraint centres; (C) normalized relay restraint centres; (D) within-file time spans of the archived original and revised (bis) window series. Revised-bias data are treated separately from the original windows. These are preparation and sampling diagnostics, not a free-energy surface or proof of overlap.

#### S5.4 Reference path and initial path-based metadynamics

A three-dimensional reference path was constructed in the space (CV1,$d_3$,$d_4$) from the steering-based geometries. The MTD_01 input contains the final 62-node table, `PATH_3CV_REFERENCE.dat`, and names window W02 as its initial structure. The starting restart matches the deposited W02 and W03 seed restarts (both originate from the same selected SMD frame); its initial PLUMED coordinates are consistent with the W02 seed-selection record. The exact interpolation script used to construct the 62 nodes was not recovered in this audit, but the numerical sequence of nodes is preserved. Its endpoints are $(-0.950, 1.423, 3.870)$ and $(0.700, 3.500, 1.430)$ Å, with consecutive Euclidean spacings of 0.0641–0.0665 Å and total length $L = 4.049188314$ Å. The path CV [18] was evaluated using PLUMED `FUNCPATHGENERAL`, with equal coefficients (1,1,1) and $\lambda = 521.962$ Å$^{-2}$. The normalized progress and arc-length-scaled coordinate were

$$s = (\text{path.s} - 1)/61, \qquad s_{\text{path}} = Ls. \tag{S10}$$

The transverse coordinate `path.z` was monitored as defined by PLUMED. **Figure S12** compares the sampled configurations to this reference. The use of a scaled progress coordinate permits a Gaussian width to be expressed in distance units; the position along the reference is still a smooth path coordinate rather than the Euclidean displacement of the full system.

The MTD_01 simulation used standard (*not* well-tempered) metadynamics [19] on $s_{\text{path}}$ alone, with Gaussian height 1.0 kcal mol$^{-1}$, width 0.15 Å and deposition every 150 steps (0.150 ps). Velocities were regenerated at 300 K in NVT. The restrained domain was predominantly the reactant-to-TS portion of the path, with the exact PLUMED walls summarized in Table S16. The relay coordinate and the ring puckering coordinates were diagnostics only, without direct metadynamics or harmonic restraints. For a lower wall the positive violation is $\max(0, (a - x)/\epsilon)$; for an upper wall it is $\max(0, (x - a)/\epsilon)$. All walls use exponent 2 and $\epsilon = 1$ in the units of the corresponding coordinate.

**Table S16:** Parameters of the initial R363-free path-based metadynamics (MTD_01). The units of the wall boundaries follow each collective variable; coefficients are PLUMED KAPPA values in kcal mol$^{-1}$ with the corresponding EPS=1. The bias acts on the arc-length-scaled progress; the longitudinal walls act on dimensionless $s$.

| Bias | Coordinate | Type | Boundary | KAPPA |
|---|---|---|---:|---:|
| Alternative acid oxygen | H5476$\cdots$O5474 (Å) | Lower wall | 1.35 | 300 |
| Acid domain | $d_1, d_2$ (Å) | Upper walls | 2.00 each | 75 each |
| Bond domain | $d_3, d_4$ (Å) | Upper walls | 3.70 each | 75 each |
| Path tube | `path.z` (Å$^2$) | Upper wall | 0.20 | 500 |
| Progress, lower | $s$ | Lower wall | 0.00 | 25000 |
| Progress, upper | $s$ | Upper wall | 0.70 | 25000 |

The requested 40-ps calculation has 159 saved coordinate frames, the last printed MD time 15.9 ps, and PLUMED data through 15.980 ps. The associated HILLS file contains 107 Gaussian depositions (including the deposit at zero time). The sampled normalized path progress reached 0.709, corresponding to $s_{\text{path}} = 2.869$ Å; excursions beyond the soft upper wall are possible. The maximum recorded transverse coordinate was 0.289 Å$^2$. The archived `fes.dat` is retained as a historical metadynamics output, but its generation command and convergence are not established by this audit. We therefore do not use its numerical barrier as a final free-energy estimate.

Finally, the geometrical distributions of the four relay transfers were monitored without directly biasing them (**Figure S13**). The coordinate CV3norm remained negative throughout the archived MTD_01 data (range $-1.04$ to $-0.023$ Å), although individual terms could fluctuate towards or across zero. These diagnostics highlight that the progress of the cleavage/attack coordinate and the rearrangement of the relay are not reduced to a single fixed transfer sequence by the three-dimensional reference. This exploratory calculation motivated further collective-variable development, including a reverse-path descriptor and the subsequent enhanced-sampling protocol described in Section S7; the precise definition of that later coordinate is given there from its own production PLUMED files.

#### S5.5 Archived evidence and reproducibility

The repository directory `05_Reaction_path_development` contains SMD, SMD2, US_R363 and MTD_01 controls, archived results, path nodes and provenance of the reduced trajectories. The historical umbrella sampling is retained for methodological transparency, separately from the final umbrella analysis. The trajectory reduction retains all saved coordinate frames for SMD, SMD2 and MTD_01 and the selected protein/glucan/relay-water atoms, with the original atom and frame maps retained. All figures of the high-frequency CVs use the archived original PLUMED series, not the sparse coordinate snapshots.

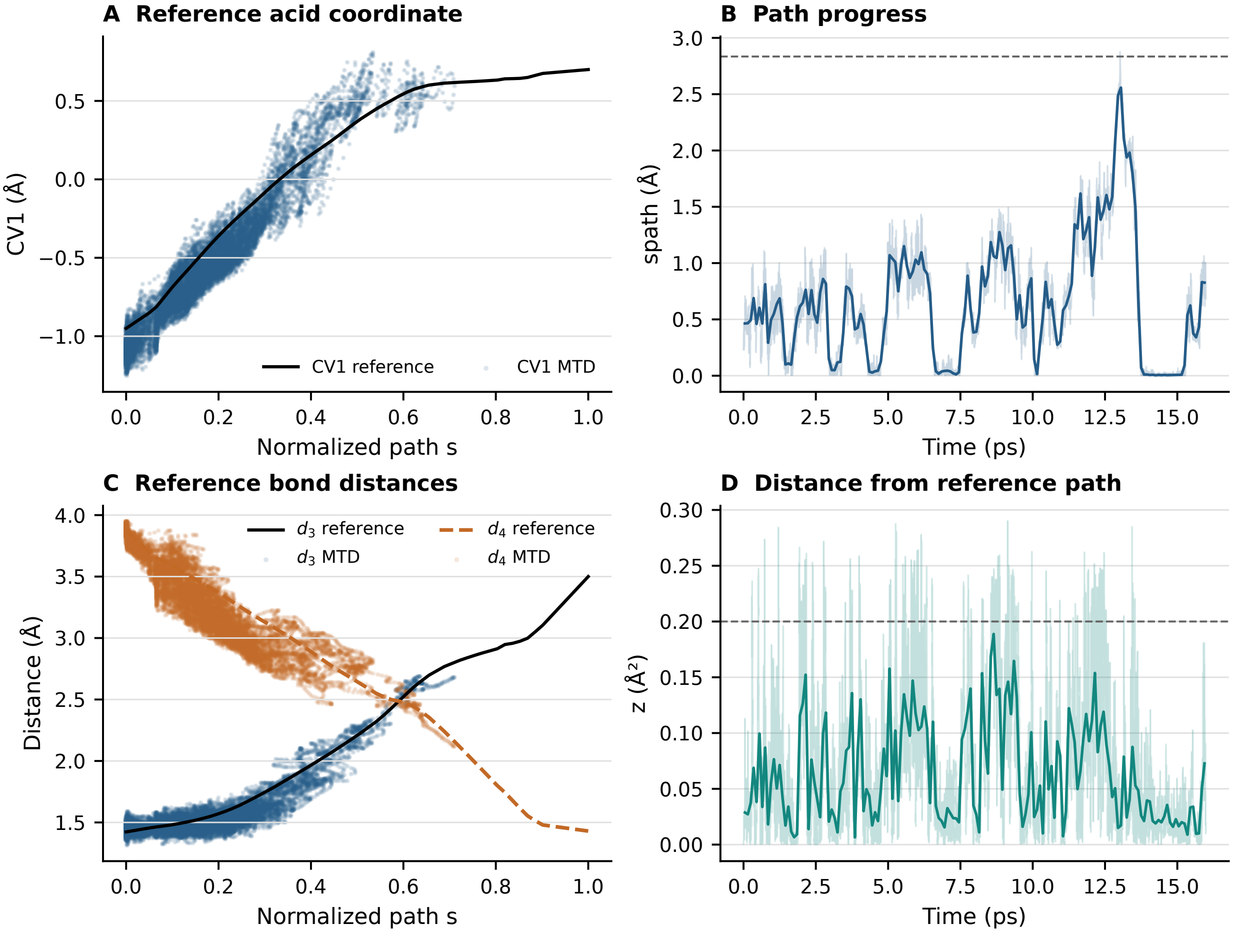


**Figure S12:** Construction and exploration of the reference path in MTD_01. (A,C) Reference nodes and PLUMED trajectory projected onto normalized progress and the original acid/bond coordinates. (B) Arc-length-scaled path progress; (D) transverse coordinate. Dashed horizontal lines show the upper-wall boundaries (the actual applied longitudinal wall is on $s$). Progress and displacement traces use 0.1-ps averages over the original high-frequency samples. This is path-development sampling, not a converged FES.

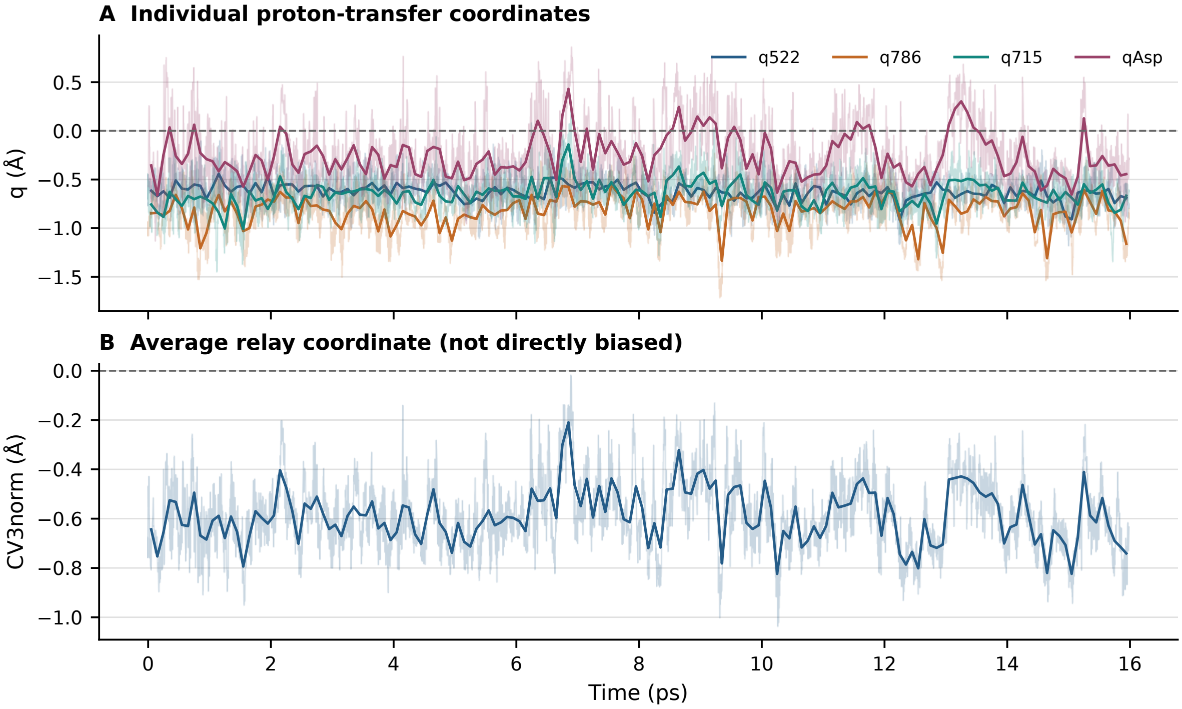


**Figure S13:** Proton-relay diagnostics during MTD_01. (A) Individual difference coordinates of the nucleophile, W786, W715 and terminal transfer to Asp304, with smooth alternatives for the waters and base oxygen. (B) Their normalized mean CV3norm. None of these coordinates is directly biased in this preliminary one-dimensional metadynamics. The pale traces are original 1-fs records and the darker traces are 0.1-ps means. The horizontal dashed lines identify zero of each donor–acceptor difference.

### S6 Conformational sampling of the reactive complex

#### S6.1 Computational details

The starting coordinates and velocities were taken from the final NVT/02 restart of Section S4, as verified by identical SHA-256 digests. The reduced QM region from Section S5 was retained throughout Sections S6–S8: 102 real QM atoms and 11 hydrogen link atoms, with net QM charge $-1$ and singlet multiplicity. Arg363 was treated at the MM level. The PBE/def2-SVP electronic structure, electronic embedding, 10 Å QM/MM and MM cutoffs and link-atom treatment were as described in Section S3. The interface records identify QM_eMMa v0.1.0, density fitting, grid level 2, the previous density matrix predictor, an SCF tolerance of $10^{-9}$ $E_{\mathrm{h}}$ and at most 200 SCF iterations for these calculations.

The QM/MM trajectory was propagated in NVT at 300 K for 15 ps using a 1-fs integration step, Langevin dynamics with collision frequency 1 $\mathrm{ps}^{-1}$ and no bond constraints. PLUMED 2.9.0 was specified in the job script. The Cremer–Pople coordinates [10] were calculated for the $-1$ glucosyl ring (AMBER residue 502), in the order O5–C1–C2–C3–C4–C5 (full-topology indices 7988, 7986, 8004, 8000, 7996 and 7989). The angular variables $\phi$ and $\theta$ were biased with two-dimensional well-tempered metadynamics [20], whereas the total puckering amplitude $Q$ was monitored but not biased.

The initial Gaussian height was 0.50 kcal $\mathrm{mol}^{-1}$, with angular widths of 0.10 rad in both coordinates, deposition every 100 MD steps (0.100 ps), bias factor $\gamma = 15$ and temperature 300 K. The bias was initialized without previous HILLS. No additional active distance walls were specified. Puckering variables and the metadynamics bias were printed every 10 steps (0.010 ps), the six main catalytic distances every step, and additional hydrogen-bond and relay distances every 10 steps. Coordinates were saved every 0.100 ps. The completed output spans 31.0–46.0 ps of the AMBER simulation clock, and the local COLVAR clock spans 0–14.99 ps. The deposited HILLS file contains 149 Gaussian depositions.

#### S6.2 Temporal evolution of the puckering collective variables

**Figure S14** shows the angular and amplitude fluctuations during the full biased trajectory. The polar angle spans approximately 0.5–88.7$^\circ$; the puckering amplitude varies between 0.439 and 0.779 Å. The near-pole phase becomes poorly defined as $\theta$ approaches zero, and changes of $\phi$ alone should therefore not be interpreted as discrete conformational transitions. The sampling supports the exploration of the chair and distorted-ring regions shown in the main text. The archived two-dimensional FES (`fes_puck_RC.dat`) is not duplicated here. This short time trace documents exploration, not an independent test of thermodynamic convergence.

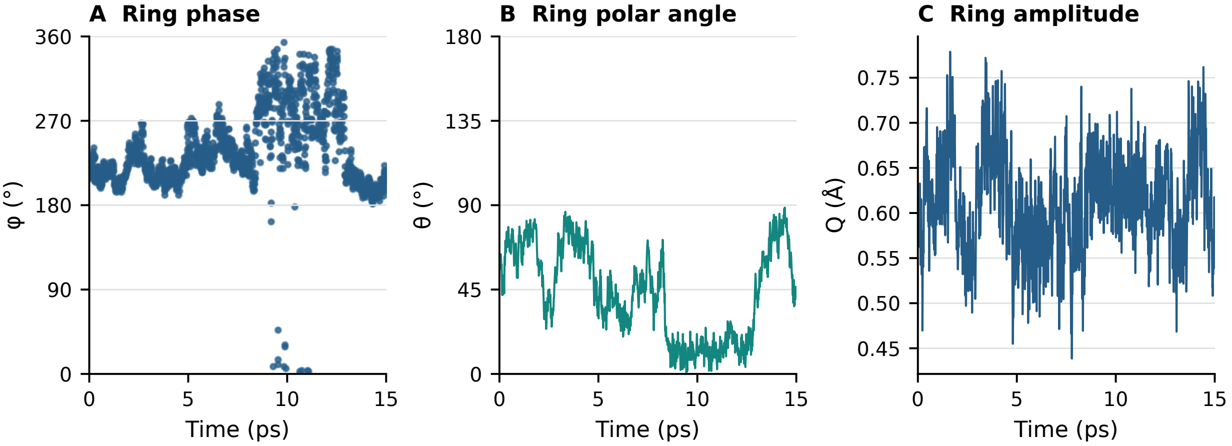


**Figure S14:** Time evolution of the Cremer–Pople coordinates of the $-1$ ring in the RC well-tempered metadynamics calculation. (A) Periodic phase $\phi$ (shown as points to avoid spurious lines across the periodic boundary); (B) polar angle $\theta$; (C) puckering amplitude $Q$. The data are the original 0.010-ps PLUMED records and time is measured from the beginning of this biased stage.

The repository directory `06_RC_conformational_sampling` preserves the original bias parameters, COLVAR and HILLS series, FES, electronic-structure controls and 150 reduced coordinate frames, with full-topology atom and frame mappings.

### S7 Reactive parallel-bias metadynamics

#### S7.1 Collective variables and computational details

Reactive sampling was initiated from the deposited endpoint restart of MTD_01 (Section S5); the match is byte-for-byte. The initial parallel-bias well-tempered metadynamics (PBMetaD) simulation [20, 21] was initialized with a fresh bias, rather than importing the preceding one-dimensional metadynamics HILLS. The same 113-atom electronic system and 300-K NVT QM/MM protocol described in Section S6 were used, with PLUMED 2.8.0 in the job scripts. The two biased variables were path progress and a separate proton-relay descriptor. In the archived PLUMED inputs their names are `spath` and `cv3new`, respectively; here we use $s_{\text{path}}$ (path coordinate) and CV4 (relay coordinate), avoiding ambiguity with historical names during path development.

The path coordinates were CV1= $d_1 - d_2$, $d_3$ and $d_4$ (distances defined in Section S5). The production reference path [18] extends the earlier reactant-side region to $(-1.066, 1.423, 3.870)$ Å and ends at $(0.700, 3.500, 1.430)$ Å. Its deposited table contains 81 nodes with arc length $L = 4.342697121$ Å and nominal consecutive spacing 0.054283714 Å. The PLUMED `FUNCPATHGENERAL` action used equal weights and $\lambda = 781.405711$ Å$^{-2}$. The normalized progress and distance-scaled progress were

$$s = (\text{path.s} - 1)/80, \qquad s_{\text{path}} = Ls. \tag{S11}$$

The transverse distance diagnostic `path.z` was monitored and restrained using an upper wall. The independently biased relay coordinate was

$$\text{CV4} = (d_5 - d_6) + (d_{11} - d_{12}), \tag{S12}$$

where the first difference describes the transfer from the nucleophilic O6 to W786 and the second the transfer from O4 of glucan 502 to the OD2 oxygen of Asp304. CV4 does not enter the path reference or its transverse coordinate. Table S17 specifies the full-topology atom pairs. Positive difference values indicate a shorter hydrogen–acceptor distance relative to the original donor–hydrogen distance; the sum is not a unique identifier of the intervening proton locations.

**Table S17:** Distance definitions for the production PBMetaD coordinates. Protein residues are identified using native residue numbers; the numerical glucan/water labels and atom indices are those in the full AMBER topology.

| Distance | Atom pair | Atom 1 | Atom 2 |
|:---:|:---|---:|---:|
| $d_1$ | Asp392 OD2–HD2 | 5475 | 5476 |
| $d_2$ | Asp392 HD2···O2(501) | 5476 | 7985 |
| $d_3$ | O2(501)–C1(502) | 7985 | 7986 |
| $d_4$ | C1(502)···O6(522) | 7986 | 8414 |
| $d_5$ | O6(522)–H6O(522) | 8414 | 8415 |
| $d_6$ | H6O(522)···W786 O | 8415 | 9323 |
| $d_{11}$ | O4(502)–H4O(502) | 7998 | 7999 |
| $d_{12}$ | H4O(502)···Asp304 OD2 | 7999 | 4104 |

The two PBMetaD Gaussian widths were 0.15 and 0.10 Å for $s_{\text{path}}$ and CV4, respectively. Separate one-dimensional HILLS files were written for their component biases. The actual input actions (rather than the inherited commented descriptions) specify the initial Gaussian height, stride and bias factor listed in Table S18. All blocks used 300 K. The reference and QM mask were constant. The lower progress wall, transverse wall and chemical-domain walls are summarized in Table S19. Starting with block 06, the upper progress wall was disabled and a wall was introduced to retain the O4–H4O bond of glucan 522, which is not the O4–H4O pair involved in CV4.

#### S7.2 Sampling history and free-energy profiles

The original 1-fs path, relay and puckering output series were preserved for all ten blocks. Each local PLUMED time starts at zero; these are successive biased simulations, not independent walkers. The archived HILLS files retain the component bias history, with deposition-clock resets at block boundaries. Exact row comparison shows that block 04 retains only the first 361 of the 364 rows in block 03 (the latter block's final three depositions were removed). This agrees with the AMBER clock rollback of 0.5 ps at the start of block 04. Similarly, block 10 retains 1571 of the 1650 rows from block 09 (the retained block-09 component ends at local time 31.95 ps). Block 09 was interrupted, with the last printed AMBER step at 43.8 ps. The block-10 start file does not hash-match the block-09 endpoint; the AMBER controls regenerate velocities at 300 K and reset the clock, while PLUMED restarts from the retained component bias history. The exact coordinate frame used for the

**Table S18:** PBMetaD block protocol from the active PLUMED and AMBER inputs. Recorded duration is the duration represented by distinct 1-fs path COLVAR samples (not an independent accepted-trajectory length). The last block used regenerated velocities; blocks 02–10 restarted the PBMetaD bias.

| Block | Requested (ps) | Recorded (ps) | Height (kcal/mol) | Pace (steps) | $\gamma$ | HILLS rows[a] |
|:---:|---:|---:|---:|---:|---:|---:|
| 01 | 15 | 15 | 1.0 | 150 | 23 | 99 |
| 02 | 15 | 15 | 1.0 | 150 | 23 | 198 |
| 03 | 25 | 25 | 1.0 | 150 | 23 | 364 |
| 04 | 25 | 25 | 1.0 | 150 | 23 | 527 |
| 05 | 25 | 25 | 1.0 | 150 | 23 | 693 |
| 06 | 25 | 25 | 1.0 | 150 | 23 | 859 |
| 07 | 25 | 25 | 1.0 | 150 | 35 | 1025 |
| 08 | 50 | 50 | 1.0 | 150 | 35 | 1358 |
| 09 | 50 | 43.861 | 1.0 | 150 | 45 | 1650 |
| 10 | 50 | 50 | 0.2 | 300 | 38 | 1738 |

[a] Cumulative numerical rows in each component HILLS file.

**Table S19:** Additional PBMetaD potentials. All walls use exponent 2 and EPS=1 in units of the corresponding coordinate. The coefficient KAPPA is expressed in kcal $mol^{-1}$ with that EPS convention.

| Coordinate | Wall | Boundary | KAPPA | Blocks |
|:---|:---|---:|---:|:---|
| $s$ | Lower | 0.00 | 25000 | 01–10 |
| $s$ | Upper | 1.00 | 25000 | 01–05 |
| `path.z` ($Å^2$) | Upper | 0.20 | 500 | 01–10 |
| H5476$\cdots$O5474 (Å) | Lower | 1.35 | 300 | 01–10 |
| $d_1, d_2$ (Å) | Upper | 2.00 each | 75 each | 01–10 |
| $d_3, d_4$ (Å) | Upper | 3.70 each | 75 each | 01–10 |
| $d_5, d_6$ (Å) | Upper | 2.00 each | 75 each | 01–10 |
| $d_{11}, d_{12}$ (Å) | Upper | 1.85 each | 75 each | 01–10 |
| O4–H4O(522), 8418–8419 (Å) | Upper | 1.30 | 200 | 06–10 |

block-10 restart cannot be established from the present audit alone. Consequently we do not sum these files as uninterrupted, non-overlapping physical sampling time.

**Figure S15** displays all recorded blocks, including the archived tails not carried forward in the HILLS history. The first five blocks sample the reactant-side region of the path; block 06 accesses the product-side endpoint after the upper progress wall is removed. Blocks 07 and 08 sample mainly the product-side configurations, and the later blocks extend the sampling towards the reactant region again. The total recorded path-series length is 298.861 ps (298861 distinct local-time path records; a repeated zero-time record in block 10 was excluded). This is a concatenated visualization of the archive, not a reconstruction of physically continuous elapsed time. The 2988 stored coordinate frames provide geometrical snapshots every 0.1 ps.

The two historical one-dimensional free-energy profiles were generated independently from the corresponding HILLS files using PLUMED `sum_hills`, with `--mintozero` (the original shell scripts are available for blocks 04–10). For blocks 06–10, the path grid uses 300 intervals spanning approximately $-0.530$ to 4.873 Å, and the relay grid uses 450 intervals from $-2.25$ to 2.25 Å. Earlier block profiles were calculated on shorter, reactant-side grids. **Figure S16** compares the original estimates without interpolating or extending their domains. The independent minimum-zero convention applies to each curve; these profiles are not a two-dimensional jointly reweighted surface. The evolving bias factors, modified walls, interrupted/restarted histories and incomplete sampling in some blocks must be considered when interpreting the apparent barriers. In particular, the profiles are presented as archived PBMetaD estimates and sampling diagnostics, not the final converged reaction free-energy barrier; subsequent umbrella and statistical analyses are described in Sections S10 and S12.

The repository directory `07_Reaction_PBMETAD` contains the full path table, PLUMED inputs and bias histories for each block, raw COLVAR series, saved component profiles, MD/electronic-structure inputs and reduced coordinates with corresponding atom and frame maps.

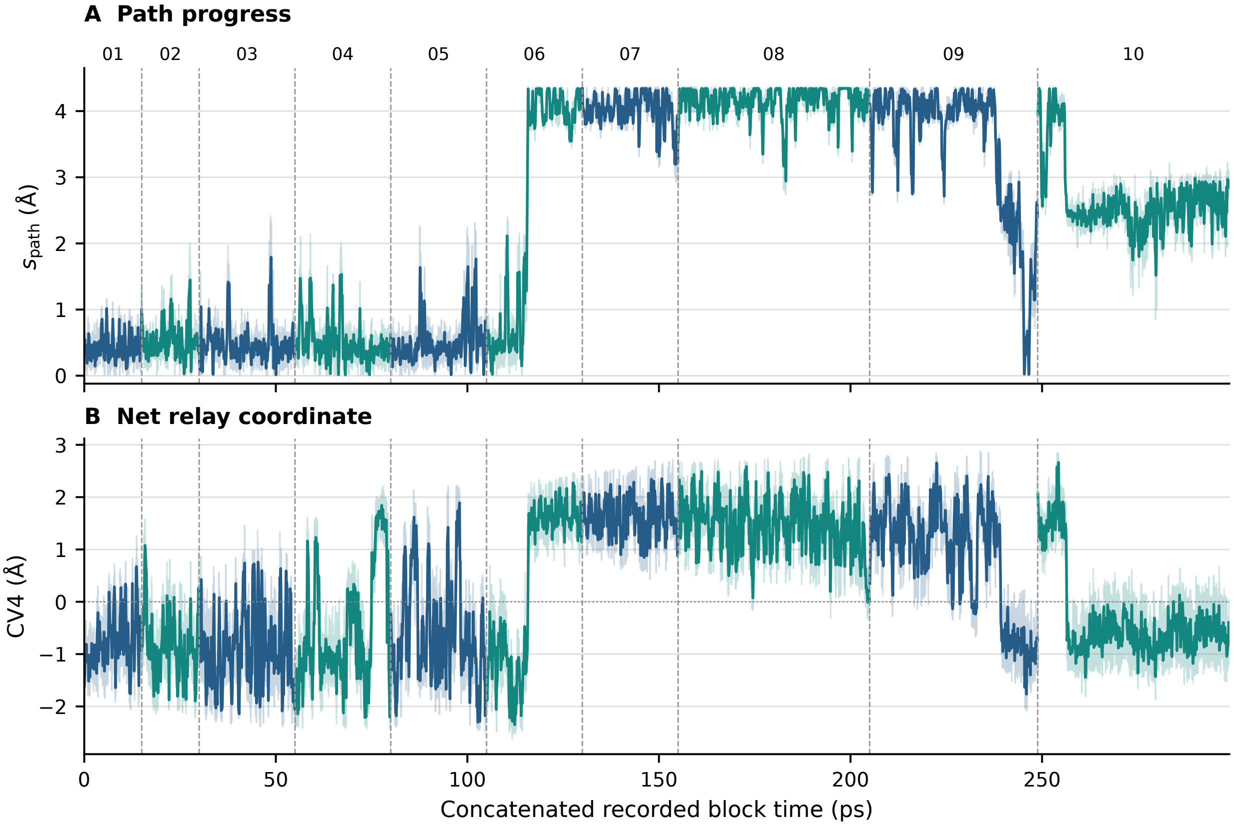


**Figure S15:** Evolution of (A) scaled path progress and (B) CV4 (PLUMED `cv3new`) over the ten archived PBMetaD blocks. Numbers above the upper panel identify blocks and dashed vertical lines delimit their local-time series. Pale traces show the original 1-fs data and darker curves the 0.1-ps means; no line joins distinct blocks. The horizontal axis concatenates recorded durations and does not resolve restart rollbacks.

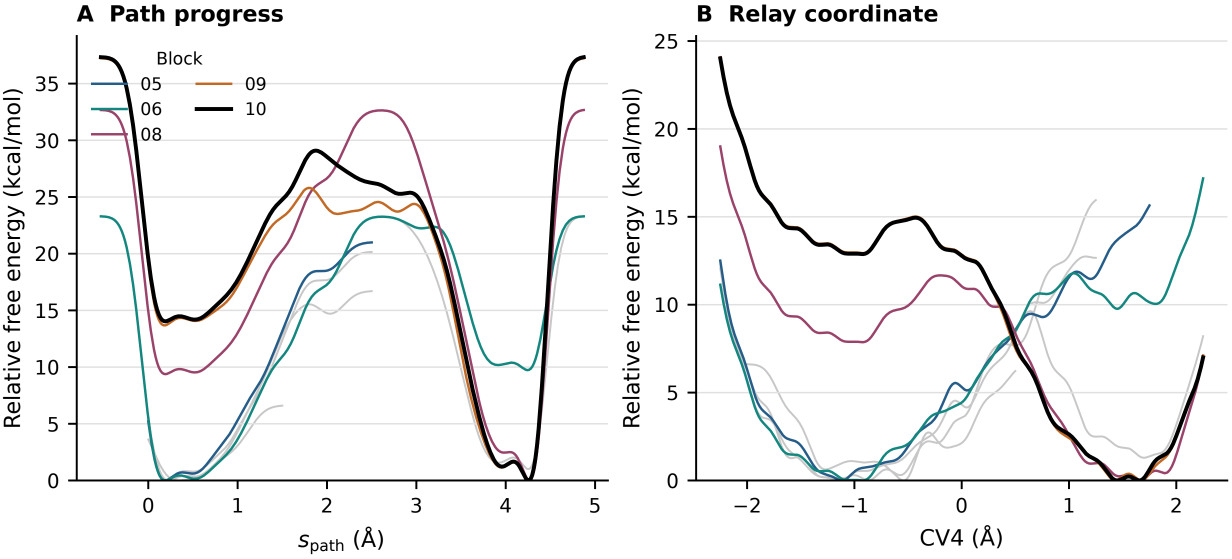


**Figure S16:** Archived PBMetaD component free-energy profiles along (A) $s_{\text{path}}$ and (B) CV4. The curves show grids saved after blocks 05, 06, 08, 09 and 10 (labelled), with earlier/intermediate profiles 01, 03, 04 and 07 in grey. Each curve is referenced to its own grid minimum. Different bounds reflect the original `sum_hills` grids rather than an extrapolation of missing data. The black curve is the last archived estimate.

### S8 QM/MM dynamics of the product complex

#### S8.1 Computational details

To explore product-complex (PC) conformations without metadynamics, a 20-ps NVT QM/MM simulation was carried out at 300 K. The source PLUMED input identifies product-side PBMetaD block 06 as the preceding calculation; the starting AMBER time is 133.5 ps (within that block). The exact source coordinate frame is not identified by a matching endpoint restart in the audit. The QM region, PBE/def2-SVP treatment, charge, multiplicity, integration step and thermostat settings were the same as in Sections S6 and S7. The simulation continued using the stored velocities (`irest=1, ntx=5`). PLUMED 2.8.0 monitored the six main distances, CV1, CV4 and its component terms, and the Cremer–Pople angles using the same ordered atoms as in Section S6; no active metadynamics, restraints or walls were applied. All CVs were recorded every 1 fs, and full coordinate snapshots every 0.1 ps. The final printed AMBER time was 153.5 ps and the archive contains 200 coordinate frames and 20000 matched high-frequency records with local times 0–19.999 ps.

#### S8.2 Population-derived conformational free-energy surface

To isolate PC from the records labelled PCprime in the archived analysis, the original representative-structure selection rule (Section S13) was applied to the synchronized path-distance and puckering series: $d_1 < 2.30132757$ Å for PC, with values at or above the midpoint assigned to PCprime (the analysis label). This distance midpoint is an operational classification, not a separate thermodynamic definition. The 15231 records satisfying the PC criterion (76.16% of the total) comprise 13058 records with $\theta \leq 50^\circ$ and 2173 with $\theta > 50^\circ$. We use these angular regions to describe the chair and distorted PC families. No initial segment was discarded in this descriptive analysis; the full archived 20-ps record was used.

The angular density was determined from the relative populations in uniform $2^\circ \times 2^\circ$ bins, using $\phi \in [0, 360^\circ)$ and $\theta \in [0, 180^\circ]$. To visualize the modestly sampled distorted basin, the bin counts were smoothed with a Gaussian of standard deviation $2.4^\circ$ in each angular direction (1.2 bins; periodic in $\phi$, reflected at the $\theta$ boundaries). The normalized binned density $p_{ij}$ then gives

$$F_{ij} = -k_{\mathrm{B}} T \ln(p_{ij}/p_{\mathrm{max}}). \tag{S13}$$

This is an angular free energy with respect to the sampled $\mathrm{d}\phi\,\mathrm{d}\theta$ measure; no spherical Jacobian correction or additional reweighting is applied. Zero-density cells are undefined rather than assigned a finite free energy. **Figure S17** shows the resulting descriptive population-derived surface. The mode near $(153^\circ, 23^\circ)$ belongs to the chair ( ${}^4C_1$ ) region, and a second mode near $(153^\circ, 77^\circ)$ belongs to the distorted ( ${}^2S_O/{}^2H_3$ ) region, in agreement with the angular targets preserved in the representative-structure selection record. The relative local mode height in this particular smoothed map is 0.53 kcal $\mathrm{mol}^{-1}$.

The integrated populations within the selected PC are 85.73% chair and 14.27% distorted, corresponding to the descriptive basin population difference

$$\Delta F_{\mathrm{dist-chair}} = -k_{\mathrm{B}} T \ln(2173/13058) = 1.07 \text{ kcal mol}^{-1}. \tag{S14}$$

The basin population difference is distinct from the difference between the two map minima because it integrates the counts over each basin. The 1-fs samples are temporally correlated, and a single 20-ps trajectory cannot establish a precise equilibrium population or uncertainty on this value. Representative structures are shown in Section S13, not repeated here. The archived selection log reproduces these counts, noting that an earlier analysis reported 13029 chair records rather than 13058; its precise selection difference is not established.

The repository directory `08_PC_QMMM_MD` preserves the unbiased QM/MM input, raw time series, output and 200 reduced coordinate frames. The assignment criterion and the original angular reference statistics are preserved in `13_Representative_structures`. The accompanying plotting script reproduces the binned surface and its numerical population summary.

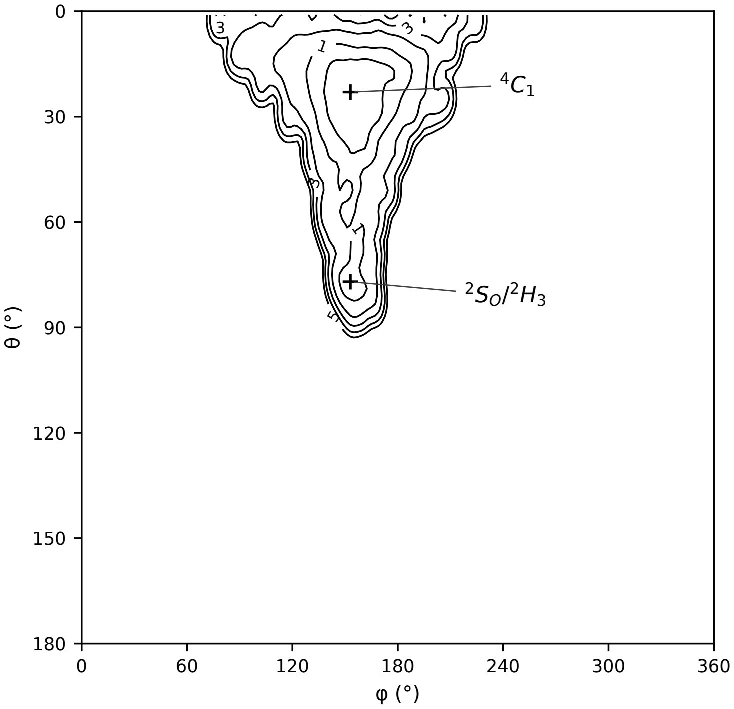



**Figure S17:** Population-derived conformational free-energy map for the $-1$ ring in PC, excluding records classified as PCprime using the archived $d_1$ criterion. Contours are shown at 0.5, 1, 2, 3, 4 and 5 kcal $mol^{-1}$ relative to the maximum smoothed bin density. Crosses identify the two angular modes. The surface describes the finite sampled population, not a separately converged enhanced-sampling free-energy calculation.

### S9 NRC–RC preorganization

#### S9.1 Computational details

The conformational cost of assembling the reactive complex (RC) from the non-reactive complex (NRC) was investigated with two-walker on-the-fly probability enhanced sampling (OPES) [22, 23] in PLUMED. The QM/MM Hamiltonian and integration scheme were those described in Section S3. The two starting configurations were prepared separately; walker 1 used the RC reference derived from umbrella window 04 (original PBMetaD block 02, frame 56). The reference PDB and the production inputs are retained with the archived simulations.

Two CVs describe the geometry of the reactive site. The first is the RMSD to the RC reference after optimal alignment on 36 backbone atoms (N, C$\alpha$, C) of AMBER residues 151–154, 236–238, 312, 343–345 and 347. The displacement is evaluated over 52 QM-region heavy atoms excluding the water molecules. The second CV, the cumulative reactive contact deficit (CRCD), measures departures from the contact network of the RC. The attack geometry score is

$$q_{\text{att}} = \frac{\exp[-\frac{1}{2}((d_4 - 3.483227)/0.55)^2]}{1 + \exp[(135^\circ - \alpha)/10^\circ]}, \tag{S15}$$

where $d_4$ is in Å and $\alpha$ is the $O_{\text{nuc}}$–C1–$O_{\text{leave}}$ angle. Hydrogen-bond scores use smooth distance and angle switches (midpoints 3.3 Å and $135^\circ$, widths 0.15 Å and $10^\circ$), with proton-ownership distance midpoint 1.25 Å and width 0.08 Å. Alternative contacts are combined as $1 - (1 - q_1)(1 - q_2)$. The two water assignments are evaluated independently.

For each assignment $j$, the deficit is the sum of 41 contact losses: one attack term, one acid term, four relay terms and 35 auxiliary contacts. For a contact score $q_i$ and its reference value $q_i^*$, define $h(x) = |x| + x$ and

$$D_j = \sum_i \frac{h(q_i^* - q_i + 0.005)^2 - h(q_i^* - q_i - 0.005)^2}{0.08}. \tag{S16}$$

The biased CV is the smooth combination

$$\text{CRCD} = \frac{1}{2}\left[D_a + D_b - \frac{(D_a - D_b)^2}{\sqrt{(D_a - D_b)^2 + 10^{-4}}}\right]. \tag{S17}$$

Thus a small CRCD describes a preserved RC contact network. Exact atom indices, individual contact scores, reference values and the original diagnostic contact scores are specified in the production `plumed.dat`.

Both walkers shared the OPES bias through MPI. The deposition stride was 200 integration steps, with initial kernel widths 0.10 Å (RMSD) and 0.75 (CRCD), bias factor 10 and temperature 300 K. Quadratic upper walls were applied at RMSD = 2.0 Å and CRCD = 24 with PLUMED KAPPA values 10 and 0.5, respectively, in the chosen kcal/mol and Å units. Both wall biases were supplied through `EXTRA_BIAS`. The first stage used `BARRIER=10` kcal $mol^{-1}$ and lasted 10.5 ps; a subsequent 20-ps stage restarted the dynamics and shared OPES state with `BARRIER=20` kcal $mol^{-1}$ and otherwise identical settings. The 1-fs integration step, 10-fs CV stride and 50-fs coordinate stride give 30.5 ps per walker (61 ps aggregate).

#### S9.2 Evolution of the collective variables and free-energy difference

**Figure S18** shows the continuous time series of both CVs and the cumulative free-energy difference. For this supplementary analysis the two basin populations were calculated using the archived instantaneous bias terms and the operational division $\mathrm{CRCD} < 13$ for RC and $\mathrm{CRCD} \geq 13$ for NRC. Duplicate timestamps at initialization or the restart boundary were counted once. The sample weight is

$$w_i = \exp\{[V_{\mathrm{OPES}}(i) + V_{\mathrm{walls}}(i)]/(k_{\mathrm{B}}T)\}. \tag{S18}$$

At each elapsed time $t$ the weighted basin difference over both walkers is

$$\Delta G_{\mathrm{RC-NRC}}(t) = -k_{\mathrm{B}}T \ln \frac{\sum_{i \in \mathrm{RC},\, t_i \leq t} w_i}{\sum_{i \in \mathrm{NRC},\, t_i \leq t} w_i}. \tag{S19}$$

The resulting cumulative difference at the end of the record is +5.73 kcal $mol^{-1}$; moving the cutoff to 12 or 14 gives +5.73 or +5.63 kcal $mol^{-1}$, respectively. The cutoff sensitivity represents the effect of this operational basin definition, not a statistical confidence interval. This integrated population difference is distinct from a difference between the minima of a two-dimensional free-energy map.

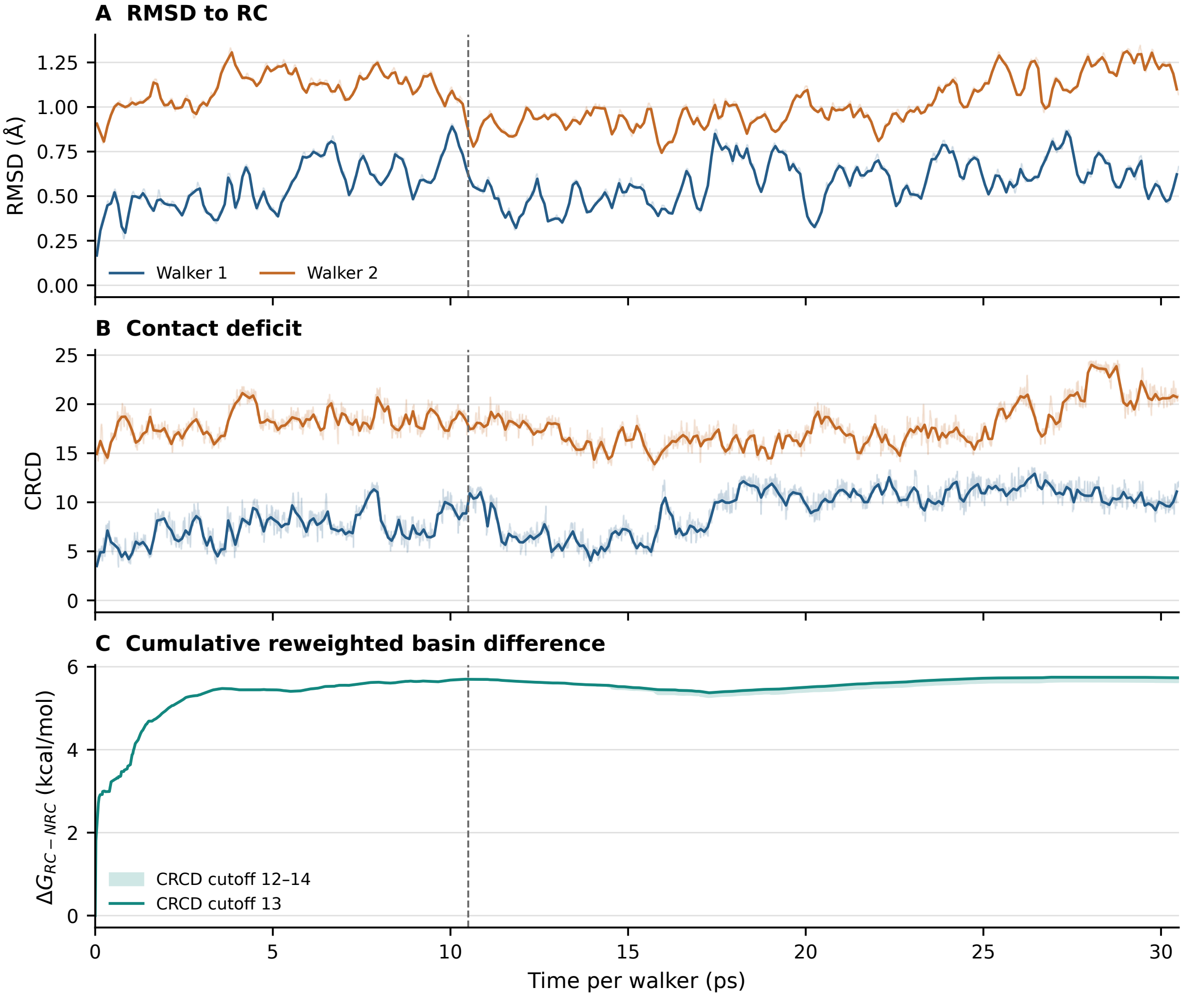


**Figure S18:** NRC–RC preorganization. (A) RMSD relative to the RC reference and (B) CRCD, for both walkers; faint curves are the recorded data and solid curves are 0.1-ps averages. (C) Cumulative bias-reweighted basin free-energy difference; the shaded region gives the sensitivity to CRCD divisions of 12–14. The vertical dashed line marks the continuation from the 10 to the 20 kcal $mol^{-1}$ OPES barrier setting. Time is elapsed time per walker.

### S10 Reactive umbrella sampling

#### S10.1 Computational details

The reactive free-energy profile was independently evaluated by umbrella sampling [17] using the path developed in Section S5 and PBMetaD geometries from Section S7. Twenty starting configurations were selected from the archived PBMetaD trajectory frames to span nominal path targets between 0.10 and 3.20 Å. The corresponding window centers were defined in the three-dimensional space $\mathbf{q} = (d_1 - d_2, d_3, d_4)$ rather than by a direct restraint on $s_{\mathrm{path}}$. The exact starting-frame identities and restraint centers are available in `US_plan/windows.csv` and each window's `plumed.dat`. The harmonic potential in window $k$ was

$$U_k(\mathbf{q}) = \tfrac{1}{2} \sum_{j=1}^{3} K_j (q_j - q_{kj}^{*})^2, \qquad K_j = 75 \ \mathrm{kcal\,mol^{-1}\,Å^{-2}}. \tag{S20}$$

The recorded umbrella energies agree with this equation to within $3 \times 10^{-5}$ kcal $mol^{-1}$ using the rounded CV output. CV4 was monitored but not independently restrained. The common chemical and transverse path walls of Section S7 were retained; the upper path wall had its force constant set to zero. The same PBE/def2-SVP QM/MM Hamiltonian was used. The production files specify 7500 steps at 1 fs per window (7.5 ps; the planning file had proposed 10 ps), with Langevin dynamics at 300 K ($\gamma = 1$ $ps^{-1}$). The CV stride was 10 fs and coordinate stride 50 fs. All 20 windows contain 750 unique CV records, amounting to 15000 records and 150 ps of aggregate sampling.

The full profile was reconstructed using the multistate Bennett acceptance ratio (MBAR) equations [24], treating the chemical walls as a common part of the underlying Hamiltonian. For $N_k$ records in state $k$, the dimensionless window offsets $f_k$ satisfy

$$e^{-f_k} = \sum_n \frac{e^{-\beta U_k(\mathbf{q}_n)}}{\sum_l N_l e^{f_l - \beta U_l(\mathbf{q}_n)}}. \tag{S21}$$

The unrestrained-with-respect-to-umbrella weights are proportional to the inverse denominator of this expression, with $\beta = 1/(k_{\mathrm{B}}T)$. All archived samples were used after deduplicating the initial timestamps; no additional equilibration cutoff was imposed in this supplementary reconstruction. Weighted histograms of $s_{\mathrm{path}}$ were calculated in 0.05-Å bins and transformed to free energies $F_i = -k_{\mathrm{B}}T \ln p_i + C$, with $C$ chosen so that the minimum between $s_{\mathrm{path}} = 0$ and 0.7 Å is zero. Empty bins remain undefined. A 32-replicate block bootstrap resampled 0.5-ps contiguous blocks within each window, refitted the offsets, and referenced each profile to the same bin. The 2.5th and 97.5th percentiles are shown for bins with at least 24 finite bootstrap estimates. These intervals describe sensitivity to the resampled records and do not account for unsampled configurations.

#### S10.2 Full sampled free-energy profile

The reconstructed profile spans the actual sampled interval 0.002–3.859 Å (**Figure S19**), including the decline toward the product region. The maximum of the binned estimate is 12.77 kcal $mol^{-1}$ at $s_{\mathrm{path}} = 2.225$ Å, relative to the reactant-side minimum at 0.575 Å. A marked decrease is observed toward the largest path distances. To place the numerical profile in context, the projected window distributions and MBAR overlap matrix are shown independently in **Figure S20**. The standard MBAR overlap is $O_{ij} = N_j \sum_n W_{ni} W_{nj}$, where $W_{ni} = \exp[f_i - \beta U_i(\mathbf{q}_n)] / \sum_l N_l \exp[f_l - \beta U_l(\mathbf{q}_n)]$. Windows 1–19 show neighboring overlap values of approximately 0.081–0.299, whereas the overlap between windows 19 and 20 is only 0.0105. Thus the product-side offset in the full reconstruction should not be interpreted as a quantitatively established reaction free energy. The displayed profile deliberately retains all occupied bins, including the poorly connected product-side interval; the main text uses the more restricted interval. The CSV files supplied with the plotting script give the complete bin populations, numerical profile, bootstrap intervals and overlap matrix.

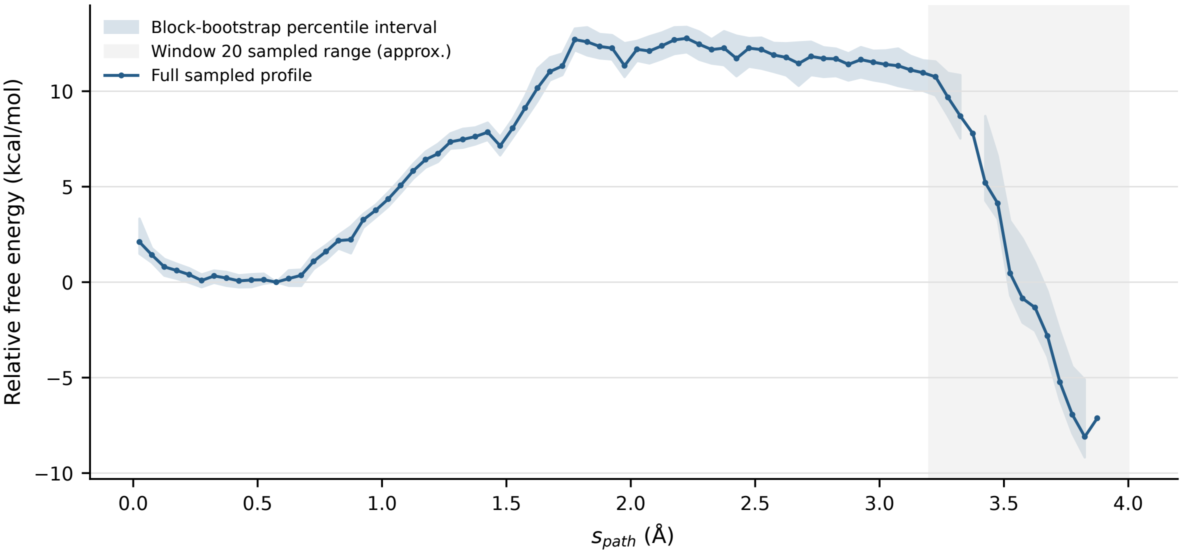


**Figure S19:** Umbrella-sampling free-energy profile including all sampled path distances. Blue shading shows the block-bootstrap percentile interval where available. Gray shading indicates the approximate path range sampled by the final window, for which the relative offset is weakly determined. No extrapolation across empty bins is performed.

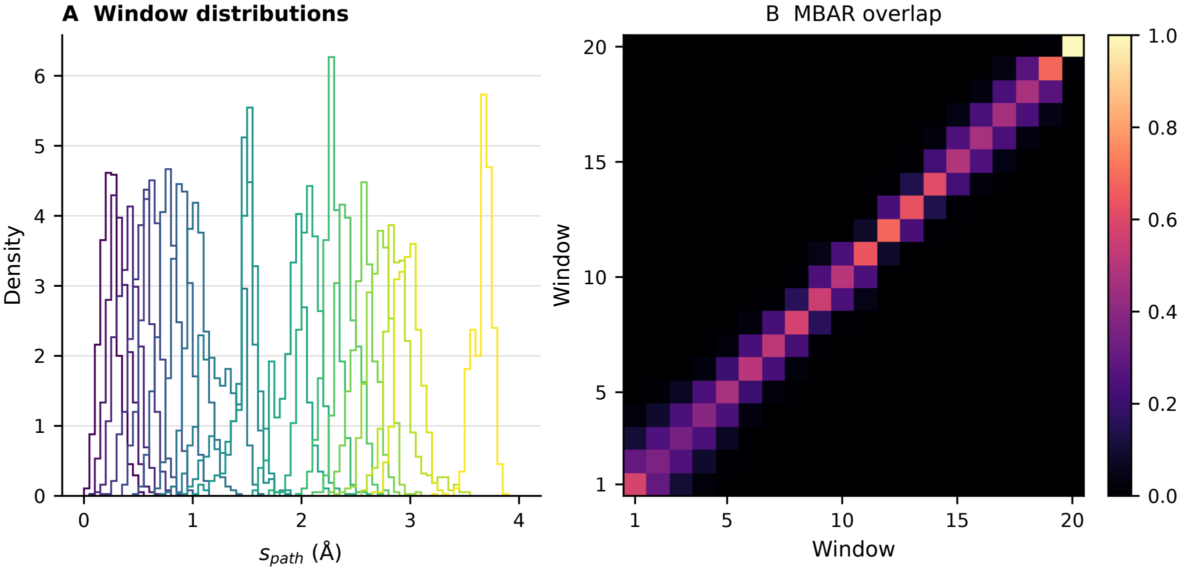


**Figure S20:** Sampling diagnostics for all twenty umbrellas. (A) Normalized histograms projected onto $s_{\mathrm{path}}$, colored by window order from purple to yellow. (B) MBAR overlap matrix evaluated in the three biased coordinates. The final window has minimal overlap with the preceding window, despite some overlap in the one-dimensional projection.

### S11 Electronic structure analysis

#### S11.1 Computational details

Electronic descriptors were evaluated for QM/MM trajectory configurations from the ten reactive sampling segments described in Section S7. The original PBE/def2-SVP embedded QM Hamiltonian was used to recover the electronic density at each stored geometry, retaining the original MM environment and atom mapping. The electronic subsystem comprised 113 atoms including the link atoms, with a total charge of $-1$ and 436 electrons. The archived V3 workflow stores the SCF status, molecular geometry, density matrix, occupations, molecular-orbital coefficients and mapping to the AMBER atom indices. The population-analysis pass was performed with PySCF 2.14.0 on the recovered densities; the final corrected standard V3 tables are used here rather than earlier intermediate exports. No geometric relaxation was undertaken for this analysis.

The archived sampling contains 2988 configurations at 0.1-ps spacing within segments (Table S20). Of these, 2986 have strictly converged SCF solutions; segment 02 frame 72 and segment 10 frame 444 are retained in the archive with provisional nonconverged status but are excluded from the following curves. All 2986 strictly converged configurations have RESP-style fits, and 70 selected configurations have accepted QTAIM integrations. The latter constitute a selected subset, not an independent uniformly sampled trajectory.

**Table S20:** Electronic-analysis coverage. Segment numbers refer to the archived PBMetaD trajectory files; the last column counts selected QTAIM integrations.

| Segment | Configurations | Strict SCF | RESP | QTAIM |
|---:|---:|---:|---:|---:|
| 01 | 150 | 150 | 150 | 1 |
| 02 | 150 | 149 | 149 | 1 |
| 03 | 250 | 250 | 250 | 3 |
| 04 | 250 | 250 | 250 | 9 |
| 05 | 250 | 250 | 250 | 4 |
| 06 | 250 | 250 | 250 | 6 |
| 07 | 250 | 250 | 250 | 5 |
| 08 | 500 | 500 | 500 | 3 |
| 09 | 438 | 438 | 438 | 17 |
| 10 | 500 | 499 | 499 | 21 |
| Total | 2988 | 2986 | 2986 | 70 |

##### Atomic populations and electrostatic fits

Mulliken [25] and meta-Löwdin charges were obtained from the AO density and overlap matrices. Hirshfeld partitioning [26] used spherical neutral-atom HF reference densities in the molecular AO basis, with PySCF numerical grid level 3 and an electron-conservation tolerance of 0.02 $e$. CM5 charges were obtained from the Hirshfeld populations with the corresponding CM5 corrections [27]. Intrinsic atomic orbitals (IAOs) [28] were generated from the occupied space and the MINAO reference basis, orthonormalized, and used to calculate the atom-resolved charge and C1 $2s$ and $2p$ populations. The occupied space was checked against the captured density; where necessary, the occupied natural orbitals of that density were used instead.

Electrostatic potential (ESP) charges were fitted by constrained least squares on a deterministic multisphere surface with 48 directions per atom at 1.4, 1.6 and 1.8 times the van der Waals radii, excluding points buried in neighboring atomic spheres. The potential is that of the QM nuclei and embedded electronic density, not the sum of the QM and external MM potentials. The exact total QM charge constraint was imposed, and the fit residual, conditioning and grid size were archived. The additional single-stage RESP-style fit [29] used the same potential and constraint and minimized

$$\tfrac{1}{2}\|A\mathbf{q} - \mathbf{v}\|^2 + a \sum_{i\,\mathrm{non-H}} (\sqrt{q_i^2 + b^2} - b), \qquad \sum_i q_i = -1, \tag{S22}$$

where $A$ maps point charges to the ESP sampling points, $\mathbf{v}$ is the QM electrostatic potential and $b = 0.1$. Three restraint strengths were archived ($a = 0.0001$, 0.0005 and 0.001); the plots use the intermediate strength 0.0005. The constrained Newton solver was applied without a new SCF calculation. This is a RESP-style charge fit, not a separately parameterized force field.

Quantum theory of atoms in molecules (QTAIM) [30] charges for the selected geometries were obtained by Multiwfn [31] mixed-grid integration, using the medium grid (0.1 bohr spacing) followed by basin-boundary refinement. Acceptance required the absolute total electron integration error and unassigned integral to be at most 0.01 $e$; the refined integration rather than the preliminary trust-sphere result was parsed. The figures show raw basin charges (nuclear charge minus integrated basin population); no forced normalization is used. Individual finer-grid convergence was not established for all selected geometries.

##### Bond orders, water-relay descriptors and C1 geometry

Mayer bond orders [32] were computed from the AO density–overlap product, and Wiberg indices from the orthonormalized population representation. The reaction-site pairs comprise C1–leaving O, C1–nucleophilic O, C1–O5, acid O–acid H and acid H–leaving O. For the two relay waters, the atomic oxygen charge is augmented by the fractionally assigned charges of relay hydrogens. For proton $h$ and potential acceptor $i$, the archived smooth assignment uses

$$w_{ih} = \frac{\exp[-12(r_{ih} - r_{\mathrm{min},h})]}{\sum_j \exp[-12(r_{jh} - r_{\mathrm{min},h})]}, \tag{S23}$$

with distances in Å and all weights set to zero when $r_{\mathrm{min},h} > 1.45$ Å. The resulting fragment charge is $Q_i = q_i + \sum_h w_{ih} q_h$. Fixed atom groups are also retained in the archive. The relay coordinates are $q_6 = d_5 - d_6$ and $q_{\mathrm{Asp}} = d_{11} - d_{12}$, using the atom pairs defined in the PLUMED inputs (Section S7); the base residue is D304 in manuscript numbering.

Pyramidalization of C1 was monitored by the distance from C1 to the plane through C2, O5 and H1 and by the sum of the three bond angles subtended by these neighbors at C1. IAO $2s$ and $2p$ populations are orbital populations rather than formal hybridization percentages. Selected auxiliary localized-orbital and density/ELF analyses are retained in the electronic archive where available; the present plots use the quantitative frame-level descriptors.

#### S11.2 Electronic descriptors along the reaction

The curves in **Figures S21–S24** are arithmetic means of strictly converged configurations in 0.1-Å path-distance bins containing at least five configurations. They are conditional averages of the archived biased samples, not Boltzmann-reweighted equilibrium averages. QTAIM points are shown individually, using the exact segment/frame pairing with the corresponding path coordinate. For cross-method comparisons of atomic charges, the AMBER indices for C1, O5, leaving O and nucleophilic O are 7986, 7988, 7985 and 8414, respectively.

Several independent descriptors characterize the changing electronic environment: the loss of the C1–leaving oxygen bond order and later increase of the C1–nucleophilic oxygen bond order accompany a transient increase in C1–O5 bond order. The C1 height decreases in the middle of the reaction coordinate and the three-neighbor angle sum approaches $360^\circ$, consistent with a more nearly planar anomeric center. The proton-transfer coordinates and water-fragment charges describe the later proton-relay rearrangement. Absolute partial charges depend on the chosen partitioning scheme, particularly for C1, and should not be equated to formal oxidation states or integer transferred charges.

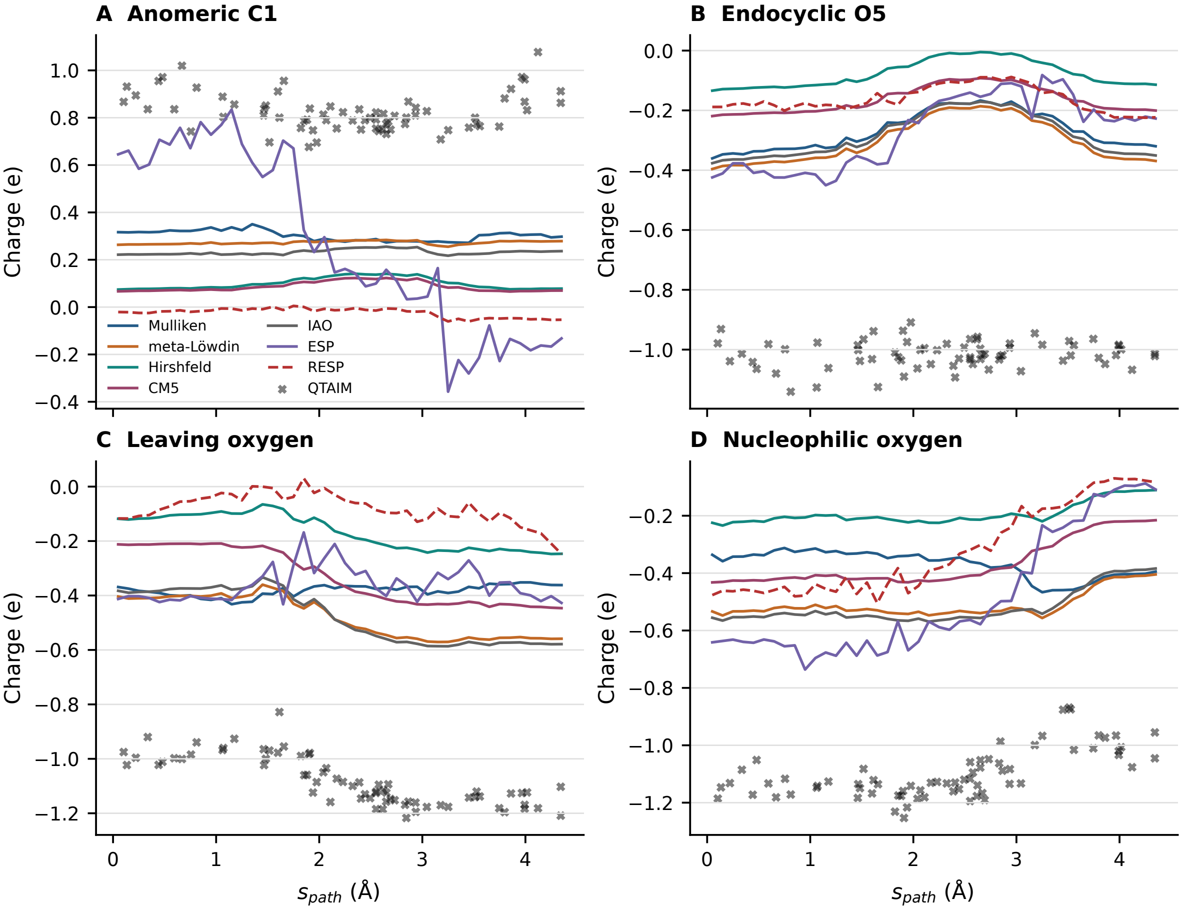


**Figure S21:** Comparison of population-derived and electrostatic-fit atomic charges for C1 (A), O5 (B), leaving oxygen (C) and nucleophilic oxygen (D). Curves denote conditional binned means of the strictly converged embedded densities; black crosses denote individual accepted QTAIM calculations. RESP uses $a = 0.0005$.

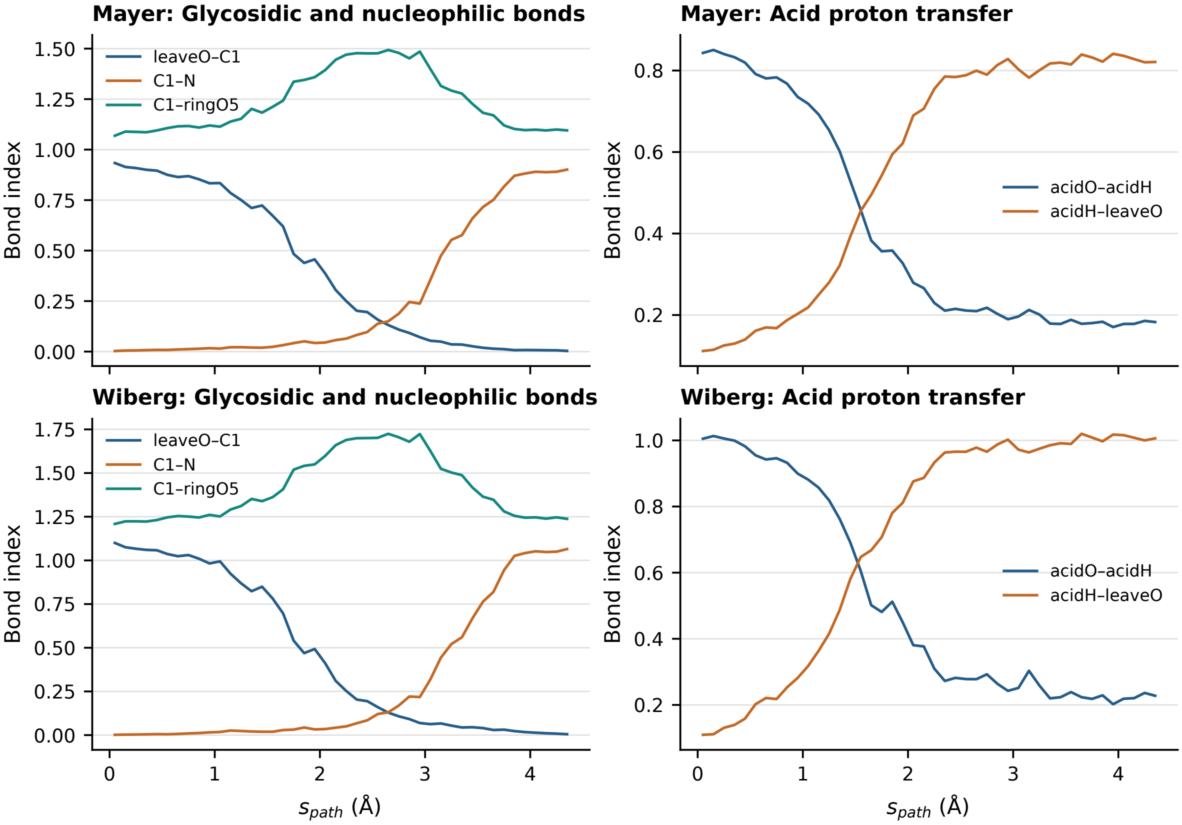


**Figure S22:** Mayer (top) and Wiberg (bottom) bond indices along the path. Left: cleavage and formation of the glycosidic bonds and the endocyclic C1–O5 bond. Right: proton transfer from the catalytic acid to the leaving oxygen.

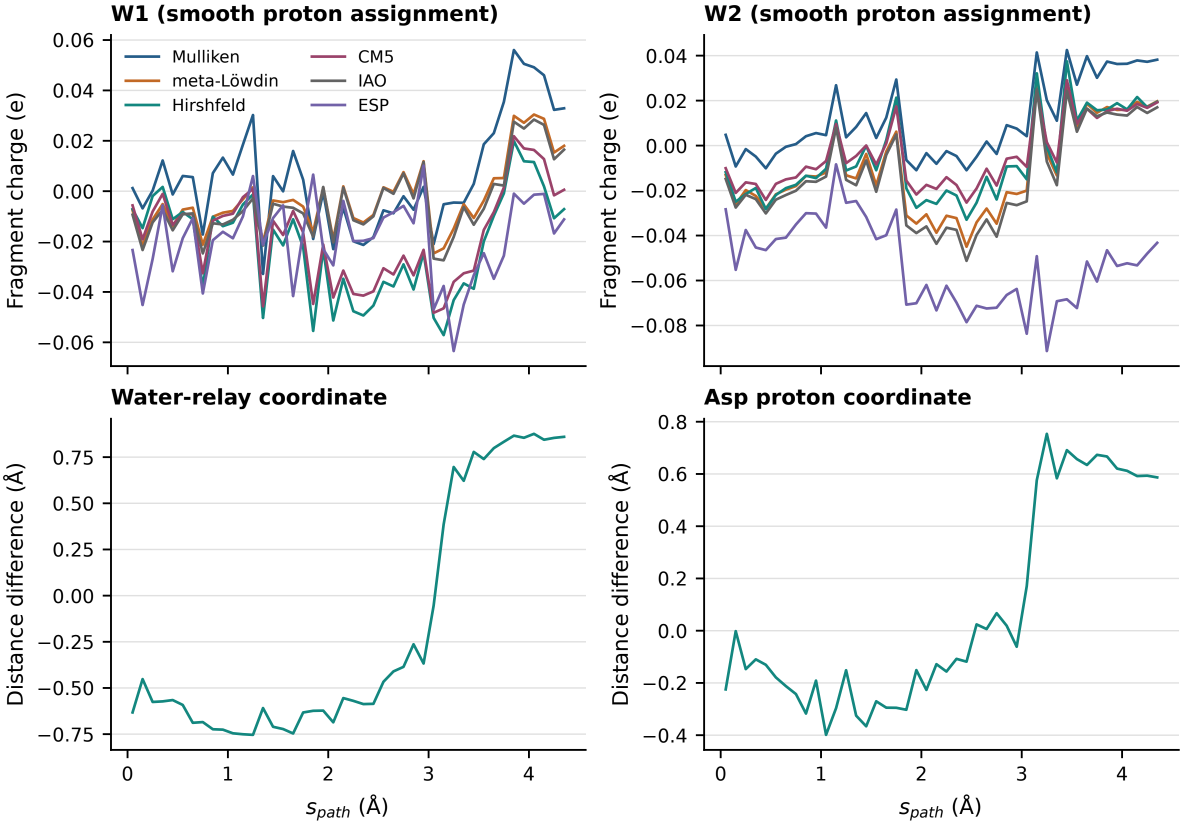


**Figure S23:** Relay-water fragment charges using smooth assignment of the hydrogen charges (top) and geometric proton-transfer descriptors $q_6$ and $q_{\mathrm{Asp}}$ (bottom). The waters W1 and W2 refer to AMBER oxygen indices 9323 and 9110, respectively. All curves are conditional binned means.

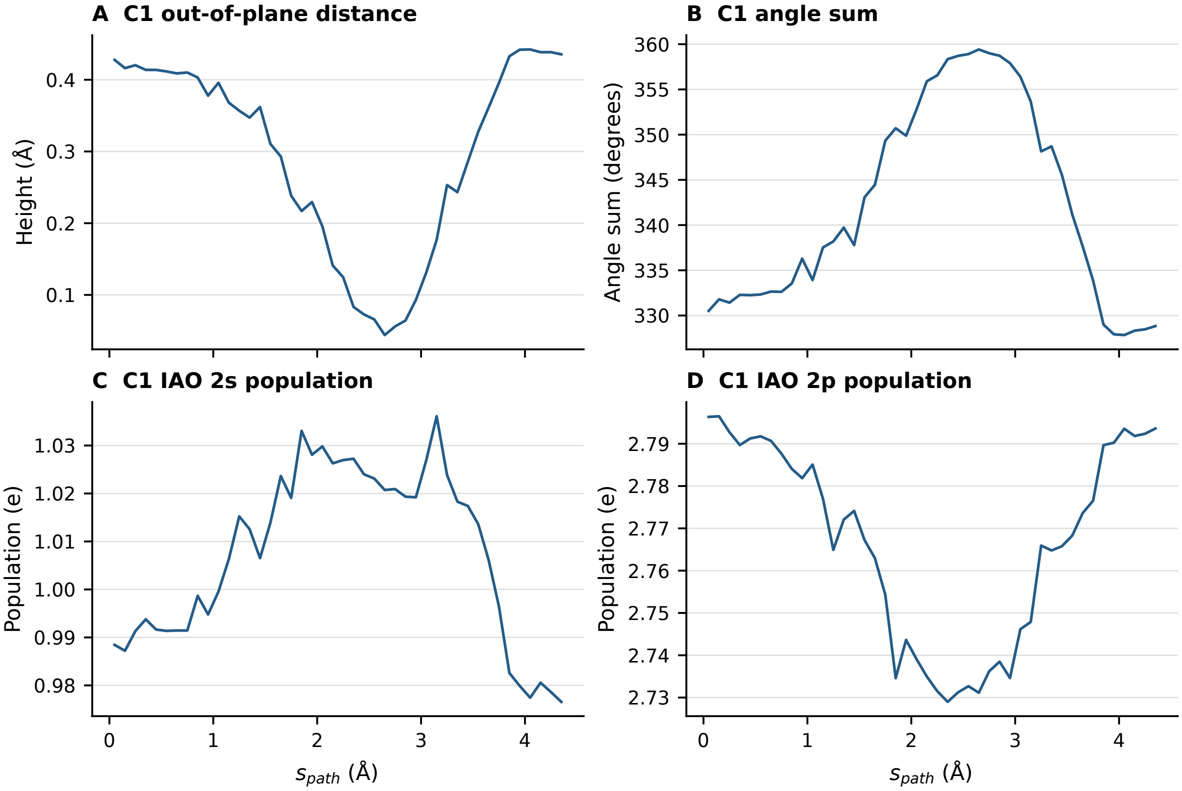


**Figure S24:** Geometry and IAO populations of the anomeric carbon along the reactive path: (A) height relative to the C2/O5/H1 plane, (B) sum of the three neighbor angles, (C) IAO 2$s$ population and (D) IAO 2$p$ population. A small height and an angle sum approaching $360^\circ$ characterize a nearly planar C1 environment.

### S12 Statistical analysis and convergence

#### S12.1 Data selection and conditional structural statistics

The statistical archive contains the three synchronized PLUMED time series (path and chemical distances, proton relay, and puckering) for each of the ten PBMetaD segments described in Section S7. The earlier combined files span portions of the first seven blocks (153041 records in the path-series export); the individual segment files were used here to avoid ambiguity associated with time resets and differing production lengths. Within every block, the records were joined by their local time after removing the identical repeated initial record of block 10. The resulting 298861 unique records have a 1-fs interval. All three series have exactly matching local timestamps within each block. The independent 20-ps product-complex trajectory (Section S8) supplies another 20000 records. These are high-frequency observations, not independent samples.

To reconstruct the structural statistics used for representative-frame selection, RC, A, TS and B were assigned using the center and half-width retained in `representative_PDB/selection_settings.json`:

$$\mathcal{S}_k = \{i : s_k - 0.05 \leq s_{\text{path}}(i) < s_k + 0.05\}, \quad (s_{\text{RC}}, s_{\text{A}}, s_{\text{TS}}, s_{\text{B}}) = (0.190156, 1.498167, 2.225000, 3.008176)\ \text{Å}. \tag{S24}$$

The product-side records instead employ the distance-based classification of Section S8: PC comprises records with $d_1 < 2.30132757$ Å (both chair and distorted rings); the complementary records are denoted $\text{PC}_{\text{alt}}$ here (the historical analysis label `PCprime`). This operational label is distinct from the distorted $\text{PC}'$ conformer depicted in Section S13. The eight distances in Table S21 are the same as those defined in the PLUMED inputs. Arithmetic means and sample standard deviations were calculated within each selection. For RC, A, TS and B, both moments reproduce the original archived target statistics to better than $5 \times 10^{-9}$ Å (the recorded precision). For PC and $\text{PC}_{\text{alt}}$, small differences from the original reports arise when applying the recovered distance-midpoint proxy; the largest difference in mean distance is 0.0040 Å. The exact earlier PC-state assignments are not included in that report.

These statistics are conditional descriptions of sampled geometries. The PBMetaD samples were not reweighted to equilibrium populations when calculating them; they are not used to compute a new free energy or population difference. The free-energy estimators and their limitations are described in Sections S7, S9 and S10.

**Table S21:** Conditional means ± sample standard deviations (Å) of the eight selected reaction-site distances. PC and $\text{PC}_{\text{alt}}$ are classified using the independent 20-ps PC dynamics rather than a path-coordinate interval.

| | RC | A | TS | B | PC | $\text{PC}_{\text{alt}}$ |
|---|---:|---:|---:|---:|---:|---:|
| $N$ | 10727 | 2270 | 4163 | 1948 | 15231 | 4769 |
| $d_1$ | 0.995 ± 0.033 | 1.248 ± 0.063 | 1.540 ± 0.091 | 1.648 ± 0.112 | 1.694 ± 0.133 | 2.914 ± 0.213 |
| $d_2$ | 1.955 ± 0.082 | 1.246 ± 0.061 | 1.047 ± 0.045 | 1.021 ± 0.038 | 1.020 ± 0.038 | 1.012 ± 0.038 |
| $d_3$ | 1.458 ± 0.043 | 1.597 ± 0.087 | 2.192 ± 0.100 | 2.722 ± 0.151 | 3.199 ± 0.212 | 3.243 ± 0.177 |
| $d_4$ | 3.716 ± 0.056 | 3.117 ± 0.122 | 2.936 ± 0.136 | 2.314 ± 0.112 | 1.475 ± 0.047 | 1.472 ± 0.046 |
| $d_5$ | 1.080 ± 0.193 | 1.007 ± 0.038 | 1.024 ± 0.039 | 1.214 ± 0.274 | 1.966 ± 0.248 | 1.941 ± 0.200 |
| $d_6$ | 1.623 ± 0.297 | 1.740 ± 0.151 | 1.605 ± 0.132 | 1.369 ± 0.236 | 0.996 ± 0.032 | 0.995 ± 0.044 |
| $d_{11}$ | 1.291 ± 0.309 | 1.116 ± 0.103 | 1.213 ± 0.158 | 1.342 ± 0.274 | 1.741 ± 0.157 | 1.745 ± 0.126 |
| $d_{12}$ | 1.370 ± 0.311 | 1.439 ± 0.160 | 1.311 ± 0.174 | 1.256 ± 0.215 | 1.023 ± 0.037 | 1.020 ± 0.030 |

#### S12.2 Temporal support and block-resampling uncertainty

**Figure S25** shows the number of records contributing to each path-coordinate selection in every segment. Comparing the statistics of segments 01–07 with the entire 01–10 dataset, the numbers of records in the RC, A, TS and B intervals change from 10629, 1754, 93 and 81 to 10727, 2270, 4163 and 1948, respectively. The RMS differences between the eight early and full mean distances are 0.0012, 0.0076, 0.0798 and 0.2049 Å, respectively. The later data are therefore particularly valuable for characterizing the central and product-forming configurations used in the mechanism analysis.

To quantify sampling sensitivity of the conditional means, contiguous blocks of 1 ps were resampled with replacement within each original segment (and within the separate product trajectory), retaining the original number of blocks and any terminal partial block. All records of each block, including those outside the selected interval, enter the resampling procedure; the state selection is then applied in the pooled resample. For each of 2000 repetitions, the mean is evaluated as

$$\overline{d}_k^{*(b)} = \frac{\sum_{j \in \text{resample}(b)} \sum_{i \in j} I_{\mathcal{S}}(i) d_k(i)}{\sum_{j \in \text{resample}(b)} \sum_{i \in j} I_{\mathcal{S}}(i)}. \tag{S25}$$

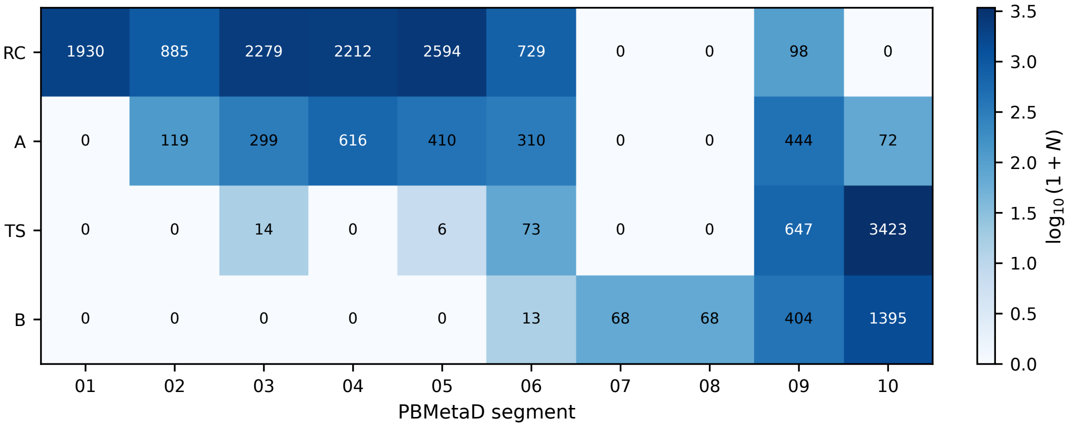


**Figure S25:** Number of high-frequency observations assigned to the four path-coordinate intervals in each of the ten PBMetaD segments. Counts are annotated explicitly; color scales logarithmically with one plus the count. The intervals are defined around the archived reference-state positions, not by thermodynamic basin boundaries.

The 2.5th and 97.5th percentiles of the finite means describe the block-resampling interval, shown in **Figure S26**. Repeating the procedure with 2-ps blocks gives the numerical sensitivity of these intervals to the block length (provided in the accompanying CSV). Resamples with no selected record are omitted from the corresponding state estimate. The observed sample standard deviations describe structural dispersion, whereas the resampling intervals describe variations in the estimated conditional mean. These intervals are descriptive, conditional on the recorded segments and applied biases, rather than a rigorous estimate of equilibrium uncertainty; the blocks are not independent simulations, and unsampled configurations are not represented.

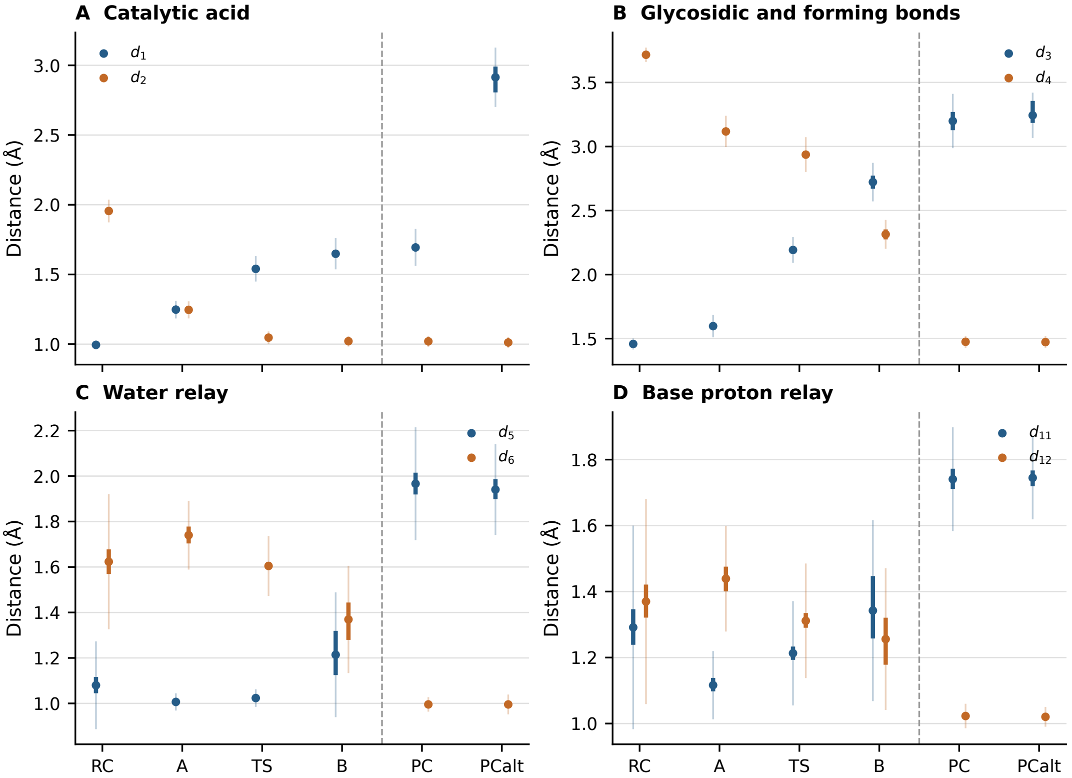


**Figure S26:** Conditional reaction-site distance statistics. Symbols show means, thin pale bars one sample standard deviation, and thick bars the 95% percentile interval from 2000 within-segment 1-ps block-resampling replicates. The dashed divider separates the path-selected states from the independent product trajectory. PCalt denotes the archival `PCprime` distance-defined group (not the distorted $PC'$ panel in **Figure S27**).

The complete statistical arrays, including original and recalculated means, both block lengths and segment counts, accompany the SI plotting script. The repository under `12_Statistical_analysis` retains the raw CV files, HILLS histories and original geometry-audit code. The latter uses geometric bond-distance criteria to classify configurations; it is not an independent free-energy calculation.

### S13 Representative structures

#### S13.1 Selection of trajectory frames

The structures of RC, A, TS, B, PC and PC$'$ shown in **Figure S27** are actual saved QM/MM configurations, not average coordinates or independently minimized stationary points. The selection workflow considered the 2988 stored PBMetaD frames from segments 01–10 and 200 frames of the separate PC trajectory. The path coordinate was evaluated from the three-dimensional vector $(d_1 - d_2, d_3, d_4)$ using the 81 reference nodes of Section S5, with the archived path parameter $\lambda = 781.405711$ Å$^{-2}$ and path scale 4.342697121 Å. Candidate frames were originally screened within $\pm 0.05$ Å of the RC, A, TS and B path-coordinate centers in Section S12. For each candidate, the distance vector

$$\mathbf{d} = (d_1, d_2, d_3, d_4, d_5, d_6, d_{11}, d_{12}) \tag{S26}$$

was ranked by $\mathrm{RMSD}_d = [\sum_{k=1}^{8}(d_k - d_k^*)^2/8]^{1/2}$, where $\mathbf{d}^*$ comprises the archived conditional means (Table S21). For RC only, the selection targets for $d_{11}$ and $d_{12}$ were set to 1.09 and 1.50 Å in the original script; these are structural selection targets and not the ensemble means. No geometry modification was performed. The original RC, A and TS selections involved 105, 22 and 48 candidate frames, respectively. The initially ranked B candidate (block 10, frame 476) was superseded by the archived refined B candidate (block 10, frame 370, rank 11 of 62), as confirmed by the figure-source metadata. The latter has a different path position outside the original narrow B interval; the exact refined selection rule was not recovered. Both selections are retained in the repository.

The chair and distorted PC conformers were selected from the separate 20-ps product trajectory. The original script first assigned records by the $d_1$ criterion of Section S8, then separated PC chair and distorted families at $\theta = 50^\circ$. Puckering angles were calculated with the ring-atom order (AMBER indices 7988, 7986, 8004, 8000, 7996, 7989) using PLUMED.[10] Distances and angular deviations were normalized by their respective reference standard deviations, forming distance and angular RMS $z$-scores $z_d$ and $z_{\mathrm{ang}}$. Angular references were the archived conformational minima at $(155.4^\circ, 24.3^\circ)$ and $(153.0^\circ, 77.1^\circ)$ for the chair and distorted families, respectively, with periodic differences for $\phi$. Candidates within one angular standard deviation of both targets were prioritized, then ranked by $[0.5z_d^2 + 0.5z_{\mathrm{ang}}^2]^{1/2}$. The selected frames were 29 and 90. The historical `PCprime` distance-defined state (frame 136) is separately archived; it is not the distorted panel called PC$'$ in **Figure S27**. In particular, the latter panel's labeled $d_3$, $d_4$ and $d_5$ values (3.56, 1.42 and 2.16 Å) coincide with frame 90, which is stored as `PC_distorted.pdb`.

#### S13.2 Coordinate extraction and provenance

CPPTRAJ extracted each selected trajectory frame (one-based frame number), applied `autoimage`, and retained AMBER residues 1–529, 715 and 786, i.e., protein, both glucan chains and the two catalytic waters. The stripped PDBs contain 8562 atoms. The original AMBER-to-PDB atom map is archived; the final and visualization PDBs were independently confirmed to be byte-identical for all seven archived structural selections. Direct distances calculated from the rounded PDB coordinates agree with the original selected-frame distances to within 0.0011 Å. Table S22 records the exact final structural sources and Cremer–Pople angles obtained directly from the final PDBs, using the same ordered six ring atoms. The underlying ChimeraX inputs retain the source file identities, selection definitions, and the 4-Å heavy-atom contact criterion used for visualization.

**Table S22:** Provenance of the representative QM/MM structures. Time is the stored NetCDF coordinate time (not a globally reset-free MD clock). The last row is retained as a distinct archived geometry and is not depicted in the existing figure. Puckering angles calculated directly from the rounded PDB coordinates are reported to $0.1^\circ$.

| State | Segment | Frame | Time (ps) | $s_{\mathrm{path}}$ (Å) | $\phi$ ($^\circ$) | $\theta$ ($^\circ$) |
|---|---|---:|---:|---:|---:|---:|
| RC | 02 | 114 | 41.4 | 0.143 | 218.6 | 60.8 |
| A | 03 | 77 | 52.7 | 1.498 | 203.7 | 58.5 |
| TS | 10 | 285 | 28.5 | 2.275 | 192.8 | 49.9 |
| B | 10 | 370 | 37.0 | 2.934 | 173.4 | 45.3 |
| PC (chair) | PC MD | 29 | 136.4 | – | 159.6 | 25.6 |
| PC$'$ (distorted) | PC MD | 90 | 142.5 | – | 151.5 | 80.8 |
| PC$_{\mathrm{alt}}$ | PC MD | 136 | 147.1 | – | 166.5 | 21.4 |

**Table S23:** Distances (Å) calculated directly from the final plotted PDBs using the AMBER atom mapping. $PC_{alt}$ is the separate archival distance-defined geometry.

| State | $d_1$ | $d_2$ | $d_3$ | $d_4$ | $d_5$ | $d_6$ | $d_{11}$ | $d_{12}$ |
|---|---|---|---|---|---|---|---|---|
| RC | 0.998 | 1.951 | 1.477 | 3.773 | 1.041 | 1.684 | 1.041 | 1.529 |
| A | 1.284 | 1.261 | 1.557 | 3.095 | 0.979 | 1.797 | 1.072 | 1.496 |
| TS | 1.477 | 1.055 | 2.290 | 2.852 | 1.073 | 1.643 | 1.199 | 1.258 |
| B | 1.483 | 1.027 | 2.788 | 2.420 | 1.121 | 1.341 | 1.528 | 1.055 |
| PC | 1.581 | 1.011 | 3.119 | 1.496 | 1.953 | 1.001 | 1.735 | 1.010 |
| $PC'$ | 1.664 | 1.039 | 3.561 | 1.419 | 2.164 | 0.975 | 1.727 | 0.993 |
| $PC_{alt}$ | 2.877 | 1.022 | 3.196 | 1.402 | 1.784 | 0.981 | 1.751 | 1.010 |

The full representative-structure provenance, extraction inputs, contact table, atom mapping, and scripts are retained in `13_Representative_structures`. The accompanying numerical checks reconstruct distances and ring angles using the archived coordinates without further geometry optimization.

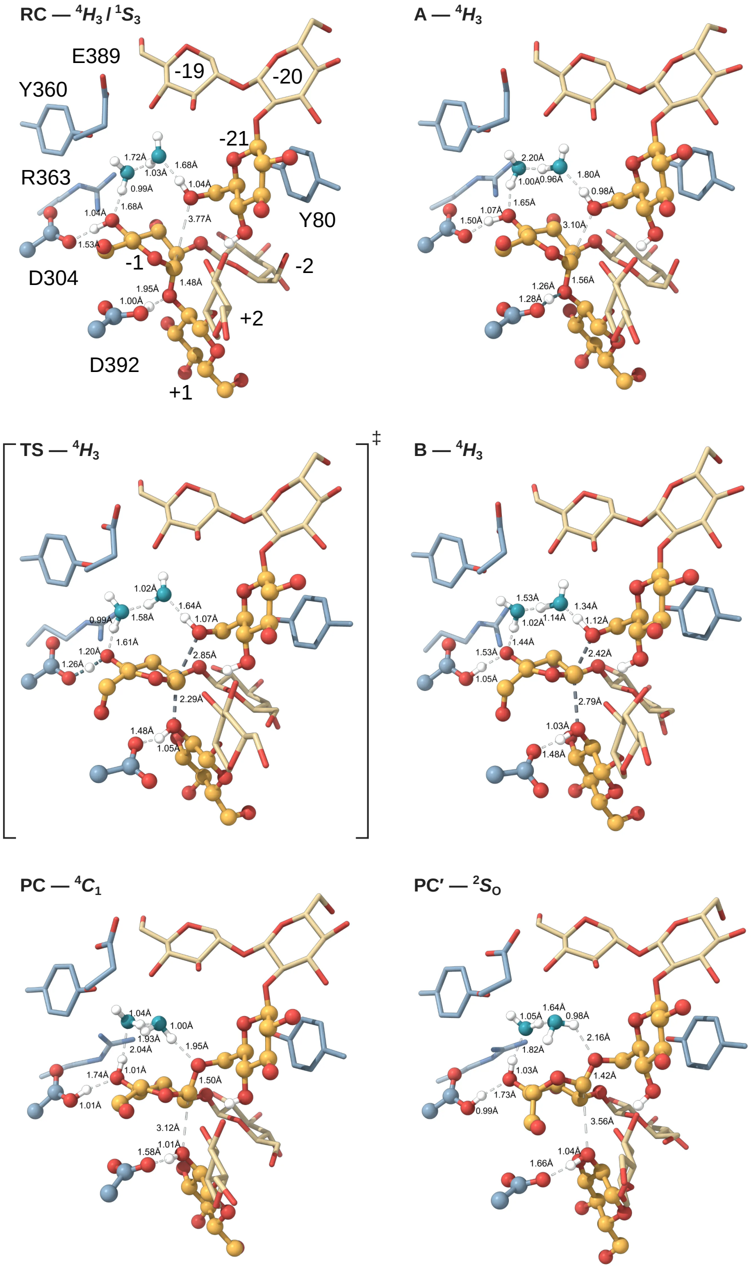


**Figure S27:** Representative QM/MM geometries of the reactive complex (RC), states A, TS and B, and chair and distorted product conformers PC and PC′. The conformation of the $-1$ sugar is indicated in each panel. Selected interatomic distances are given in Å. The distorted PC′ panel corresponds to the archived `PC_distorted` frame (Table S22).

### S14 Cluster models and MLIP/DFT calculations

This section describes the construction of the cluster model, the MLIP reaction-path search, and the DFT single-point refinement of the energy profile. The refined path is sampled discretely; TSclu denotes the highest DFT single-point energy among the completed samples, not a fully optimized DFT transition state.

#### S14.1 Cluster model and MLIP protocol

The cluster model contains 1,144 atoms ($C_{309}H_{614}N_{26}O_{194}S$), is neutral and nonperiodic, and was treated as a singlet. It was constructed from Pesp_a3768_DP21_PeOpgD.pdb by retaining selected protein fragments, the glucan chain and surrounding waters (Table S24). The labelled assembly Pesp_a3768_DP21_PeOpgD_AS.pdb contains 1,146 atoms ($C_{309}H_{616}N_{26}O_{194}S$), whereas the subsequent new-neutral2.xyz, premin-neutral.xyz and min-neutral.xyz files contain 1,144 atoms. The heavy-atom sequence is identical, and all 530 heavy-atom coordinates in new-neutral2.xyz match the labelled assembly to within 0.000005 Å, establishing the residue mapping. Two fewer hydrogen atoms are present in the final cluster; the precise edit history of these hydrogens is not assumed.

**Table S24:** Composition of the cluster model (residue numbering and atom names from the construction PDB).

| Component | Residues and fragments retained |
| --- | --- |
| Protein, chain A<br>36 residue fragments | TYR80, GLN81, ARG84, ARG87, PHE106, PHE110, LEU111, TYR112, ARG165, TYR175, ASP177, GLU178, VAL181, GLN183, TYR187, ARG189, VAL196, TYR197, SER200, ARG202, GLU214, PHE216, MET284, TYR298, ARG299, ASP304, ASP355, GLU357, ALA358, TYR360, ARG363, ILE384, GLU389, THR390, ASN391, ASH392. ASH392 is the restored, protonated catalytic Asp392 (ASN392 in the D392N starting structure). The fragments include truncated side chains and retained backbone segments; these are not 36 complete amino acids. |
| Glucan, chain C<br>25 complete BGC units + terminal fragment | BGC4–BGC28 (25 $\beta$-glucopyranose units); BGC3 contributes its C2 atom and an attached O/H-containing terminal cap. The retained BGC4–BGC28 units are linked through C1–O2 in the construction coordinates. |
| Water, chain A<br>35 molecules | HOH 805, 808, 819, 821, 822, 847, 848, 851, 852, 855, 860, 862, 865, 868, 886, 897, 912, 932, 936, 971, 975, 980, 985, 989, 1013, 1019, 1024, 1037, 1056, 1059, 1062, 1064, 1065, 1067, 1068. The water-selection PDB contains 38 waters; HOH926, HOH994 and HOH1066 are absent from the final labelled assembly. |
| Unlabelled boundary atoms | The construction assembly contains additional atoms with no residue identifier, including the terminal O adjacent to BGC3 C2, a carbon cap attached to the backbone C of ASH392, and added hydrogens. No additional metals are present in the final elemental inventory. |

The starting structure corresponds to the D392N mutant. During cluster construction, we restored catalytic Asp392 in its protonated form (ASH392), replacing Asn392 ND2 with OD2 at the same heavy-atom site and adding the acidic hydrogen HD2. This O–H group is the proton donor monitored by d3. The exact protein fragments and cap positions are defined in the coordinate files.

Boundary constraints. The geometry optimizations employed 41 fixed atoms and 1,103 movable atoms. Comparing new-neutral2.xyz and min-neutral.xyz reveals exactly 41 unchanged positions (within $10^{-4}$ Å; all 41 are identical to the precision of the XYZ files), matching the archived opt-MC optimization summary index for index. All 41 are carbons. Table S25 maps these anchors to their PDB residue and atom names, using the unrelaxed 1,144-atom ordering; none denotes an entirely frozen residue.

**Table S25:** Verified MC boundary anchors, zero-based indices in brackets. All labelled anchors are in chain A.

| Index range | Fixed atom identities (MC) |
| --- | --- |
| 0–45 | TYR80 CB [0]; GLN81 CB [8]; ARG84 CB [13]; ARG87 CB [20]; PHE106 CB [27]; PHE106 CG [28]; PHE110 CB [34]; PHE110 CG [35]; LEU111 CB [41]; TYR112 CB [45] |
| 53–106 | ARG165 CB [53]; TYR175 CB [60]; ASP177 CB [68]; GLU178 CB [72]; VAL181 CB [77]; GLN183 C [80]; TYR187 CB [87]; ARG189 CB [95]; VAL196 CA [102]; TYR197 CB [106] |
| 114–154 | SER200 CB [114]; ARG202 CB [116]; GLU214 CB [123]; PHE216 CB [128]; PHE216 CG [129]; MET284 CB [135]; MET284 CG [136]; TYR298 CB [139]; ARG299 CB [147]; ASP304 CB [154] |
| 158–200 | ASP355 CB [158]; GLU357 CA [162]; ALA358 CB [168]; TYR360 CB [169]; ARG363 CB [177]; ILE384 CB [184]; ILE384 CG1 [185]; GLU389 C [188]; GLU389 CB [190]; THR390 CG2 [200] |
| 982–982 | unlabelled C cap bonded to ASH392 C [982] |

| Index range | Fixed atom identities (MC) |
| --- | --- |

The PC-1 and PC-2 optimization summaries instead record an identical but different index mask: 0, 8, 13, 20, 27, 28, 34, 35, 41, 45, 53, 60, 68, 72, 77, 80, 88, 96, 103, 108, 113, 117, 126, 130, 138, 141, 145, 150, 154, 159, 166, 171, 177, 185, 188, 190, 200, 982, 1133, 1138, 1140. The masks share 23 indices and differ at 18 indices each. A coordinate-based comparison of both the first archived FIRE frames and final product structures identifies only 23 exact positional matches to the MC anchor set; the remaining 18 atoms in each product mask cannot be matched to unchanged MC construction coordinates. In each product mask, three indices correspond to hydrogen atoms, whereas the MC mask contains only carbons. The boundary conditions are therefore not identical, and the endpoint energy difference includes the effects of the respective structural constraints. Scan-2 starts from optimized MC with 41 fixed atoms; the refined search inherits its input flags.

MLIP calculations use ASE [33] and the local MACE-MH-0 checkpoint [34–36] (mace-mh-0.model), the rgd1_b3lyp head, float64 precision, charge 0 and multiplicity 1. Endpoint optimizations: up to 150 FIRE [37] and 1,200 L-BFGS steps, fmax target 0.03 eV/Å. Relaxed scans: up to 150 FIRE steps (fmax = 0.08 eV/Å) and 800 L-BFGS steps (fmax = 0.02 eV/Å), with FixInternals and FixAtoms for reactive and boundary constraints, respectively.

The descriptors in Table S26 use zero-based indices for the 1,144-atom cluster; add one for one-based numbering. The scripts call the nucleophilic approach d3, labelled d4 here. The SI descriptor d3 is monitored but not constrained.

**Table S26:** Reaction-coordinate definitions and construction-PDB identities.

| Descriptor in this SI | Zero-based pair | PDB identity (chain, residue, atom) |
| --- | --- | --- |
| d1: glycosidic C–O cleavage | O531 – C541 | C:BGC7 O2 – C:BGC8 C1 |
| d2: proton-transfer distance | H224 – O531 | A:ASH392 HD2 – C:BGC7 O2 |
| d3: acid donor O–H (monitored) | O216 – H224 | A:ASH392 OD2 – HD2 |
| d4: nucleophilic approach | C541 – O766 | C:BGC8 C1 – C:BGC28 O6 |

#### S14.2 Initial combined-coordinate scan

An initial relaxed scan (opt-mh1/scan-2/) was performed using the combined coordinate q = d1 − d2 − d4, from −4.18 to +0.82 Å in 0.05 Å increments (101 points). The initial structure was enzyme_MC_local_mh0_rgd1_opt_optimized.extxyz. **Figure S28** shows the potential energy and the evolution of all four geometric descriptors. The highest sampled energy occurs at step 43 (q = −2.03 Å; 22.69 kcal/mol). However, between steps 43 and 44, the energy drops by 6.22 kcal/mol and the four distances change abruptly: d1 from 1.887 to 2.455 Å, d2 from 1.279 to 1.000 Å, d3 from 1.153 to 1.742 Å and d4 from 2.638 to 3.435 Å. This discontinuity indicates that the initial scan does not resolve the intervening reaction segment. Step 43 was therefore used only as a starting TS-like geometry for a refined search, not as the final TS.

#### S14.3 Continuous refinement of the reaction segment

To resolve the region between the preliminary TS-like structure in **Figure S28** and the subsequent minimum, the stored step-43 geometry was used to initiate a three-distance constrained search (path-search/mep_3cv_greedy_scan_local_mh0_rgd1.py). At each macro-step, d1 was increased by 0.025 Å relative to the preceding selected structure. Nine nearby candidates were generated by independently decreasing d2 and d4 by 0, 0.0125 or 0.025 Å. Each candidate was initialized from the preceding selected geometry and relaxed under the three distance constraints, while d3 was allowed to evolve freely. The candidate with the lowest relaxed MLIP potential energy was retained as the starting geometry for the next macro-step. Since all nine candidates share the same preceding reference energy, this is equivalent to selecting the smallest energy increase during the ascent, or the largest energy decrease during the descent. Repeating this procedure traces a locally selected low-energy route while progressively elongating the glycosidic bond and allowing the two forming bonds to advance when energetically favorable. This is a discrete path-selection strategy, not a symmetric transverse saddle-point search or a globally optimized minimum-energy path.

The archived data contain 49 complete macro-steps and 441 successful constrained optimizations; incomplete step 50 was excluded. All 441 optimizations reached a final logged L-BFGS fmax below 0.02 eV/Å (maximum 0.01999 eV/Å). The refined profile rises to its maximum at macro-step 10 (candidate 6), then descends toward a local minimum at macro-step 35 (12.99 kcal/mol relative to the initial scan reference). The additional points

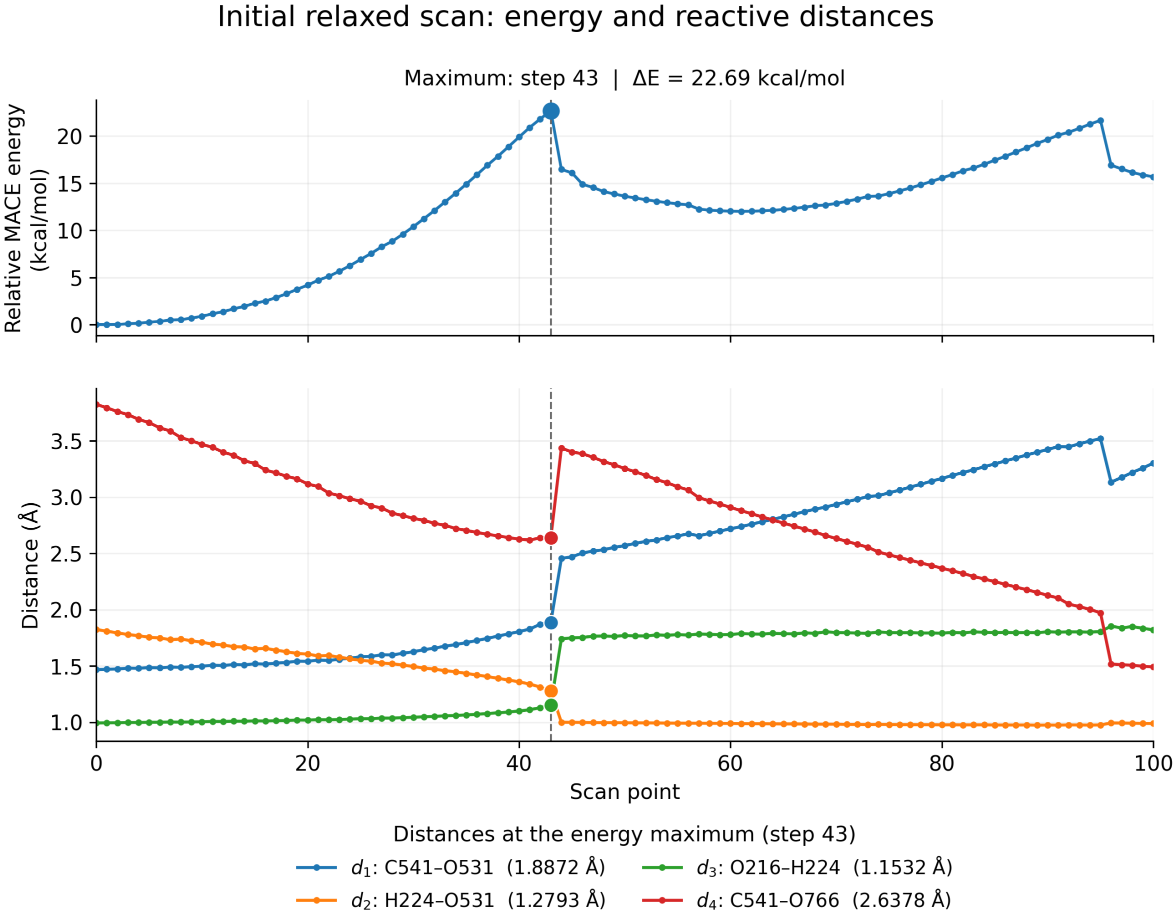


**Figure S28:** Initial relaxed scan along q = d1 − d2 − d4, showing the relative MLIP potential energy and four reactive distances. Step 43 is the highest sampled point of this preliminary scan; the abrupt change at step 44 motivates the refined search in **Figure S29**. Energies are referenced to the first relaxed point of this scan (step 0), not to the independently optimized MC used in Table S27.

describe the region around and beyond this minimum. **Figure S29** thus resolves the reaction segment from the preliminary TS-like geometry toward the following minimum; exact identity of this minimum with a separately optimized minimum is not established by the archive.

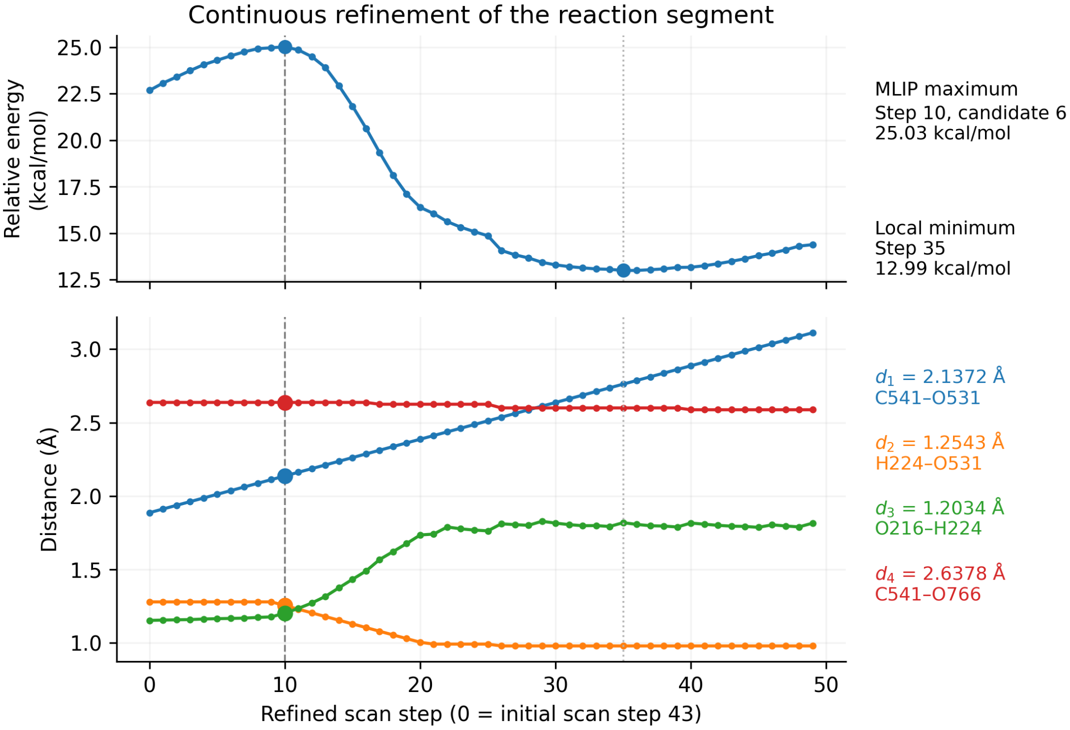


**Figure S29:** Continuous refinement from step 43 of **Figure S28** (shown as step 0) toward the subsequent minimum. The 49 completed macro-steps show the relative MLIP energy and four reactive distances. The MLIP maximum is step 10, candidate 6; the DFT-selected TSclu instead corresponds to step 9, candidate 0 (Table S27). Energies in the plot share the reference of **Figure S28**.

#### S14.4 DFT single-point refinement and assignment of TSclu

The DFT single-point energies were recovered from the ORCA output files in the separate path-search calculation series (mep-001 through mep-023), rather than from the earlier orca-clusters/newTS structure. The first 13 outputs completed; steps 14–23 did not yield verified final energies. Among the completed samples, the DFT maximum is mep-009, corresponding to selected macro-step 9 (candidate 0). We denote this geometry TSclu. The neighboring selected structures mep-008 (preTSclu) and mep-010 (postTSclu) lie 0.3835 and 0.1022 kcal/mol below it, respectively. The MLIP maximum is postTSclu, one macro-step later than the DFT maximum ($\Delta$d1 = 0.025 Å). Thus the discrete DFT-corrected profile exhibits a local maximum at TSclu along the sampled path.

**Table S27:** Matched MLIP/DFT geometries and relative electronic energies. Both energy columns are referenced to the independently optimized MC; distances are in Å and energies in kcal/mol.

| Structure | Step | d1 | d2 | d3 | d4 | $\Delta$E MLIP | $\Delta$E DFT |
|---|---|---|---|---|---|---|---|
| MC | — | 1.4667 | 1.8232 | 0.9939 | 3.8199 | 0.000 | 0.000 |
| preTSclu | 8 | 2.0872 | 1.2793 | 1.1736 | 2.6378 | 24.773 | 20.720 |
| TSclu | 9 | 2.1122 | 1.2793 | 1.1773 | 2.6378 | 24.821 | 21.103 |
| postTSclu | 10 | 2.1372 | 1.2544 | 1.2034 | 2.6378 | 24.874 | 21.001 |
| PC-1 | — | 3.4858 | 0.9859 | 1.8143 | 1.4547 | -0.264 | -6.953 |
| PC-2 | — | 3.4733 | 0.9854 | 1.8389 | 1.4549 | 6.164 | 3.270 |

The reference energies are EMLIP(MC) = $-766290.8178063547$ eV and EDFT(MC) = $-28507.663026917493$ Eh. The DFT barrier along the completed sampled path is 21.103 kcal/mol. At TSclu the MLIP energy is 24.821 kcal/mol, whereas the maximum MLIP energy along the refined path is 24.874 kcal/mol at step 10.

The reference used in **Figures S28–S30** is the first relaxed scan point, so these plotted energies must not be directly identified with the MC-referenced energies in Table S27.

All 26 available input files for MC, PC-1, PC-2 and mep-001–023 specify identical electronic-structure settings apart from geometry file names: ORCA 6.1.0 [38, 39] (completed outputs), PBE/def2-SVP [14, 15], TightSCF, DEFGRID2, RI and CPCM [40] ($\varepsilon = 10.0$, refractive index = 1.0; charge 0, multiplicity 1). The reported DFT energies are the final “FINAL SINGLE POINT ENERGY” entries, not energies stored in XYZ comments. For the six geometries in Table S27, coordinate comparison against the archived MLIP sources gives RMSD = 0.00000000 Å at the reported precision. The DFT energies therefore evaluate the MLIP geometries without DFT relaxation; the individual ORCA inputs and outputs are archived in the cluster-model repository section. Each completed output contains one final single-point energy and a normal termination marker. No vibrational frequencies, zero-point corrections, enthalpies or Gibbs energies were recovered from these outputs.

**Table S28:** Absolute energies underlying Table S27.

| Structure | MLIP energy (eV) | DFT energy (Eh) |
| --- | --- | --- |
| MC | -766290.8178063547 | -28507.663026917493 |
| preTSclu | -766289.7435585773 | -28507.630007680564 |
| TSclu | -766289.7414770756 | -28507.629396580451 |
| postTSclu | -766289.7391733194 | -28507.629559500725 |
| PC-1 | -766290.8292377734 | -28507.674107315252 |
| PC-2 | -766290.5505164786 | -28507.657816368795 |

#### S14.5 Product-side ten-term scan and proton-relay pathway

A separate 132-point relaxed scan in *opt-mh1/scan3/* starts from *frame_095.extxyz*. Exact coordinate comparison shows that this input geometry is identical to step 95 of the original combined-CV scan in **Figure S28**. Therefore, the energies reported here are referenced to the same zero as **Figures S28–S29**, namely step 0 of the initial combined-coordinate scan. With this common reference, the input structure corresponds to $\Delta E = 21.67$ kcal/mol, the first relaxed point of the ten-term scan lies at $\Delta E = 18.72$ kcal/mol, the scan reaches a local maximum at step 11 ($\Delta E = 22.77$ kcal/mol), and the final point (step 131) lies at $\Delta E = 0.76$ kcal/mol.

The ten-term collective variable follows the product-side proton relay while tracking cleavage and formation of the glycosidic linkage. The construction-PDB heavy-atom mapping identifies O6 of BGC28 (O766), water HOH1056 (O975, Ow1), water HOH985 (O969, Ow2), O4 of BGC8 (O544), and the terminal carboxylate oxygen of Asp304 (D304; O157, OD2). The archived runtime definition is q10 = r1 + r2 + r3 + r4 + r5 − r6 − r7 − r8 − r9 − r10, where r1–r4 are donor O–H distances, r7–r10 are the corresponding acceptor O···H distances, and r5/r6 monitor glycosidic linkage cleavage/formation.

**Table S29:** Ten-term collective variable and distance definitions (zero-based indexing).

| Term | Distance | Interpretation |
| --- | --- | --- |
| r1 | d(O766,H1071) | donor O6–H bond |
| r2 | d(O975,H1129) | donor Ow1–H bond |
| r3 | d(O969,H1117) | donor Ow2–H bond |
| r4 | d(O544,H1009) | donor O4–H bond |
| r5 | d(O531,C541) | broken glycosidic bond |
| r6 | d(C541,O766) | forming glycosidic bond |
| r7 | d(O975,H1071) | acceptor Ow1···H(O6) distance |
| r8 | d(O969,H1129) | acceptor Ow2···H(Ow1) distance |
| r9 | d(O544,H1117) | acceptor O4···H(Ow2) distance |
| r10 | d(O157,H1009) | acceptor Asp304···H(O4) distance |

The product-side scan complements **Figures S28–S29**: the latter locate the main TS region and subsequent minimum, while **Figure S30** follows proton redistribution along the O6/water/water/O4/Asp304 relay as the new glycosidic bond is formed.

In addition to the product complex PC-1, in which the proton relay ends at Asp304 (D304), we manually constructed an alternative product-like arrangement (PC-2) in which Glu389 (E389) accepts the proton instead. Both structures were optimized using the MLIP and evaluated using ORCA single-point calculations. Relative to MC, PC-1 lies at −6.953 kcal/mol and PC-2 at +3.270 kcal/mol at the DFT level; the difference is 10.223 kcal/mol in favor of PC-1. The corresponding MLIP energy difference is 6.427 kcal/mol. The optimized PC-1

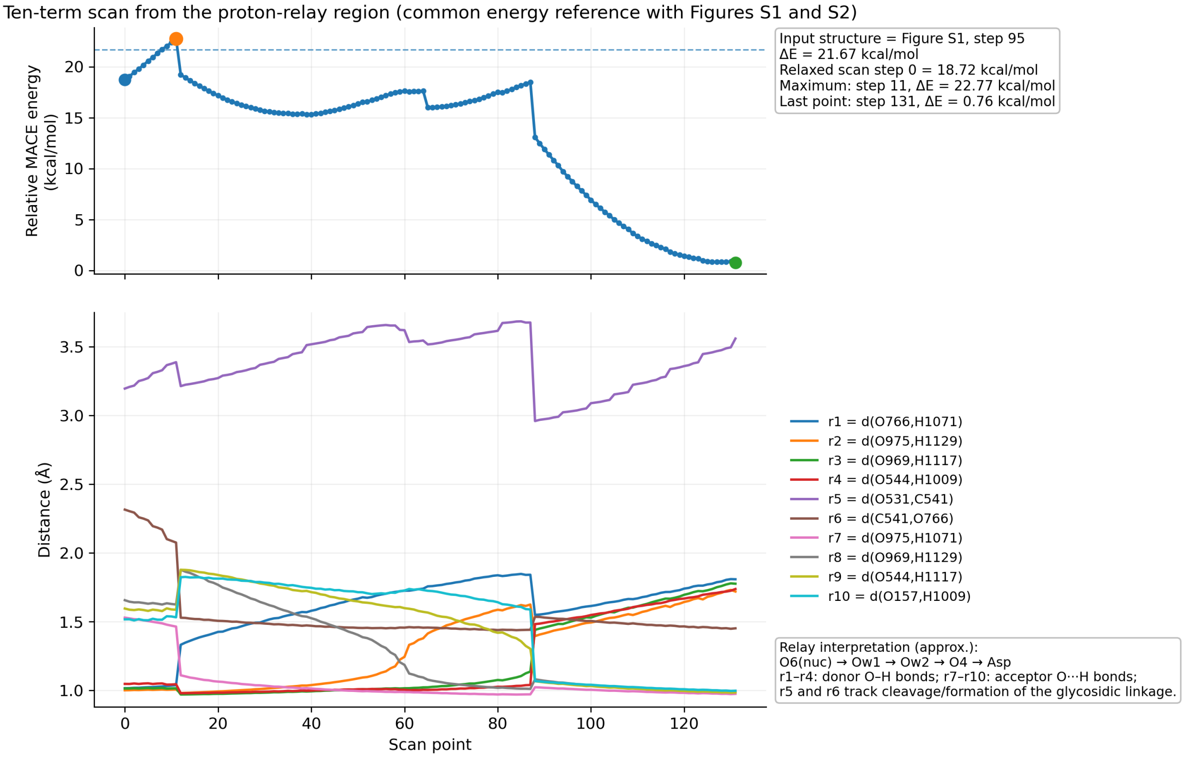


**Figure S30:** Ten-term constrained scan initiated from frame_095.extxyz (identical to **Figure S28**, step 95). Top: relative MLIP energy referenced to the first relaxed point of the initial combined-coordinate scan (step 0), as in **Figures S28–S29**. The dashed horizontal line marks the energy of the input structure from **Figure S28**, step 95. Bottom: evolution of the ten distances. The relay follows O6(BGC28) → Ow1(HOH1056) → Ow2(HOH985) → O4(BGC8) → Asp304(OD2); r5 and r6 track cleavage and formation of the glycosidic linkage.

geometry has an O–H distance of 0.998 Å between D304 OD2 and H1009; for PC-2 the E389 OE1–H996 distance is 1.013 Å. In contrast, the closest H to D304 OD2 in PC-2 is 1.793 Å and the closest H to E389 OE1 in PC-1 is 1.584 Å. These distances support the assigned protonated base in each product geometry. These are electronic energy differences for the two sampled product geometries, not free-energy differences.

The original source names enzyme_MC, enzyme_PC1 and enzyme_PC2 identify the optimized MC, PC-1 and PC-2 structures, respectively. The geometries in Table S27 are identical to the matched geometries evaluated at the DFT level. Their exact source paths are given in Section S14.7.

#### S14.6 Interpretation and limits of the stationary-point assignment

The energy rise from preTSclu to TSclu and decrease from TSclu to postTSclu establish a discrete local maximum along the sampled, constrained path. Neither this maximum nor the MLIP maximum demonstrates the existence of a first-order saddle point on the unconstrained DFT potential-energy surface.

Stationary-point validation requires a gradient/Hessian analysis, the unstable mode and connectivity to the relevant minima, with the frozen degrees of freedom reported explicitly.

The DFT single points evaluate MLIP-relaxed structures, not a DFT-optimized path. The profile after mep-013 is incomplete, and physical equivalence of the MC and product boundary masks has not been established.

The 21.103 kcal/mol value is a sampled electronic energy maximum relative to MC, not a free-energy barrier of the full network.

#### S14.7 Source provenance

**Table S30:** Archived MLIP source files for the reaction-path workflow.

| Evidence | Archive path (within opt-mace/) |
| --- | --- |
| Initial coupled scan | opt-mh1/scan-2/*cv3scan_energies.csv; *cv3scan_summary.json |

| Evidence | Archive path (within opt-mace/) |
| --- | --- |
| Selected-path search algorithm | path-search/mep_3cv_greedy_scan_local_mh0_rgd1.py |
| Search starting geometry | path-search/enzyme_local_mh0_rgd1_cv3scan_step043.extxyz |
| Candidate energies and selection | path-search/*3cv_mep/step001..step049/candidates.csv |
| Selected candidate coordinates | path-search/*3cv_mep/stepNNN_*/selected.extxyz |
| Later multibond scan | opt-mh1/scan3/*cv4scan_energies.csv and summary.json |

**Table S31:** Matched geometry provenance. MLIP paths are relative to opt-mace/; the step008–step010 paths additionally share path-search/enzyme_local_mh0_rgd1_3cv_mep/.

| Structure | MLIP geometry file | ORCA output file |
| --- | --- | --- |
| MC | opt-mh1/opt-MC/enzyme_MC_local_mh0_rgd1_opt_optimized.extxyz | orca-clusters/MC-orca.out |
| preTSclu | step008_d1_2p08718A/selected.extxyz (candidate 0) | path-search/mep-008/mep-008.out |
| TSclu | step009_d1_2p11218A/selected.extxyz (candidate 0) | path-search/mep-009/mep-009.out |
| postTSclu | step010_d1_2p13718A/selected.extxyz (candidate 6) | path-search/mep-010/mep-010.out |
| PC-1 | opt-mh1/opt-PC-1/enzyme_PC1_local_mh0_rgd1_opt_optimized.extxyz | orca-clusters/PC-1/PC-1-orca.out |
| PC-2 | opt-mh1/enzyme_local_mh0_rgd1_opt_optimized.extxyz | orca-clusters/PC-2/PC-2-orca.out |

Construction files: the parent Pesp_a3768_DP21_PeOpgD.pdb and its _AS_prot.pdb, _AS_prot_H.pdb, _sugar.pdb, _AS_wat.pdb and _AS.pdb derivatives; new-neutral.xyz, new-neutral2.xyz, premin-neutral.xyz and min-neutral.xyz. Retain the labelled assembly and final XYZs together to recover residue membership and atom ordering.

Recompute distances from the relaxed coordinates, not potentially stale extxyz metadata. Read energies from the corresponding calculator or ORCA output and check fixed-atom flags against the source geometries.

#### S14.8 Comparative electronic reaction energetics and structural visualization

**Figure S31** compares the sampled MLIP and DFT profiles with both energy scales referenced to the independently optimized MC. The local maximum in the DFT profile corresponds to 21.10 kcal/mol, whereas the maximum of the MLIP profile is 24.87 kcal/mol, at the adjacent macro-step. The DFT profile is intentionally terminated at the last completed point (mep-013). A separate panel displays the two optimized product arrangements without interpolating between them and the reaction segment.

The older DFT files labelled TS, newTS, preTS, postTS, IC and related variants are distinct calculations, rather than alternative names for mep-009. The older TS and newTS lie at 28.95 and 20.45 kcal/mol relative to MC, respectively, and the archived geometry audit does not establish that either represents a separate transition state connecting MC to PC-2. The database therefore supports a local maximum for the refined reaction segment and a comparison of the two product electronic energies, but not a second, independently determined E389 activation energy. Neither the sampled maximum nor the product energy differences include thermal or entropic corrections.

The visualization files are derived directly from the six verified XYZ geometries (Table S27) using the construction heavy-atom residue mapping. PDB atom serials equal XYZ indices plus one. Hydrogen names are assigned solely for visualization; the original hydrogen identities and transferred proton indices are retained in a separate mapping table. Bond records are inferred from the instantaneous distances for display and are not force-field topologies. The original XYZ files remain the authoritative coordinates.

#### S14.9 Comparison of cluster and QM/MM ring puckering

To compare the local conformational itineraries on the same coordinate convention, we computed the six-membered Cremer–Pople coordinates [10] directly from the verified cluster XYZ geometries, ring order O5–C1–C2–C3–C4–C5 of BGC8 (zero-based indices 545, 541, 536, 537, 538, 539). The corresponding QM/MM values use the same ring ordering and atom mapping as Section S13. The C1–O5 distances were measured directly from the same coordinates. The numerical results and input hashes are in `notes/S14_puckering_comparison.tsv`;

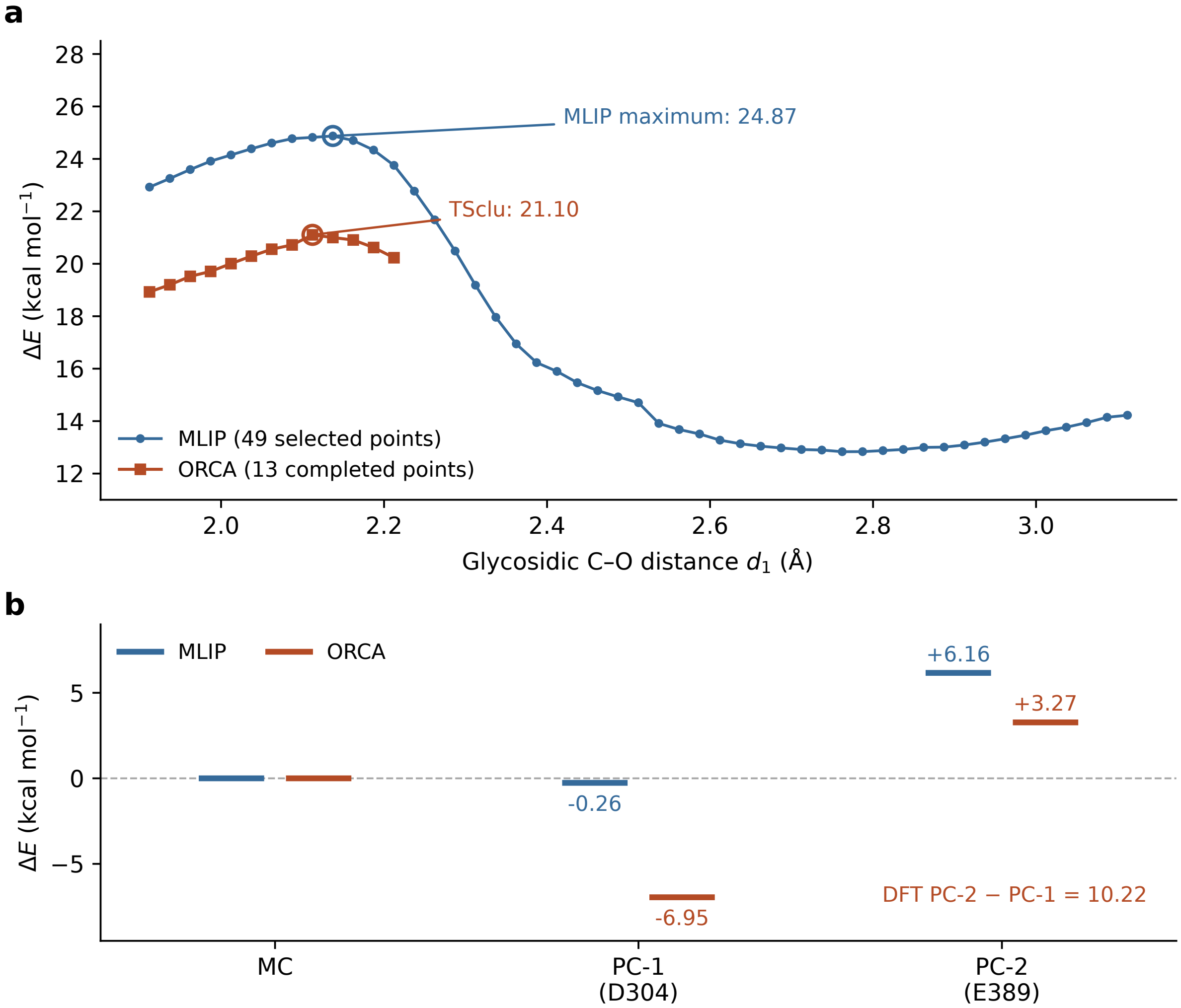


**Figure S31:** Electronic energies of the cluster-model reaction segment and product complexes, relative to MC separately at each level of theory. (a) MLIP selected path (49 points) and matching DFT single points (13 points), plotted against the glycosidic C–O distance d1. Circles highlight the sampled maxima; lines guide the eye between adjacent points. (b) Independently MLIP-optimized product complexes, with protonation of D304 (PC-1) or E389 (PC-2), evaluated at both levels. The product energies are not joined to an uncalculated reaction path.

the script `tools/analyze_cluster_puckering.py` reproduces the values from the repository geometries and representative-frame mapping.

**Table S32:** Cremer–Pople parameters and anomeric C1–O5 distances of the cluster geometries and representative QM/MM structures. Angles are in degrees, puckering amplitude $Q$ and distances in Å. MC denotes the independently optimized cluster reference, not the full enzyme NRC.

| Model | State | $\phi$ | $\theta$ | $Q$ | C1–O5 |
|---|---|---:|---:|---:|---:|
| Cluster | MC | 215.2 | 67.9 | 0.626 | 1.381 |
| Cluster | preTSclu | 202.6 | 58.9 | 0.575 | 1.292 |
| Cluster | TSclu | 202.3 | 58.4 | 0.571 | 1.290 |
| Cluster | postTSclu | 201.9 | 57.8 | 0.569 | 1.288 |
| Cluster | PC-1 | 159.4 | 25.9 | 0.548 | 1.387 |
| Cluster | PC-2 | 159.1 | 24.5 | 0.546 | 1.388 |
| QM/MM | RC | 218.6 | 60.8 | 0.610 | 1.421 |
| QM/MM | TS | 192.8 | 49.9 | 0.408 | 1.267 |
| QM/MM | PC (chair) | 159.6 | 25.6 | 0.525 | 1.390 |
| QM/MM | $PC'$ | 151.5 | 80.8 | 0.756 | 1.422 |

The cluster MC is already distorted, and the sampled TSclu lies closer to the $^4H_3$ region, as does the representative QM/MM TS. Both PC-1 and PC-2 approach the $^4C_1$ chair region. At TSclu the elongated leaving-bond and still-long nucleophilic distances (2.112 and 2.638 Å) are qualitatively consistent with the corresponding QM/MM TS values (2.290 and 2.852 Å); the C1–O5 contraction from 1.381 to 1.290 Å in the cluster and from 1.421 to 1.267 Å between QM/MM RC and TS is consistent with oxocarbenium-ion-like character. These comparisons describe sampled geometries; they do not establish an independently optimized DFT saddle point or determine a charge distribution for the cluster.

The complete cluster model and selected geometries of MC, TSclu, PC-1 and PC-2 are shown in **Figures S32–S33**. The two neighbouring scan structures remain documented in Table S26.

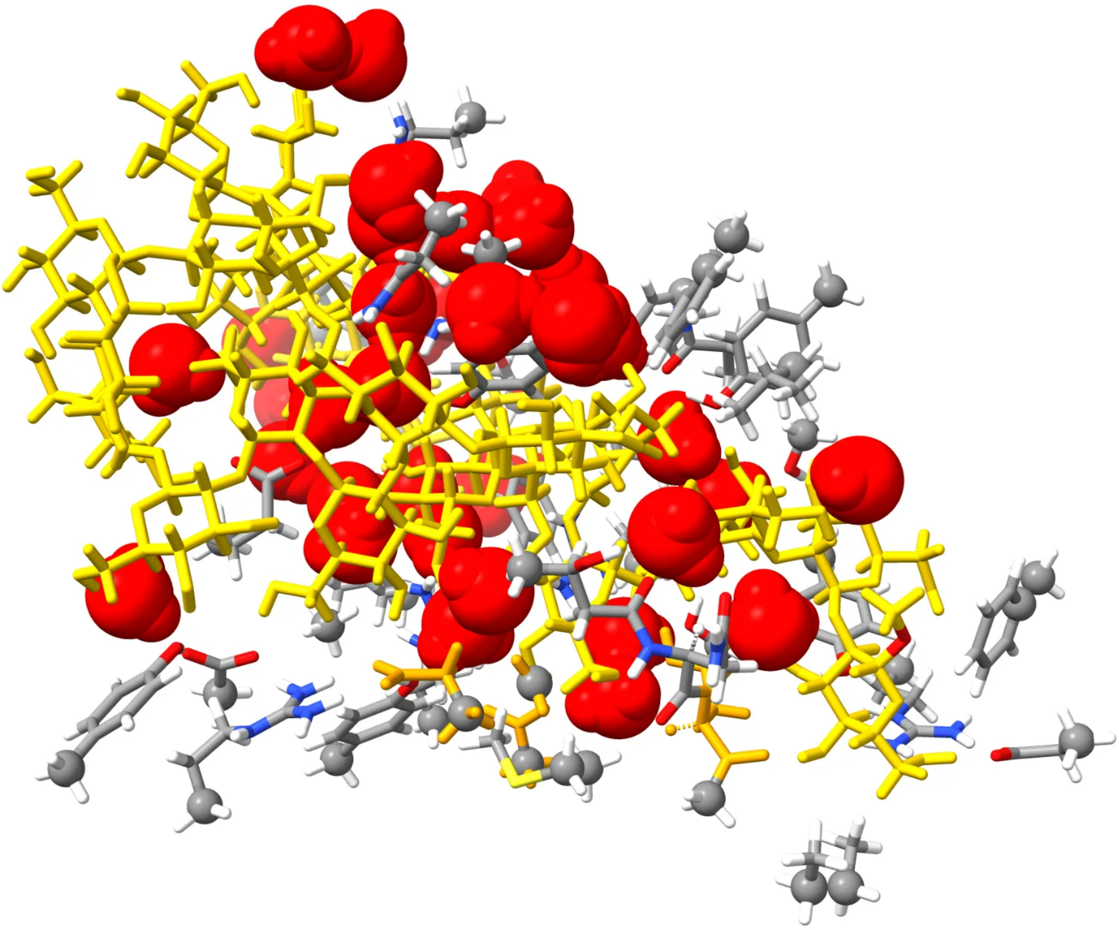

**Figure S32:** Overview of the 1,144-atom cluster model used for the MC optimization. The glucan is shown in yellow, retained water molecules as red spheres, and protein fragments in element colours (D304, E389 and D392 highlighted in orange). The 41 fixed boundary atoms are shown as small grey spheres.

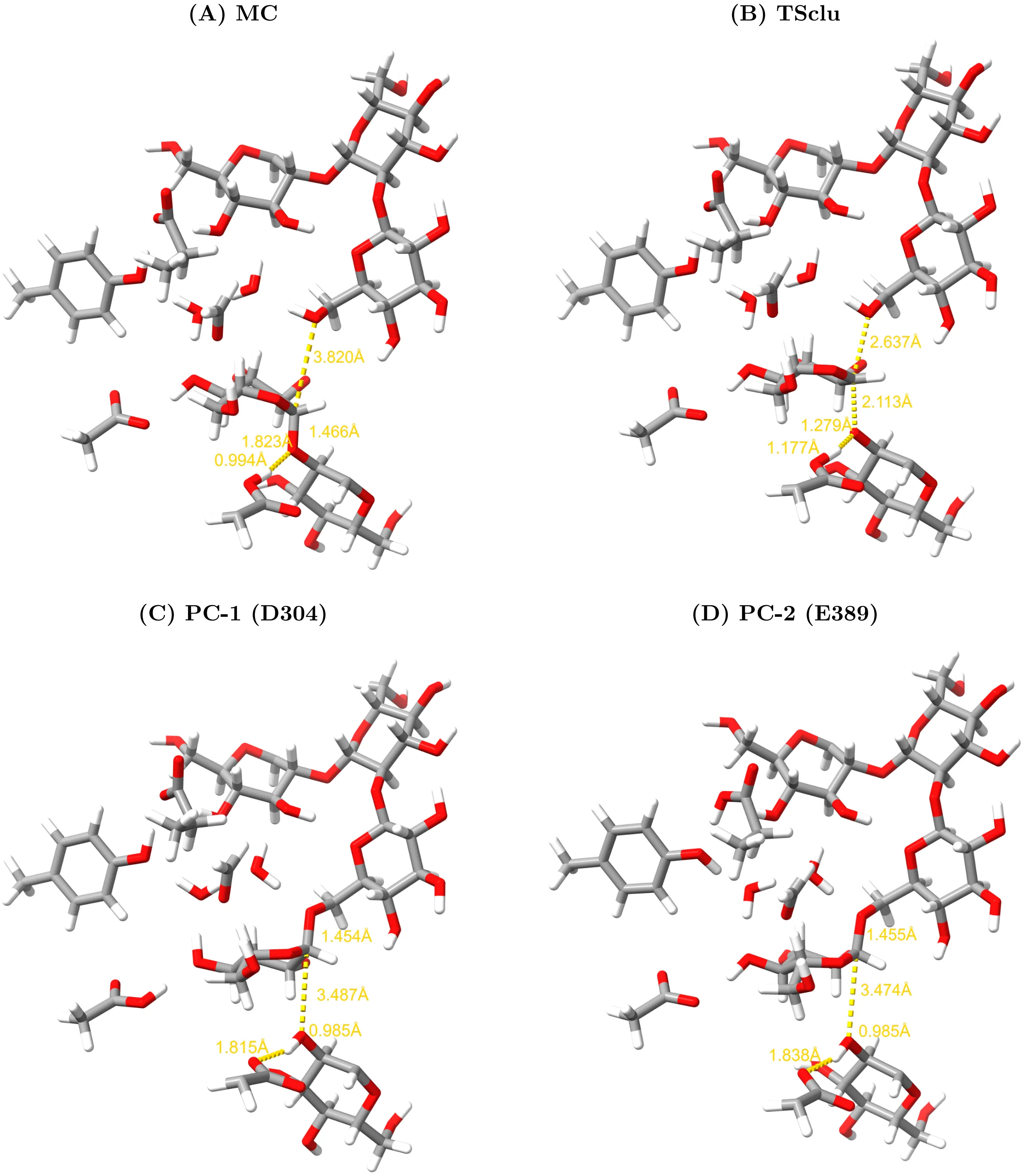


**Figure S33:** Representative cluster-model geometries: (A) MC, (B) TSclu (the sampled DFT energy maximum), and independently optimized products with protonation of (C) D304 or (D) E389. Selected glucosyl units at subsites +1, −1, −19, −20 and −21, catalytic residue fragments D304, D392, E389 and Y360, and relay waters W1 and W2 are displayed. Yellow distance annotations correspond to $d_1$–$d_4$ (Table S26); small rounding differences arise from the visualization PDB coordinates. The product geometries do not establish an alternative reaction path.

### S15 Monte Carlo conformational sampling

#### S15.1 Structural comparisons

The archived structural dataset compares GH186 enzyme–glucan complexes using equivalent local C$\alpha$ alignment positions, mapped glucosyl residues and explicit validation of the intervening glycosidic links. Table S33 reports the archived terminal O6–donor C1 distance and O6–C1–leaving-oxygen attack angle. Multiple crystallographic chains are reported separately, not treated as independent kinetic measurements. The original, aligned and prepared PDB files, residue mapping, contacts and link audit are preserved in `15_Monte_Carlo/source/GH186_MonteCarbo`. The original structural preparation and alignment scripts were not recovered; the deposited coordinate and numerical records document the resulting geometry, but do not constitute a complete automated reconstruction.

**Table S33:** Archival geometrical comparison of GH186 glucan complexes. $X$ is the mapped glucan fragment length; the fragment of hydrolases is not interpreted as a cyclization product.

| Complex (protein/glucan chain) | $X$ | $r$ (Å) | $\alpha$ (°) |
| --- | ---: | ---: | ---: |
| RpOpgD3 (A/C) | 13 | 3.465 | 164.1 |
| XccOpgD (B/C) | 16 | 5.055 | 153.3 |
| CsOpgD2 (A/a) | 18 | 3.607 | 159.0 |
| CsOpgD2 (B/b) | 18 | 3.666 | 159.9 |
| PeOpgD (A/C) | 21 | 3.604 | 157.9 |
| RlOpgD (A/C) | 29 | 3.540 | 164.7 |
| RlOpgD (B/E) | 29 | 3.562 | 165.1 |
| EcOpgD (A/C) | 5 | 11.501 | 104.9 |
| EcOpgD (B/E) | 7 | 18.225 | 105.0 |
| EcOpgG (A/Y) | 9 | 23.257 | 115.8 |

#### S15.2 Free-chain computational model

Two exploratory growth models based on configurational-bias sampling [41] (GlucanMC and GlucanMC V2) were used to examine the geometrical preorganization of linear $\beta$-(1→2)-glucans in the absence of the enzyme. Both use the same rigid all-equatorial $\beta$-D-glucose chair template constructed in RDKit (ETKDG and MMFF94) [42, 43], a C1–O–C2 linkage angle of $115^\circ$, the template bond lengths, and three equally weighted terminal O6 rotamers. The local torsions are $\phi = \text{O5}_i\text{–C1}_i\text{–O2}_{i+1}\text{–C2}_{i+1}$, $\psi = \text{C1}_i\text{–O2}_{i+1}\text{–C2}_{i+1}\text{–C1}_{i+1}$, and $\omega = \text{O5–C5–C6–O6}$. The 5-degree periodic grid covers $[-180^\circ, 175^\circ]$ in $\phi$ and $\psi$. At 300 K, local trial torsions were drawn from a Boltzmann distribution constructed from three illustrative periodic wells ($\phi_0 = 60^\circ$, template $\psi_0 = 120.516^\circ$, widths 40 and 45 degrees, anti-$\psi$ and anti-$\phi$ offsets 0.5 and 3.0 kcal/mol). These potentials are not fitted to a carbohydrate force field or an independently converged PMF. Local steric filtering and a 3.4-Å non-neighbor ring-center hard core were applied; nonlocal atom-level clashes, solvent, internal hydroxymethyl flexibility, ring puckering and chemical transformations were not modeled.

The contact observable was $2.7 \leq r \leq 4.0$ Å, with $r$ the terminal O6–donor C1 separation. Strict near-attack conformations (NACs; see Ref. [44] for the general concept) additionally satisfy $\alpha \geq 145^\circ$; the loose criterion is $2.7 \leq r \leq 5.0$ Å and $\alpha \geq 120^\circ$. V1 uses the reducing-end O1 as a proxy for the leaving-group direction; V2 includes the actual O2 of the next glucose. These geometric thresholds are exploratory, rather than a calibrated reactive basin.

V1 grew $10^7$ histories over DP 10–25, with 24 trial torsion placements per link, batch size 8192 and seed 20261125. If $m$ of $K = 24$ proposals pass the nonlocal hard-core test, the first valid trial is selected and the history weight multiplied by $m/K$ (dead histories have zero weight). The estimated probability is $\sum_h w_h I_h / \sum_h w_h$, with an approximate importance-sampling standard error. Prefix reuse correlates different DP estimates. The effective count $\text{ESS} = (\sum w)^2 / \sum w^2$ is also evaluated within the event subset.

V2 grows intact chains of length $N = X + y$, where $X$ is the putative cyclic fragment and $y$ the released linear tail. Residue 1 bears the nucleophile; C1 of residue $X$ is the donor and O2 of residue $X + 1$ defines the leaving direction. The event is evaluated when residue $X + 1$ exists and propagated during subsequent tail growth. Sequential importance sampling with systematic resampling was used in independent islands. The plain estimator selects the first valid trial, uses incremental weight $m/K$ and resamples. For a guided run with a positive guide function $h$, trial selection is proportional to the valid-trial guide value $h_{\text{new}}$ and the incremental weight is $\sum_k I_k h_{\text{new,k}} / (K h_{\text{old}})$. Observables and partition estimates are corrected by $1/h$; hence the guide changes the proposal rather than the target equilibrium model. The X29 guide was active over the final six growth steps, with floor 0.01, distance width 2.0 Å and angle-width parameter 0.3. The pooled probability is the ratio of island-level unnormalized event and partition estimates; uncertainties use a delete-one-island jackknife. The relative NAC energy is $-RT\ln(P_{X,y}/P_{13,4})$ and does not describe the chemical barrier.

**Table S34:** Archived Monte Carlo runs. V2 initial particles are per island; common growth prefixes and descendants are correlated. The smoke runs are diagnostic only.

| Run | pairs/DP | islands | particles/histories | seed |
| --- | ---: | ---: | ---: | ---: |
| V1 smoke | 16 | – | $10^4$ | 20261125 |
| V1 pilot | 16 | – | $10^7$ | 20261125 |
| V2 smoke | 177 | 4 | 1024 | 20261126 |
| V2 plain | 177 | 64 | 8192 | 20261126 |
| V2 guided X29 | 9 | 64 | 8192 | 20261127 |

The V2 plain run covered $10 \leq X \leq 29$, $1 \leq y \leq 8$ and additional $N = 35$ pairs; the guided run includes $X = 29$, $y = 1$–$8$ and the $(13, 4)$ reference. Both used 24 trials per link. The archived V2 code and model digests were verified against run metadata; all 132 island checkpoints are present and the V1 and V2 model archives are byte-identical. An archived CPU validation verifies bridge geometry, normalization, nesting of geometrical events, histogram integration and guide correction in a small test. This does not establish convergence of the longer-chain production estimates.

#### S15.3 Geometric closure populations

**Figure S34** presents the archived probabilities and conditional free-energy differences. The V1 terminal-segment strict NAC estimate decreases from $6.54 \times 10^{-4}$ at DP 10 to $3.75 \times 10^{-4}$ at DP 13, with decreasing effective support at longer DP. V2 plain sampling passed its heuristic criterion (hits in at least 5 and half of the islands, event-island ESS at least 5, and relative jackknife standard error at most 25%) for 39 of 177 pairs. For $y = 4$, the relative NAC estimates at $X = 16, 18, 21, 29$ are 0.49, 0.60, 0.85 and 1.39 kcal/mol, respectively, compared with $X = 13$; these four estimates have low island support. The separate guided X29 run passes the screening criterion for all nine pairs; for $(29, 4)$ it yields $1.09 \pm 0.11$ kcal/mol relative to its own $(13, 4)$ reference. The plain value for the same pair is $1.39 \pm 0.33$ kcal/mol. These separate estimates were not pooled. A screening pass is not proof of convergence; the comparison is exploratory and independent seeds and model sensitivity would be required for quantitative claims. These probabilities characterize geometric encounters in an idealized free chain, not experimental catalytic efficiencies, chemical activation energies or product selectivities.

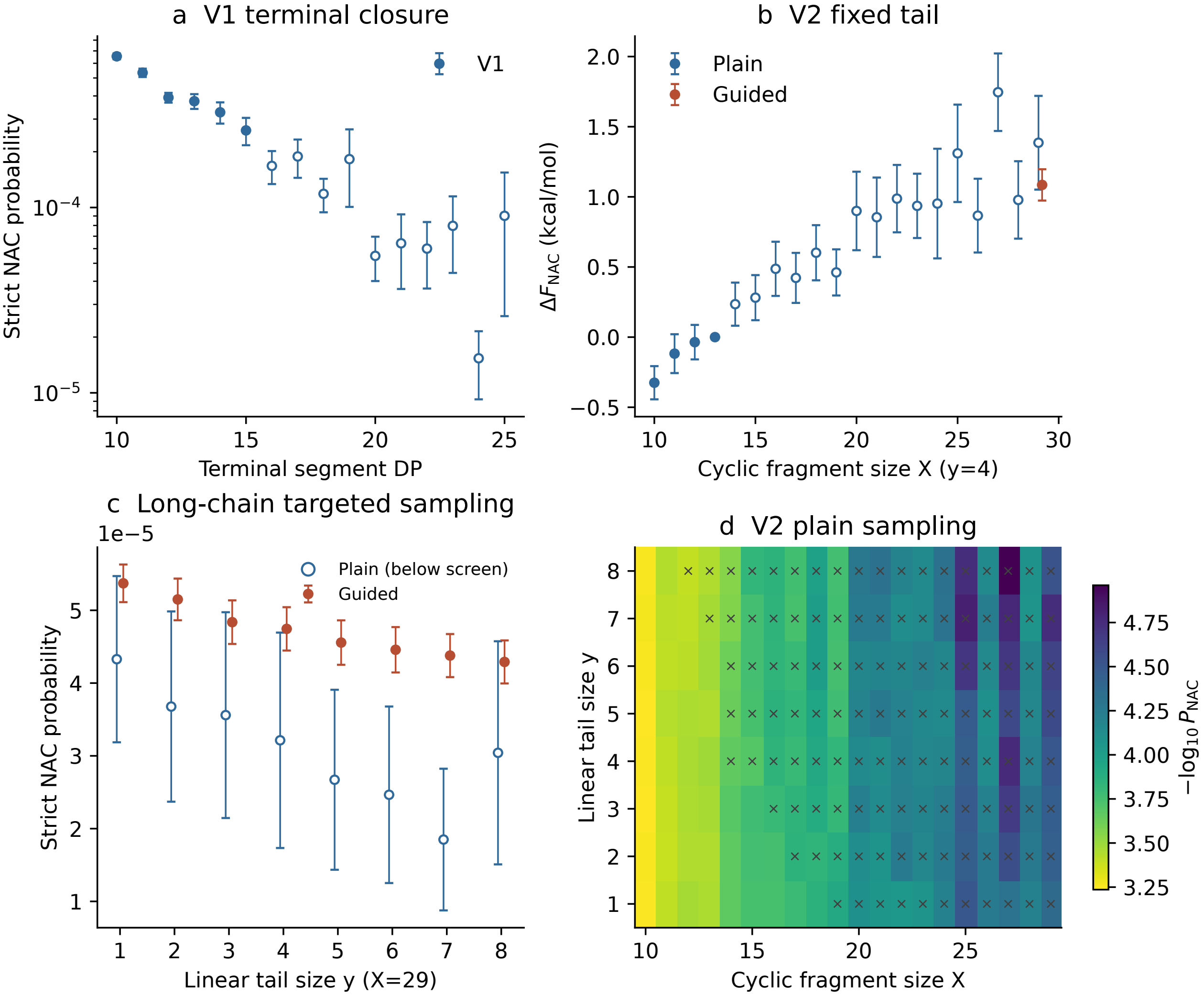


**Figure S34:** Exploratory free-chain closure models. (a) V1 strict NAC probability versus terminal segment DP. (b) V2 relative NAC free energy at fixed tail size $y = 4$, with the guided $(29, 4)$ result shown separately. (c) Plain and guided strict NAC probabilities for $X = 29$ across tail lengths. (d) Plain V2 probability grid; crosses identify pairs below the heuristic quality screen, with unsampled zero-hit estimates left blank. Filled and open markers in (a)–(c) denote estimates meeting or falling below the respective ESS/island screens; error bars are approximate V1 SE or V2 island-jackknife SE.

### S16 Comparative computational study of XccOpgD

The structural and mechanistic comparison with the homologous inverting transglycosylase XccOpgD [45] includes preparation of the non-reactive complex (NRC), QM/MM molecular dynamics of two product conformations, conformational exploration of the $-1$ glucosyl ring, and reactive umbrella sampling (US) with four combinations of electronic-structure method and QM-region size. Original inputs, scalar time series, QM-region definitions, selected coordinate files and the original analysis figures are deposited in `16_XccOpgD`.

#### S16.1 Classical MD and selection of the initial structure

The classical equilibration used the ff19SB protein and GLYCAM-06j carbohydrate force fields [2, 3]. The original analysis covers approximately 80.6 ns, with a saved-frame scale of 10,000 frames per 50 ns. The QM/MM starting geometry was taken after approximately 25 ns of stable protein and carbohydrate RMSD in this trajectory (**Figure S35**). The original classical time series and simulation controls are not available in the archived dataset; the figure and the reported preparation details are retained from the original analysis, rather than recalculated.

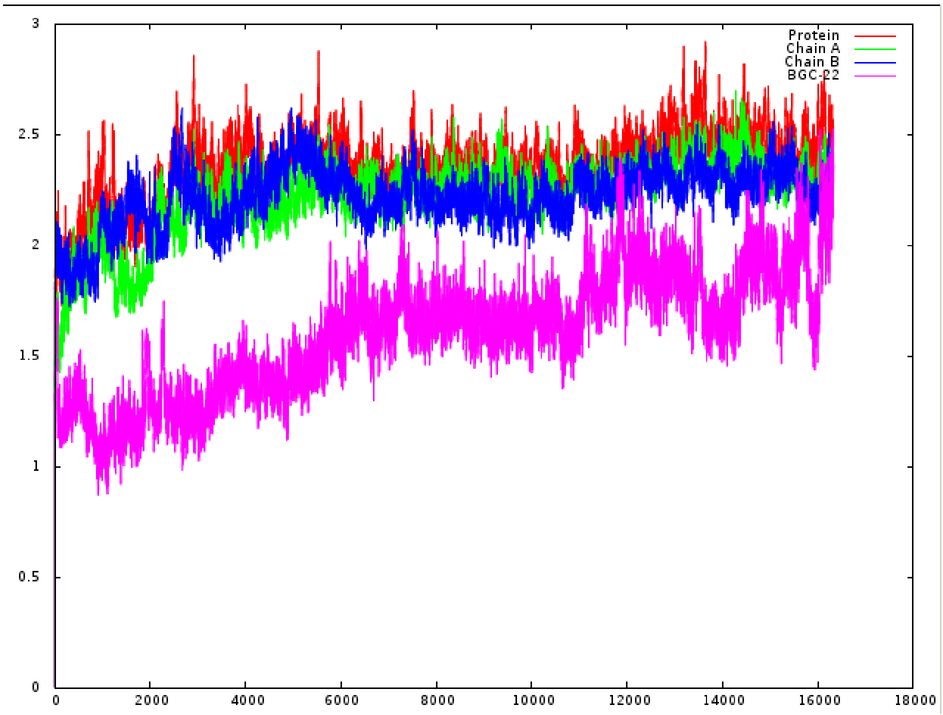


**Figure S35:** Original classical-MD RMSD traces for the protein and carbohydrate components of XccOpgD. The horizontal axis is the saved-frame index (10,000 frames correspond to 50 ns); RMSD values are in Å. The equilibrated end region was used to select the starting geometry for QM/MM MD.

#### S16.2 QM/MM computational details and region composition

The archived simulations used AMBER22 SANDER with PLUMED 2.8.0 [16] and, for the DFT calculations, the file-based TeraChem interface [46–49]. The TeraChem inputs specify PBE/def2-SVP [14, 15], mixed precision, a maximum of 500 SCF iterations, density-matrix convergence threshold `convthre=3.0E-05`, `threall=1.0E-11`, integration grid `dftgrid=1`, and no empirical dispersion correction (`dftd=no`). The semiempirical PM6 [50] calculations instead used the built-in AMBER QM implementation. A 1-fs integration step, Langevin temperature control at 300 K ($\gamma = 20\ \mathrm{ps}^{-1}$), pressure coupling (AMBER `ntp=1, barostat=2, pres0=1.0, taup=12.0`), periodic boundaries and a 12-Å nonbonded cutoff are specified throughout. The hydrogen-bond constraint settings were `ntc=2, ntf=2`, with `qmshake=0`. The QM cutoff was 12 Å for external DFT and 10 Å for PM6. The reactive models have net QM charge $-1$; the DFT calculations explicitly specify singlet multiplicity. For the DFT interface, `lnk_method=1, adjust_q=2, qm_ewald=0, qm_pme=1, qmmm_int=1` were specified. Exact engine conventions and job inputs are archived.

The QM masks were evaluated against the common full AMBER topology and the resulting real-atom counts checked against the generated QM-region PDBs. The difference between the PDB record count and the real-atom count equals the number of covalent boundary bonds in the topology for every archived calculation. The three reactive QM-region sizes are summarized in Table S35. The puckering-only model omits the D291 side chain and the two water molecules, leaving 95 real atoms and seven boundary link hydrogens, for a neutral singlet 102-atom electronic system.

The protein residue correspondence to PeOpgD was verified by aligning the second protein copy in the XccOpgD topology (AMBER residues 505–1008) with the native-numbered PeOpgD chain A $C\alpha$ sequence. The alignment used match/mismatch/gap scores of $+2/-1/-2$, respectively (472 aligned residue pairs, 42.8% identity). The original XccOpgD annotations identify the base as D291 and protonated acid as D379, matching topology residues 766 and 854 and PeOpgD residues D304 and D392. The same alignment places topology residues 825 and 851 at R363 and E389 of PeOpgD. The inferred XccOpgD native numbers R350 and E376 use the common index offset implied by the two original catalytic-residue annotations; the original native-numbered XccOpgD structure is not archived, so the topology indices and aligned PeOpgD identities provide the unambiguous definitions.

**Table S35:** Comparison of XccOpgD QM regions. Entries are real QM atoms per residue or fragment; AMBER residue indices are in parentheses. Normal is used at both PBE and PM6 levels; big was sampled with PM6. XccOpgD R350 and E376 native numbering is inferred from the catalytic-residue annotations, while the PeOpgD homologous positions are sequence-aligned. Glucan subsite notation follows the original analysis; PeOpgD glucan and water indices denote the corresponding reaction/relay roles (Section S3), not a protein sequence alignment. The adjacent 1018 fragment is explicitly identified by its AMBER index.

| XccOpgD component | PeOpgD equivalent | Small | Normal | Big |
|---|---|---:|---:|---:|
| D291 (766), side chain | D304 | 6 | 6 | 6 |
| R350 (825), side chain | R363 | – | – | 18 |
| E376 (851), side chain | E389 | – | – | 9 |
| D379 (854), protonated | D392 | 7 | 7 | 7 |
| Glucan 1014, $+2$ fragment | Glucan 500 | 7 | 7 | 7 |
| Glucan 1015, $+1$ | Glucan 501 | 21 | 21 | 21 |
| Glucan 1016, $-1$ | Glucan 502 | 21 | 21 | 21 |
| Glucan 1017, $-2$ fragment | Glucan 503 | 10 | 10 | 10 |
| Glucan 1018, O6-containing fragment | Adjacent glucan | – | 5 | 5 |
| Glucan 1030, $-15$ fragment | Glucan 521 | 7 | 7 | 7 |
| Glucan 1031, $-16$ nucleophile | Glucan 522 | 22 | 22 | 22 |
| Waters 1371 and 1505 | W715 and W786 | 6 | 6 | 6 |
| Real QM atoms | | 107 | 112 | 139 |
| Link hydrogens | | 8 | 9 | 11 |
| Total electronic system | | 115 | 121 | 150 |

The extra five atoms in the normal model are C6, H61, H62, O6 and H6O of glucan 1018. The big model further includes the side chains of residues 825 and 851, excluding N, H, CA, HA, C and O. Full atom lists and boundary connectivity are given in the archived masks and the accompanying audit tables. The distinction between real and link atoms is important: the 107 atoms mentioned in the original preparation notes refer to real QM atoms, not the total number of atoms supplied to the electronic-structure calculation.

#### S16.3 QM/MM equilibration of NRC and product complexes

The NRC was simulated with the small region for 1 ps, followed by a requested 10-ps continuation (7.028 ps of archived reactive-distance timestamps). No active PLUMED restraint was identified in the two runs. During the initial and continuation stages, the mean nucleophilic C1–O6 distance was 3.16 and 3.20 Å, respectively. The approach is geometrically favorable, but the subsequent high reactive energy barrier motivates the designation NRC. The acid-transfer, glycosidic cleavage and nucleophilic-approach distances and ring polar angle are shown in **Figure S36**.

Two independently prepared product arrangements were simulated with the same small QM region and a requested 1-ps length each: `prod-chair` (PC, undistorted) and `product` ($PC'$, distorted). The available puckering series extend to 0.999 and 0.443 ps, respectively. Their distributions in Cremer–Pople space are distinct (**Figure S37**): mean $\theta$ values are $19.7^\circ$ (PC) and $86.6^\circ$ ($PC'$). These short trajectories describe the sampled conformations and do not provide relative basin free energies.

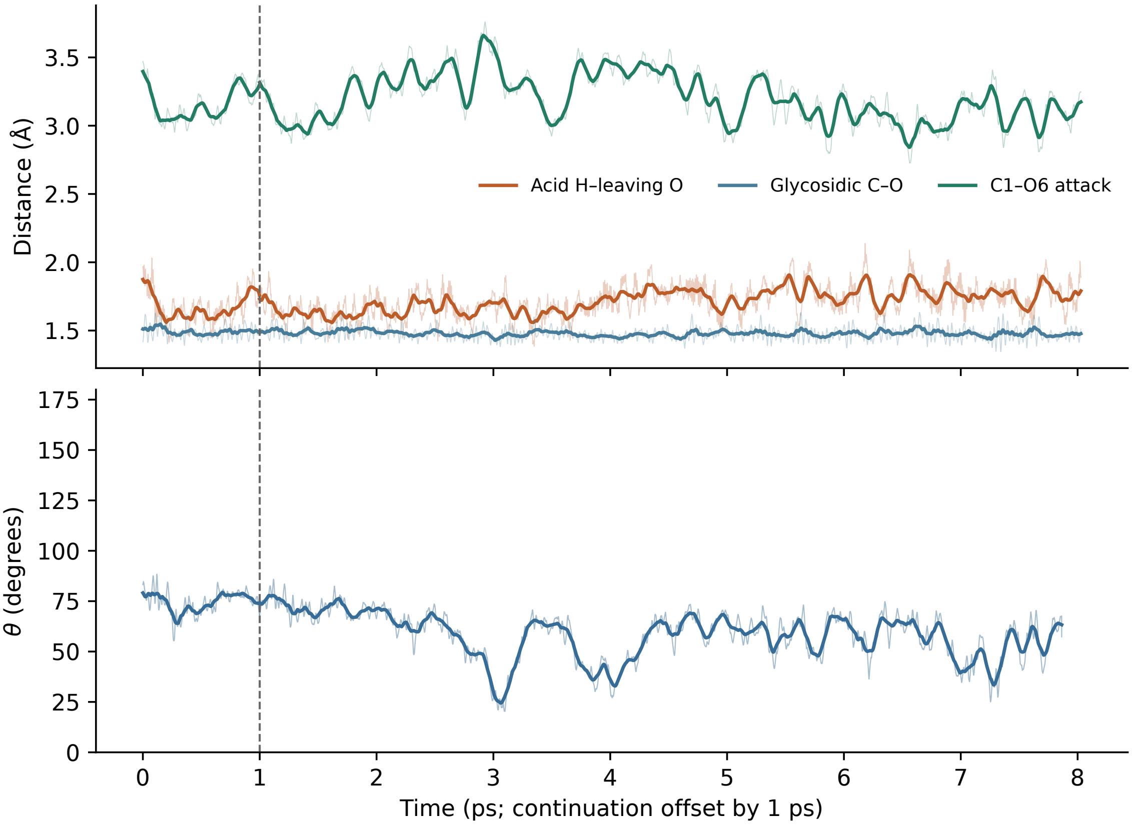


**Figure S36:** Unrestrained QM/MM dynamics of the XccOpgD NRC with PBE/def2-SVP. Top: distances from the acidic proton to the leaving-group oxygen ($d_2$), the glycosidic C–O bond ($d_3$) and the anomeric C1 to nucleophilic O6 ($d_4$). Thin curves show the original scalar data; thick curves are centred 0.1-ps running averages. Bottom: Cremer–Pople polar angle of glucan 1016. The dashed line marks the continuation, whose archived time origin was reset to zero; its axis is offset by 1 ps.

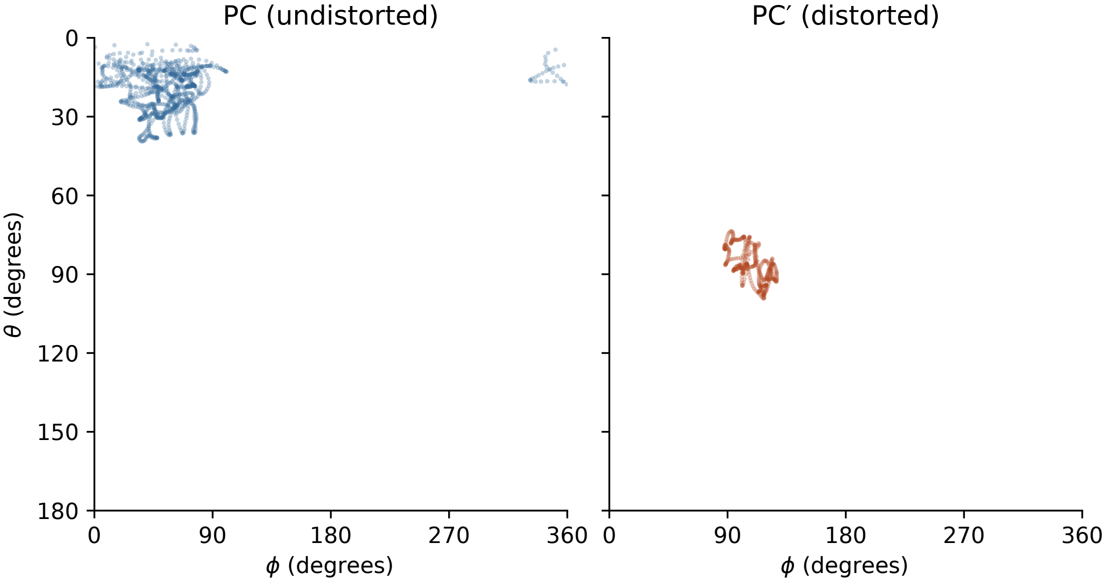


**Figure S37:** Cremer–Pople coordinates of the $-1$ glucosyl ring during the two product-complex QM/MM trajectories. PC remains near the north polar chair region while PC$'$ samples distorted ring geometries. Individual points are unique archived timestamps, not statistically independent samples.

#### S16.4 Reactive umbrella sampling

Three nonperiodic collective variables were restrained simultaneously in umbrella sampling [17]:

$$\mathrm{CV1} = d_x - d_2, \tag{S27}$$

$$\mathrm{CV2} = d_3 - d_4, \tag{S28}$$

$$\mathrm{CV3} = c_2 - c_1. \tag{S29}$$

Here $d_x$ measures the distance between the centre of mass of the two carboxylate oxygens of D379 and its acidic proton, $d_2$ the acidic proton–leaving-group O2 distance, $d_3$ the glycosidic C1–O2 distance and $d_4$ the C1–O6 nucleophilic approach. The two coordination numbers use the PLUMED switching-function parameter $R_0 = 1.3$ Å: $c_1$ is the coordination of the nucleophilic O6 to the specified relay hydrogens, and $c_2$ the corresponding coordination of the D291 carboxylate oxygens. The exact indices are given in Table S36.

**Table S36:** Reactive coordinate definitions from the original PLUMED inputs (1-based AMBER atom indices). CV1 and CV2 are in Å; CV3 is dimensionless.

| Term | Atom or group definition | AMBER atom indices |
|---|---|---|
| $d_x$ | D379 OD1/OD2 centre of mass – HD2 | 13367,13368; 13369 |
| $d_2$ | D379 HD2 – O2(1015) | 13369,15922 |
| $d_3$ | O2(1015) – C1(1016) | 15922,15923 |
| $d_4$ | C1(1016) – O6(1031) | 15923,16246 |
| $c_1$ | O6(1031) coordinated to relay H group | 16246; H group below |
| $c_2$ | D291 OD1/OD2 coordinated to relay H group | 11968,11969; H group below |
| Relay H group | H4O(1016), H6O(1018), H6O(1031), both hydrogens of waters 1371 and 1505 | 15936,15974,16247,17210,17211,17612,17613 |

The harmonic restraint coefficient was 100 for each CV in the specified PLUMED units (kcal $mol^{-1}$ $Å^{-2}$ for CV1/CV2, kcal $mol^{-1}$ for CV3). Coordinates were printed every integration step. All available windows and the original restraint centres are recorded in the repository; the four electronic Hamiltonians were treated separately. The actual scalar archive coverage is distinguished from the requested simulation time in Table S37.

**Table S37:** Reactive US protocol and original scalar data coverage. Counts of records do not represent independent samples; PBE-normal has only 16 archived matched windows (18–25 and 27–34). PBE-small windows 26–34 and PBE-normal window 34 contain shorter records than requested.

| Method | Region | Windows | Target/window (ps) | Recorded rows | Range/window (ps) |
|---|---|---:|---:|---:|---:|
| PBE/def2-SVP | Small | 34 | 6 | 190,642 | 2.173–5.999 |
| PBE/def2-SVP | Normal | 16 | 6 | 92,462 | 2.461–5.999 |
| PM6 | Normal | 34 | 10 | 340,000 | 9.999 |
| PM6 | Big | 34 | 10 | 340,000 | 9.999 |

#### S16.5 Original reactive free-energy surfaces

**Figures S38–S40** reproduce the original pairwise projected free-energy surfaces from the three-dimensional US analysis, without digitizing or replacing the numerical results. The historical analysis reported activation energies of 32 kcal/mol (PBE-small), 30 kcal/mol (PBE-normal) and 36 kcal/mol (PM6-normal), and reaction free energies of +9 and +10 kcal/mol for PBE-small and PM6-normal, respectively. The original numerical reactive grids and statistical-analysis program were not retained, so these values are reported as the original analysis results, not as independent estimates from the current audit. The pairwise projections do not uniquely identify a transition state in three-dimensional CV space.

#### S16.6 Independent PM6-big reanalysis

The 34 archived PM6-big traces were analyzed independently using the multistate Bennett acceptance ratio (MBAR) equations [24]. Discarding the first 2 ps and retaining every tenth 1-fs record gave 800 configurations per window (27,200 records). The reduced bias energy was $u_i(\mathbf{x}) = \beta \sum_{j=1}^{3} k_{ij}(x_j - c_{ij})^2/2$ at 300 K. With $N_i$

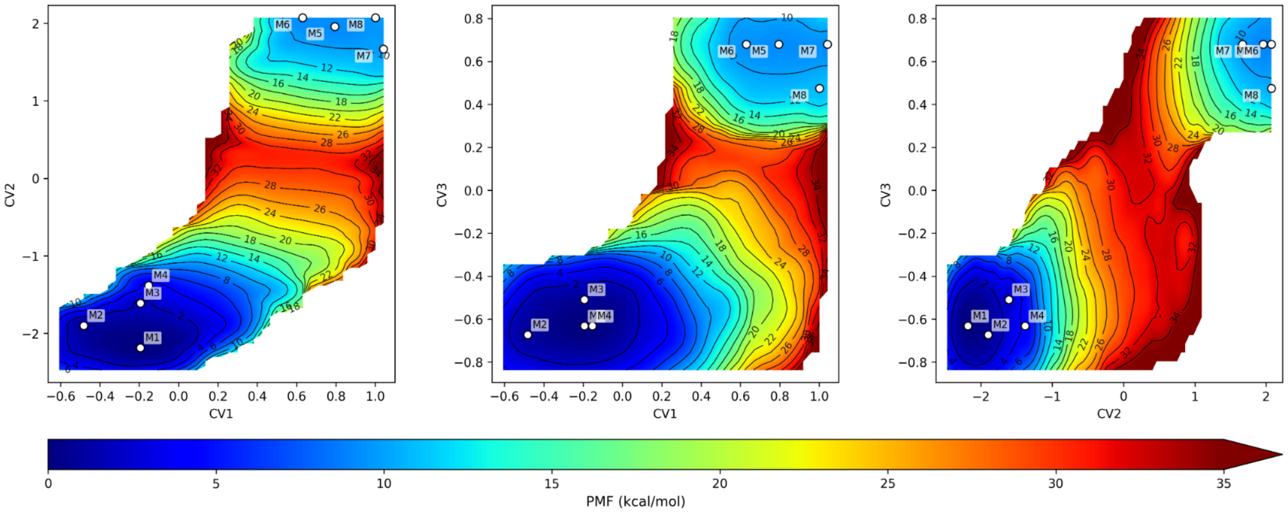


**Figure S38:** Original reactive US projections for PBE/def2-SVP with the small QM region. From left to right: CV1/CV2, CV1/CV3 and CV2/CV3. The original analysis reported an activation free energy of 32 kcal/mol and a reaction free energy of +9 kcal/mol.

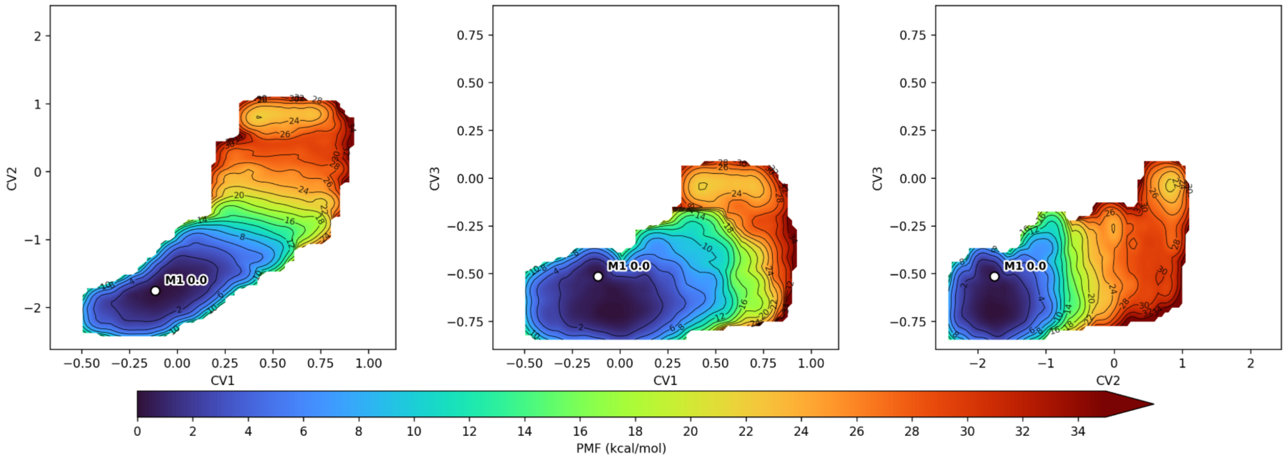


**Figure S39:** Original reactive US projections for PBE/def2-SVP with the normal QM region. The original activation free energy was reported as 30 kcal/mol. No numerical reaction free energy was specified in the original analysis.

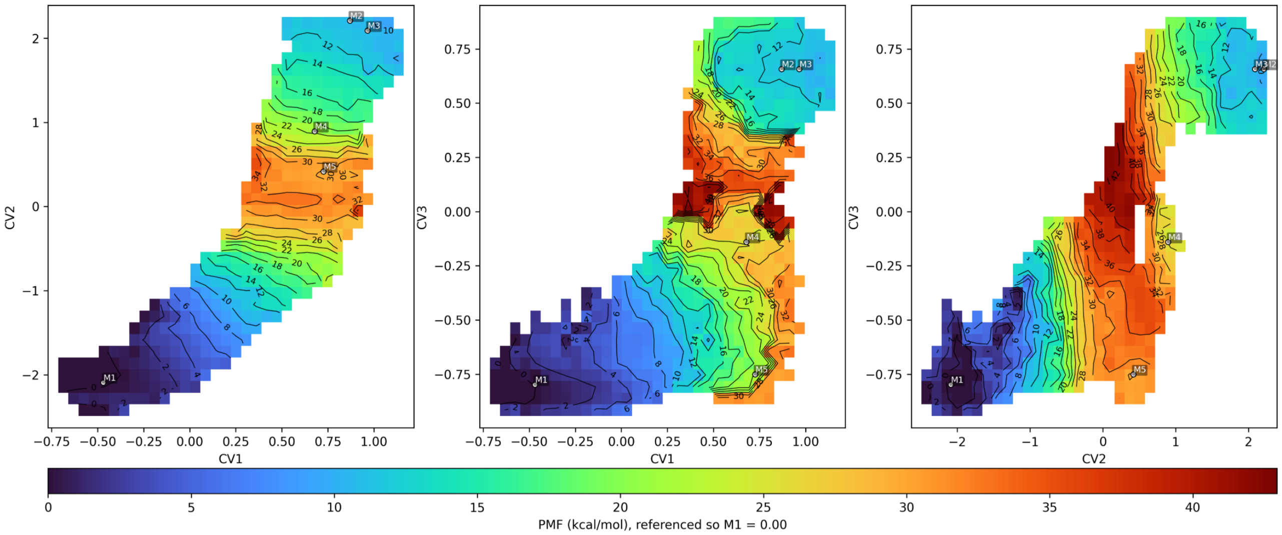


**Figure S40:** Original reactive US projections for PM6 with the normal QM region. The original analysis reported an activation free energy of 36 kcal/mol and a reaction free energy of +10 kcal/mol.

records from window $i$ and dimensionless window free energies $f_i$, the unbiased sample weights are

$$w_n \propto \left[ \sum_i N_i \exp(f_i - u_i(\mathbf{x}_n)) \right]^{-1} . \tag{S30}$$

The free energies were obtained by minimizing the MBAR convex objective with $f_1 = 0$; weights were normalized to unity. Pairwise marginals were calculated on $60 \times 60$ equal-width grids by summing the weights over the omitted coordinate and converting nonempty bin probabilities to $-k_B T \ln P$ relative to the minimum of each projection. Empty bins were left unplotted.

The weight-based effective count $(\sum_n w_n^2)^{-1}$ is only 11.3 (without an autocorrelation correction); the overlap matrix has a second eigenvalue of 0.9983, indicative of a weakly connected sampling ensemble. Repeating the analysis after discarding 4 ps gave 20,400 records and a weight-based effective count of 9.15. The three projected surfaces therefore provide a descriptive comparison of the sampled CV space, but not a statistically reliable independent activation or reaction free energy. **Figure S41** is included as a diagnostic rather than a quantitative barrier estimate.

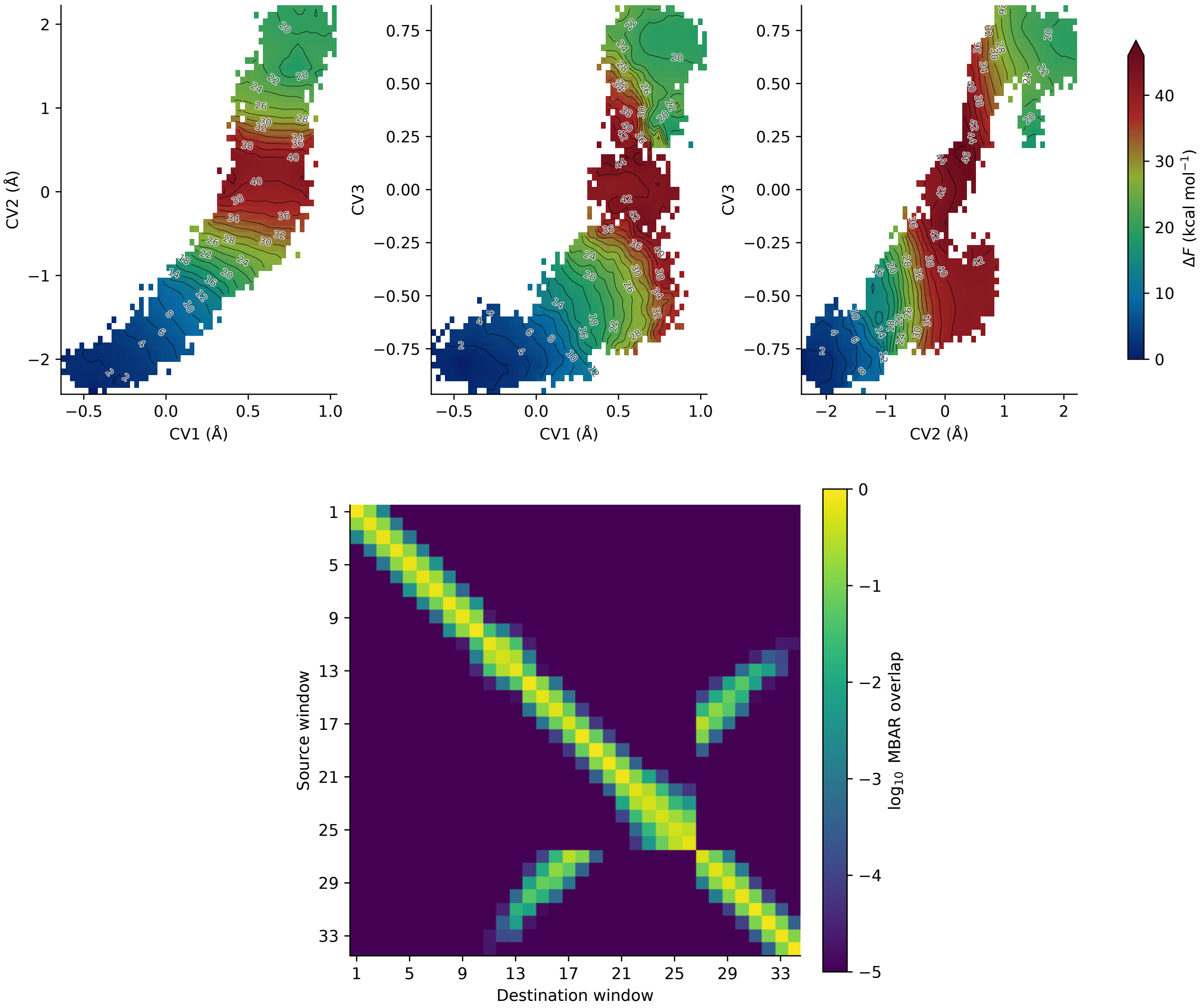


**Figure S41:** Independent exploratory PM6-big reanalysis. Top: weighted pairwise CV projections using the 2-ps equilibration cut; white indicates unsampled histogram bins. For display only, the occupied-bin free energies are smoothed using a normalized Gaussian filter (0.8 bin standard deviation), retaining the original occupancy mask, and referenced to the projected reactant-region minimum (negative CVs). Black isolines are labelled inline every 2 kcal/mol. The underlying MBAR weights and unsmoothed numerical grids are unchanged. Energies above the displayed colour range are saturated. Bottom: MBAR overlap matrix (logarithmic scale). Limited unbiased effective sample count and weak overlap preclude a robust activation free-energy assignment.

#### S16.7 Conformational free-energy surface of the $-1$ glucosyl ring

The puckering simulations employed the neutral 95-real-atom region (102 atoms including link hydrogens), PBE/def2-SVP and well-tempered metadynamics [20] on the Cremer–Pople coordinates [10]. The ring order was O5–C1–C2–C3–C4–C5 of AMBER residue 1016 (atom indices 15925, 15923, 15941, 15937, 15933 and 15926). At 300 K the bias factor was 10, the Gaussian width 0.1 rad in each angular CV and deposition interval 100 integration steps (0.1 ps). The initial hill height was 1.0 kcal/mol in stage 01 and 0.5 kcal/mol in restart stages 02 and 03. The requested duration was 10 ps per stage; the archived records and HILLS histories are retained separately with their original time origins.

**Figure S42** reproduces the final numerical free-energy grid (`pucker/03/fes.dat`), with the original kcal/mol scale and zero at its global grid minimum. The grid contains 200 azimuthal points and 201 polar-angle points. The azimuthal coordinate is periodic, so its first column is repeated at $360^\circ$ for plotting; the polar range ends at 3.14 rad in the stored grid. The minimum occurs near $(\phi, \theta) = (201.6^\circ, 71.1^\circ)$ and is assigned to the $^1S_3/^4H_3$ basin; the $^4C_1$ basin minimum lies at $(230.4^\circ, 24.3^\circ)$, 1.45 kcal/mol higher. The highest grid value is 6.02 kcal/mol. This is the archived conformational landscape, not a reconstruction from an assumed combination of the separate HILLS files.

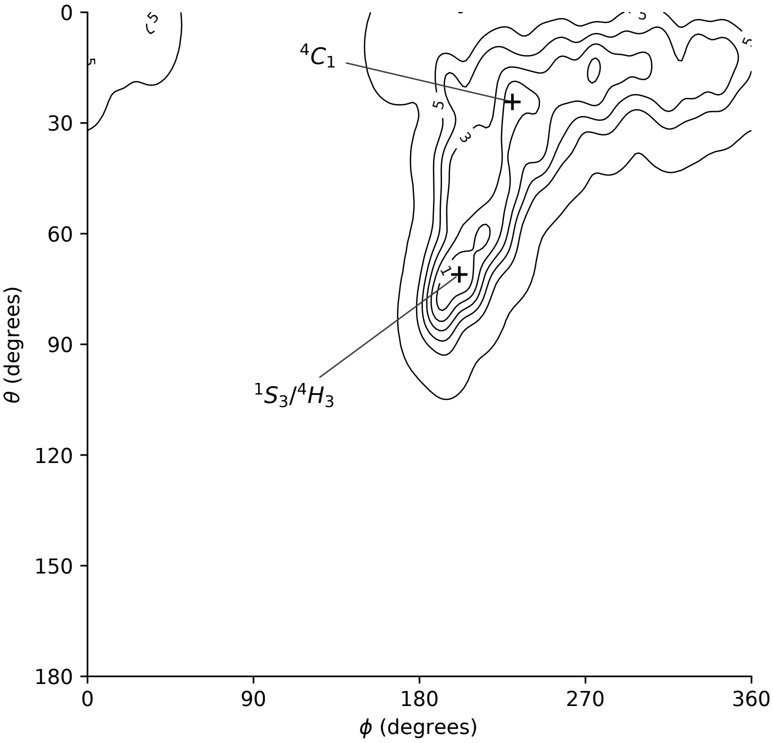


**Figure S42:** Archived conformational free-energy surface of the $-1$ glucosyl ring of XccOpgD. Black isolines are separated by 1 kcal/mol, referenced to the global grid minimum. Crosses identify the grid minima of the two assigned conformational basins ($^4C_1$ and $^1S_3/^4H_3$). The azimuthal angle increases from 0 to $360^\circ$ and the polar axis is displayed from 180 to $0^\circ$ from bottom to top.

The exact QM selections, original reactive projections, final puckering grid, scalar traces, simulation inputs and restart provenance are deposited in the repository. The audit and independent analysis scripts accompany the SI. No new atomistic trajectories or unverified transition-state geometries were generated for this comparison.

### S17 GPU-accelerated QM/MM performance

#### S17.1 Historical production throughput

Historical throughput was calculated from the AMBER `mdinfo` all-step mean wall time per step: $86400\Delta t/t_{\text{step}}$, with $\Delta t = 0.001$ ps and $t_{\text{step}}$ in seconds. QM atom counts include hydrogen link atoms; electron counts equal the sum of nuclear charges minus the QM charge. The audit of Slurm records, AMBER hostnames and job scripts identifies tryptophane (NVIDIA H200 NVL) for PeOpgD, methionine (NVIDIA GeForce RTX 3090) for XccOpgD NRC, product and puckering runs, and LEONARDO for all 50 XccOpgD DFT umbrella windows. The LEONARDO Booster nodes are equipped with four NVIDIA A100 SXM4 GPUs (64 GB per GPU) according to CINECA's system documentation [51]. This hardware identification is based on the documented system configuration and archived hostnames and job requests, not per-job GPU telemetry. GPU counts are taken from the archived requests: actual utilization and LEONARDO allocation records are not available. The XccOpgD calculations used TeraChem [46–49].

**Table S38:** Historical DFT-QM/MM throughput from archived `mdinfo` timing records. Values are ranges per archived run or walker, not independent replicates. GPU counts are per job, as requested in the archived job scripts; actual GPU utilization was not recorded. GPU models identify the systems described in the text. The preorganization rates are per walker, with two walkers sharing one GPU.

| Simulation | HPC/GPU | QM atoms | Electrons | GPUs | Records | ps/day |
|---|---|---:|---:|---:|---:|---|
| PeOpgD NRC | H200 NVL | 103 | 402 | 1 | 1 | 25.30 |
| PeOpgD RC NVT | H200 NVL | 132 | 492 | 1 | 3 | 17.33–17.46 |
| PeOpgD RC puckering | H200 NVL | 113 | 436 | 1 | 1 | 19.36 |
| PeOpgD PBMetaD | H200 NVL | 113 | 436 | 1 | 10 | 15.81–22.61 |
| PeOpgD PC MD | H200 NVL | 113 | 436 | 1 | 1 | 18.17 |
| PeOpgD preorganization | H200 NVL | 113 | 436 | 1[a] | 4 | 11.38–11.45 |
| PeOpgD final US | H200 NVL | 113 | 436 | 1 | 20 | 19.87–22.37 |
| XccOpgD NRC | RTX 3090 | 115 | 450 | 1 | 2 | 1.13–1.49 |
| XccOpgD PC and $PC'$ | RTX 3090 | 115 | 450 | 1 | 2 | 1.40–1.47 |
| XccOpgD puckering | RTX 3090 | 102 | 398 | 1 | 3 | 1.70–1.97 |
| XccOpgD US (PBE-small) | A100 SXM4 | 115 | 450 | 4 | 34 | 6.53–6.66 |
| XccOpgD US (PBE-normal) | A100 SXM4 | 121 | 468 | 4 | 16 | 6.35–6.43 |

[a] Two simultaneous walkers share one GPU per job.

#### S17.2 Electronic-structure timing components

The persistent daemon records separate timings for SCF, QM gradients, MM point-charge gradients, and total requests. Excluding the initial cold density guess, the NRC run (10,000 continuing requests, 103 QM atoms) has median SCF, QM-gradient, MM-gradient and full-request durations of 1.881, 0.971, 0.121 and 2.987 s, respectively; the median SCF cycle count is 10. The three historical RC NVT runs with 132 QM atoms give median SCF timings of 2.777–2.801 s, QM-gradient timings of 1.309–1.326 s, point-charge gradient timings of 0.167–0.171 s and total-request timings of 4.272–4.321 s, with 11 median SCF cycles. These internal component timings are not the complete AMBER MD-step timing and the asynchronous GPU timing convention was retained from the original daemon settings (`sync_timing=false`). The total end-to-end throughput remains the primary production metric.

#### S17.3 Workload comparison and benchmark scope

The main PeOpgD and small XccOpgD models are similar in size (113 versus 115 atoms; 436 versus 450 electrons). However, the basis-function count, embedding, cutoffs, SCF thresholds, integration grids, hardware and interface overhead may differ. The production timings are not a controlled comparison of QM engines. Electronic wavefunction reruns, charge fitting and semiempirical PM6 calculations are excluded from this DFT-MD comparison.

A controlled engine benchmark would require identical geometries, embedding, basis, functional, accuracy and GPU and CPU resources, together with separate cold-start and warm sequential energy-plus-gradient timings and verification of energy and gradient agreement. Such a matched benchmark was not performed for this study.

[5] OpenMM Developers. PDBFixer. https://github.com/openmm/pdbfixer, n.d. Software repository; version used not recovered.

[36] ACEsuit. MACE foundation model releases: multi-head models. https://github.com/ACEsuit/mace-foundations/releases, n.d. Model release documentation for mace-mh-0.
